# *In situ* quantitative reconstruction of secretory vesicle tethering exposes the role of Gyl1/Gyp5

**DOI:** 10.64898/2026.12.04.770717

**Authors:** Altair C. Hernández, Laura I. Betancur, Eric Kramer, Sébastien Tosi, Radovan Dojčilović, Anna Castellet, Marc Jene, Andrés Molina-Ribagorda, Jorge Cordero, Simona Baránková, David H. Murray, Daniel Castaño-Díez, Ignacia Echeverria, Andrej Sali, Baldo Oliva, Oriol Gallego

## Abstract

Vesicle tethering to the plasma membrane during constitutive exocytosis is mediated by a dynamic, multicomponent protein machinery centered on the exocyst complex. Our understanding of exocytosis is limited by the difficulty of resolving this machinery as a whole. Using an integrative approach for *in situ* structural biology, we showed that the exocyst adopts an open, likely flexible, hand-shaped architecture when it tethers vesicles harboring Sec2, Gyl1, Gyp5, Myo2, and Smy1. The composition of the vesicle surface is non-uniform and shows a bimodal stoichiometry during exocytosis. The Gyl1/Gyp5 heterodimer, which is proximal to Sec2 and Myo2 but distal to the exocyst and Smy1, is the predominant Rab GTPase-activating protein in tethering. Single exocytic event analysis unmasked mechanistic heterogeneity inside cells and showed that the Gyl1/Gyp5 heterodimer is critical for coordinating protein dynamics in those events where Sec2 and exocyst are released at different times.

## Introduction

Constitutive exocytosis, hereafter exocytosis, is the vesicle transport pathway that delivers biomolecules to the cell plasma membrane, an essential and conserved process in eukaryotic cells ^1^. Central to exocytosis is vesicle tethering, the sequence of molecular events that bridges the secretory vesicle with the plasma membrane and pulls the two membranes together ^2^. Tethering involves the movement of the secretory vesicle through different metastable states ^3^. In several seconds, this stepwise process displaces the vesicle from about 45 nm from the plasma membrane to a distance where it can accomplish fusion ^3^. The molecular switches and structural features that regulate progression of the vesicle through the tethering intermediates remain largely unknown.

The Rab GTPase Sec4 and its effector, the exocyst, are the master regulators of tethering ^4^. Sec4 is anchored on the vesicle surface when it is prenylated ^5,6^. The exocyst is a protein complex composed of two tetrameric modules (Module I: Sec3, Sec5, Sec6, and Sec8; Module II: Sec10, Sec15, Exo70 and Exo84 subunits), each module is held together by the association of four coiled coil motifs, or CorEx ^7,8^. The exocyst interacts with Sec4 via Sec15 when Sec4 is bound to GTP ^4^. Tethering also involves the class V myosin motor protein Myo2, which binds the Rab GTPase ^9,10^, and Smy1, a kinesin-related protein that regulates actin cables and cooperates with the Sec4-Myo2 pair ^10–13^. Sec2, the guanine nucleotide exchange factor (GEF) that catalyses Sec4 GDP-GTP exchange, promotes binding of Sec4 to its effectors ^14–16^. In contrast, multiple GTPase-activating proteins (GAPs) have been proposed to inhibit Sec4 by stimulating GTP hydrolysis ^17,18^. For example, Gyp5 is a GAP that binds Gyl1, a non-catalytically active GAP, induces the switch of Sec4-GTP to Sec4-GDP *in vitro,* and it was found associated to post-Golgi vesicles ^19,20^. However, inside cells, it has not been possible to demonstrate the relevance of Gyp5, or other GAP such as Msb3 and Msb4, in the tethering of secretory vesicles. Indeed, the molecular identity of the GAP proteins that control Sec4 and their role in exocytosis remain ambiguous.

In addition, exocytosis is controlled by higher-order structures of exocytic proteins with precise stoichiometries, adding one more layer of complexity. For instance, tethering is mediated by the exocyst higher-order structure (ExHOS) that assumes a flexible ring-shape composed of 7 exocysts on average ^3^. Thus, it is the concerted action of multiple proteins, which in turn participate in multiple copies, that regulates spatial and temporal precision in tethering. How the activity of multiple copies of GEFs and GAPs are coordinated in time and space at endogenous sites of exocytosis remains unknown. Furthermore, how this impacts Sec4 effectors is not yet resolved, posing a major challenge to understand the tethering mechanism.

Mechanistic insight has been achieved by using *in vitro* reconstitutions ^7,8^ and live-cell imaging ^21–23^. However, these approaches are limited by their inherent trade-offs: *in vitro* systems lack physiological context, while imaging studies often lack structural resolution. Both *in vitro* approaches and live-cell imaging often involve data averaging that masks the variety of mechanistic nuances present in cells. To understand the regulation of tethering, hybrid approaches are needed to integrate structural and dynamic data into unified models that overcome current technical limitations of individual methods ^3,24,25^.

Here, we followed an integrative strategy that combined quantitative live-cell imaging data, computational structure predictions, and protein-protein interaction models to reconstruct the interplay between the exocyst and the proteins that populate the surface of secretory vesicles. *In situ* imaging and integrative modeling provided structural insights into the molecular organization underlying the tethering of a secretory vesicle at the nanometer scale. When the vesicle is bound by an open hand-shaped, and likely flexible, exocyst, Sec2, Myo2, Gyl1, and Gyp5 define a molecular neighborhood separated from Smy1 on the vesicle surface. Motivated by these results, we identified the Gyl1/Gyp5 heterodimer as the major GAP during tethering. The mechanistic heterogeneity was addressed by ExoFILT ^26^, a deep-learning classifier that accelerated the analysis of tenths of individual exocytic events. This allowed us to demonstrate that the GAP is critical to coordinate the dynamics between different components of the exocytic machinery. Hence, upon a rapid shift from a 1:1 to a 1:3 GEF:GAP average stoichiometry, the Gyl1/Gyp5 heterodimer plays an essential role to release Sec2 molecules from the exocytic event before the ExHOS disassembly is completed.

## Results

### Reconstructing the architecture of the exocyst bound to components of the secretory vesicle

The convoluted network of proteins that regulate vesicle tethering could not be reconstituted *in vitro*, preventing access to structural data that allow us to understand the mechanism of exocytosis. To determine the spatial arrangement of proteins that regulate tethering, we used PICT (Protein interactions from Imaging Complexes after Translocation) ^27^. We first screened a list of 37 proteins that are likely to participate in exocytosis according to literature (Table S1). Unfortunately, tagging Sec4 and Sec17 resulted in growth defects that prevented including them in the analysis. In our assay, rapamycin treatment induces the translocation of an exocyst subunit tagged to FKBP-rapamycin-binding (bait-FRB) domain to an anchoring platform associated with the plasma membrane and labelled with the FK506-binding protein (FKBP) and mCherry (mCh). Thus, direct and indirect interactions with the exocyst are detected by changes in the localization of proteins (prey) fused to mNeonGreen (mNG) or GFP (Fig. 1a; see Methods). We built yeast strains co-expressing the anchor-mCh, Exo70-FRB, and one prey at a time. As expected, Exo70-FRB anchoring recruited the full exocyst (Sec5-mNG is shown as an example; Fig. 1a). Interestingly, the GEF Sec2-mNG, the GAP Gyp5-mNG, the non-catalytically active GAP Gyl1-mNG, the motor protein Myo2-mNG and the actin cable regulator Smy1-mNG were recruited too, suggesting that they might interact directly or indirectly with the exocyst (Fig. 1b).

**Figure 1.**
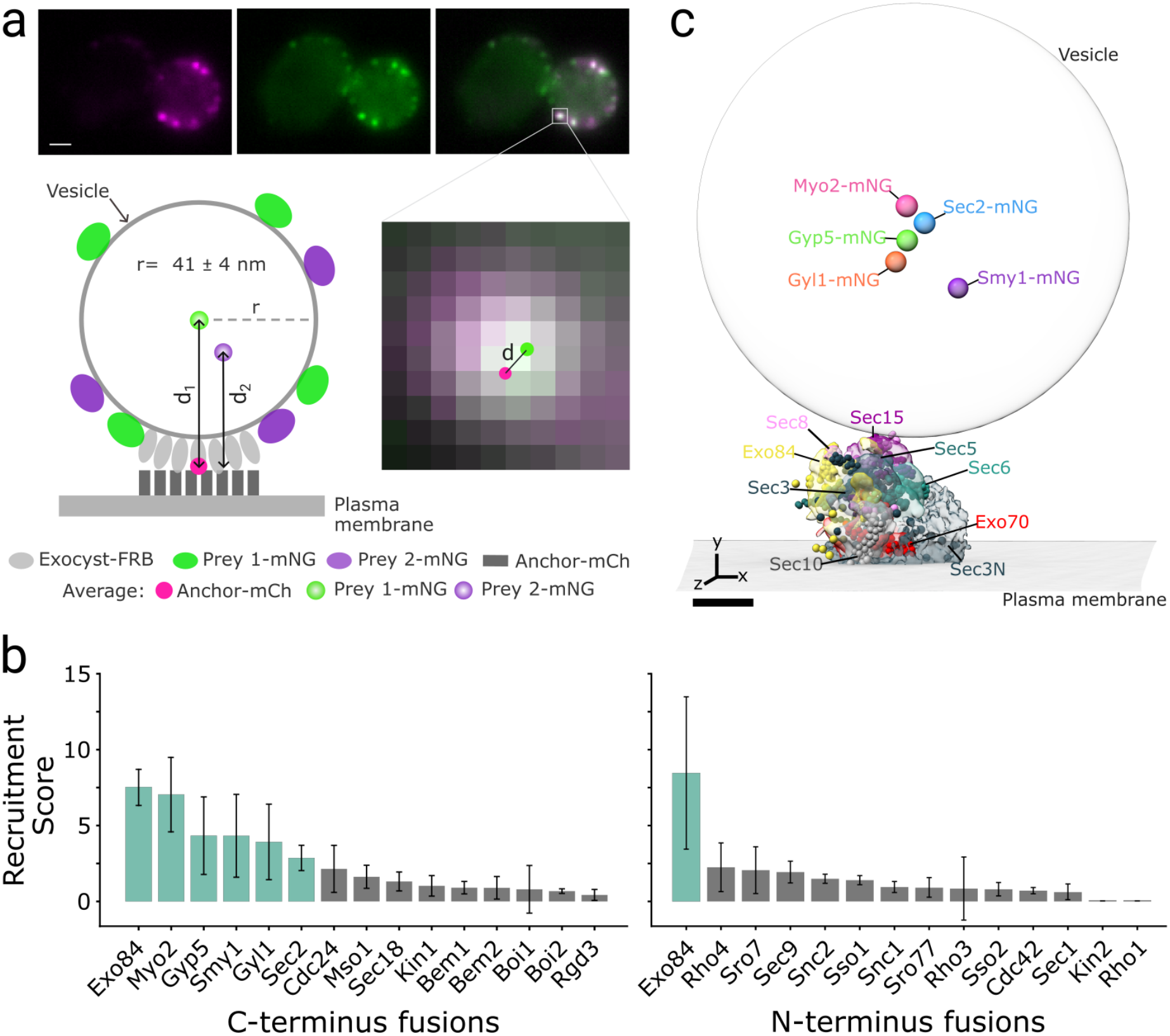
Reconstructing the exocyst bound to a secretory vesicle and Sec2, Gyl1, Gyp5, Myo2, and Smy1. **(a)** Measurement of distances between fluorophores in PICT experiments. Representative images of a yeast cell expressing Sla2-RFP-FKBP (anchor-mCh, magenta), Exo70-FRB and Sec5-mNG prey protein, (green), after rapamycin and LatA treatment (top). The magnified inset shows colocalizing diffraction-limited spots used for fluorophore-to-fluorophore distance estimation (“d”). The cartoon illustrates how a symmetric (Prey 1) and asymmetric (Prey 2) distribution of a prey across the vesicle surface impacts the location of its average position, and consequently, the distance to the anchor-mCh measured. Scale bar, 1 µm for fluorescence images. **(b)** Identification of components of the exocytic machinery. A PICT screen was done to identify mNG fusions suitable for distance estimations. Recruitment scores are shown for mNG fusions at the C-terminus (left), and at the N-terminus (right) in cells expressing Exo70-FRB and anchor-mCh. Exo84-mNG was included as control. Error bars indicate the propagated SD of the recruitment-score ratio. Proteins selected for further analysis are highlighted in green. **(c)** Integrative model of the exocyst and Sec2, Gyl1, Gyp5, Myo2, and Smy1. The centroid model from the ensemble of 9,811 good-scoring models satisfying > 95% of the 123 *in situ* distance restraints is shown. Localization probability density maps are shown for the exocyst subunits. The average position of Sec2, Gyl1, Gyp5, Myo2, and Smy1 is depicted with a color-coded bead. A secretory vesicle (41 nm in radius) with its center nearly equidistance to Sec2, Gyl1, Gyp5 and Myo2 average positions could be bound by Sec15 C-terminus, while Exo70 C-terminus and Sec3 N-terminus define a plane compatible with the plasma membrane. Scale bar, 10 nm.

We constructed a collection of 146 strains, each expressing the anchor-mCh and a pairwise combination of a bait-FRB and one prey (Table S2). Upon recruitment, we measured fluorophore-to-fluorophore distances between the anchor-mCh and each prey in the 2D images, resulting in a dataset of 123 *in situ* distances (Figs. S1-1 and S1-2; Table S3). We used these distances as spatial restraints for integrative structure modeling ^28,29^ of the tethering machinery (Methods). The exocyst subunit domains were represented as coarse-grained rigid bodies derived from AlphaFold2 (AF2) and AlphaFold-Multimer predictions ^30,31^, connected by flexible beads. The fluorescent tags fused to prey proteins were represented as individual beads (Fig. S1-3; see Methods) ^23^. We then sampled the positions and orientations of all components by Monte Carlo method, scoring each configuration against the full set of distance restraints and retaining the ensemble of models consistent with the data. The results from the integrative modeling configurational sampling is an ensemble of structures that satisfy the input information, together with an estimate of its precision from the spread of the model ensemble.

Integrative models were thoroughly validated prior to subsequent analysis and biological interpretation using standard integrative modeling assessments (Figure S1-4; see Methods). In particular, key input information – including the *in situ* distance restraints (Table S3), direct protein-protein interactions from literature (Table S4), and maximum fluorophore-to-protein terminus separation (Table S5) – is satisfied by an ensemble of 9,811 good-scoring models. The overall model precision, defined as the average RMSD between all solutions in the ensemble, is 111 Å (Fig. 1c and Fig. S1-4).

### The yeast exocyst is formed by elongated and likely flexible subunits that minimize contact interfaces

The structure of the exocyst complex is uncertain. The purified yeast exocyst was modeled based on cryoEM and crosslinking datasets ^8,32^ (Fig. 2a, left). In contrast, the architecture of the isolated human exocyst was modeled using AF2 predictions, rotary-shadowing, and negative-stain electron microscopy data, without chemical cross-linking ^33^ (Fig. 2a, centre). The reconstruction of the isolated yeast exocyst showed a compact structure with extensive lateral packing between subunits, whereas the human exocyst exhibits an open conformation with minimal subunit contact (Fig. 2a). Whether these disparities arise from divergences between organisms or variations between the states of the system under different conditions is unclear.

**Figure 2.**
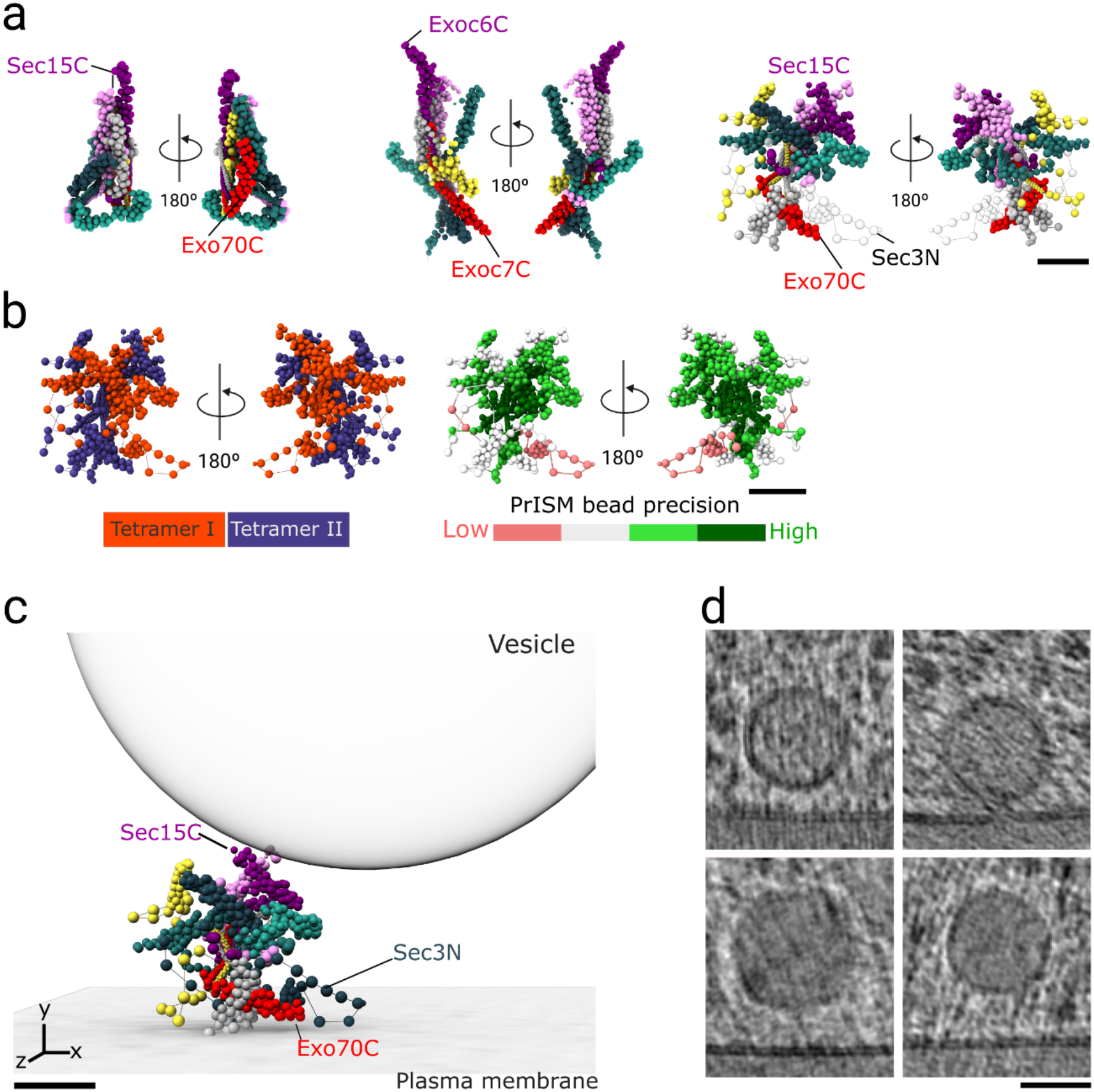
The exocyst bound to a secretory vesicle adopts an open hand shape where subunits are likely flexible. **(a)** Structural comparison of the isolated exocyst from yeast (left; ^8,32^) and human (centre; ^33^) and the yeast exocyst modelled in living cells (right). For the last, the centroid model from the ensemble of 9,811 good-scoring models is shown. Coarse-grained representations were used to facilitate model-to-model comparison. Scale bar: 10 nm. Homologous subunits are shown in the same colour across the three structures (human subunits follow EXOC nomenclature, e.g. Exoc6 = Sec15, Exoc7 = Exo70) **(b)** Left: Representative centroid exocyst model as in (a) coloured by each tetramer (reddish orange - Module I, slate blue - Module II). Right: High and low-precision regions of the centroid structure computed with PrISM. High-precision areas correspond to exocyst domains located at the core (i.e., the CorEx assembly and most N-terminal regions; green) and low-precision areas correspond to C-terminal regions (white) and Sec3 N-terminal (salmon). Scale bar: 10 nm. **(c)** Mechanistic representation of the exocyst tethering a secretory vesicle (based on reconstruction in Fig. 1c). The structural arrangement of Exo70 C-terminus and Sec3 N-terminus allow them to bind the plasma membrane simultaneously while Sec15 C-terminus is oriented toward the vesicle. Sec3 N-terminus and Sec6 C-terminus are oriented towards the vesicle-plasma membrane interface where the trans-SNARE complex is expected to assemble. Scale bar: 10 nm. **(d)** Representative sections of tomograms of exocytic events. Cryo-Correlative Light and Electron Microscopy (cryo-CLEM) was targeted to exocyst-mNG clusters associated to the plasma membrane ^3^. Although both plasma membrane and secretory vesicles were systematically identified, no density compatible with the exocyst could be found after template matching (see Methods).

Our model of the exocyst in living yeast cells shows a complex with eight subunits (Fig. 2a, right) organized in two tetrameric modules (Fig. 2b, left). The model’s precision is higher in its core and minimal for the localization of the Sec3 N-terminus (639 unstructured residues; Fig. 2b, right). Overall, the longest axes of the exocyst model are 33.5 nm and 26.4 nm. Our *in situ* model shows striking similarities to purified exocyst models, as well as interesting differences. Similarly to the yeast and human isolated complexes, *in situ* the exocyst subunits are extended. The domains binding the vesicle (i.e. Sec15 C-terminus) and the plasma membrane (i.e. Exo70 C-terminus and Sec3 N-terminus) locate at opposite sides of the complex and the two tetrameric modules are mostly linked through interactions that are buried in the complex core (Fig. 2a and Fig. 2c). In agreement with the reconstruction of the human exocyst, the yeast exocyst is not compact *in situ* (Fig. 2a, right). This finding was further supported by cryo-electron tomography (cryo-ET) of exocyst-mNG clusters. As expected for a flexible complex, we could not capture any density compatible with the compact exocyst structure, even when subtomogram averaging was attempted (Fig. 2d) ^3^. Overall, comparative structural analysis of the exocyst and *in situ* imaging indicate that the functional exocyst adopts an “open” conformation. With most subunits having minimal interactions in the complex periphery, this conformation could facilitate structural flexibility of the active exocyst.

### The Gyl1/Gyp5 heterodimer is proximal to Sec2 and Myo2 on the vesicle surface

Integrative modeling located the average position of the mNG tagged to Gyl1, Gyp5, Sec2, Myo2, and Smy1 relative to the exocyst, resulting in an ensemble of 9,811 models. To investigate the spatial organization of the tethering machinery, for each model in the ensemble, we computed the distance from the center of mass of the exocyst complex to the average position of each mNG-tag (Fig. 3a-b). The ensemble of models places the average position of the five prey tags at 55-65 nm from the exocyst center of mass. As the mean position of proteins evenly distributed across a spherical surface is the center of the sphere, this distance is consistent with a spatial organization in which Sec2, Gyl1, Gyp5, Myo2, and Smy1 populate the surface of a secretory vesicle. In addition, the spatial arrangement in relation to the tethering complex is such that Sec15 C-terminus could bind the vesicle while Exo70 C-terminus and Sec3 N-terminus bind the plasma membrane (Fig. 1c). Collectively, this data, which we did not use in our modeling, provided confidence in the ensemble of models and allowed us to investigate the distribution of preys on the vesicle surface.

**Figure 3.**
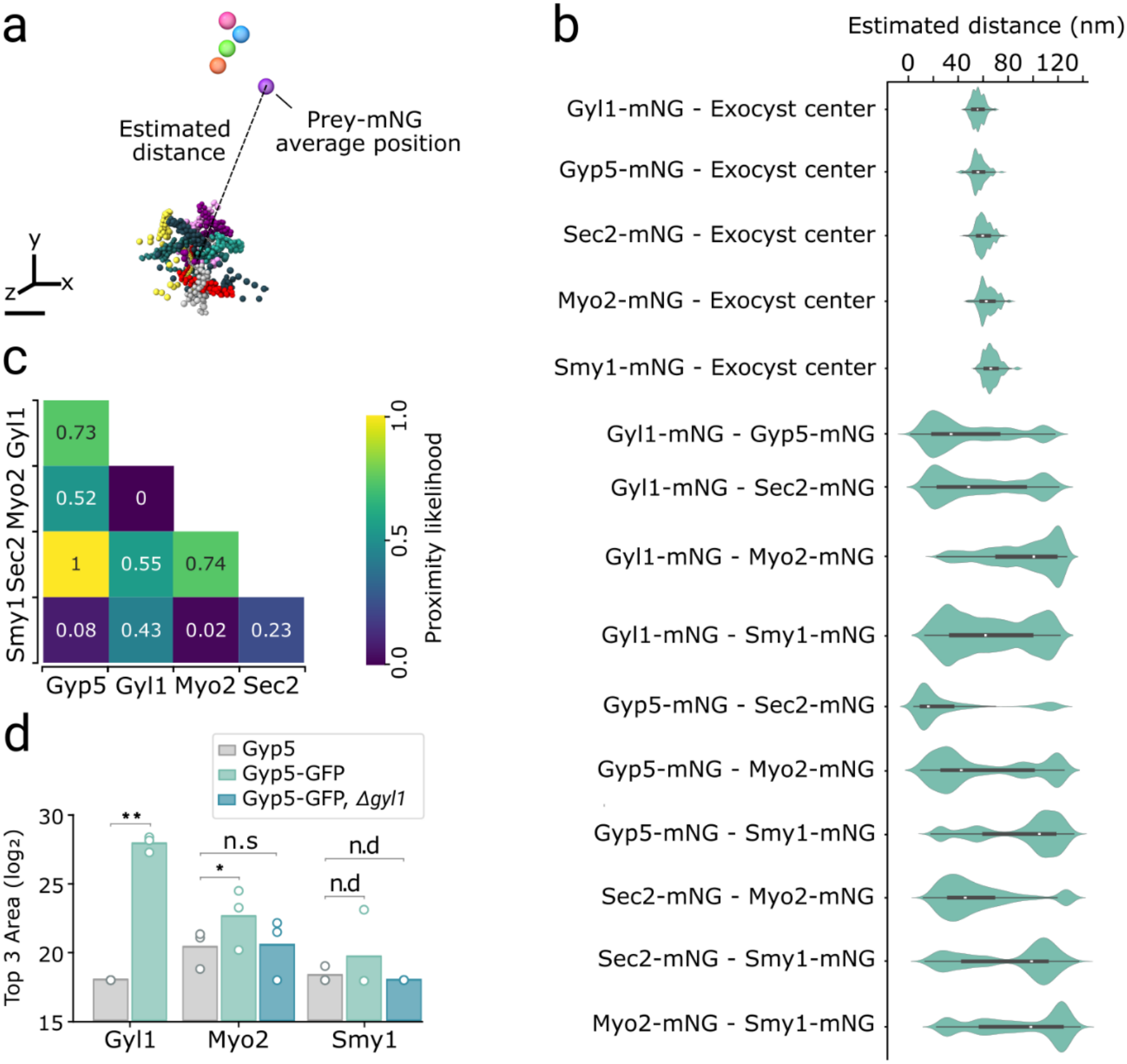
Resolving protein neighborhood at exocytic events. **(a)** Cartoon illustrating the distance between different components of a representative model (i.e. the centroid model of the most predominant cluster identified by density clustering with HDBSCAN). To overcome the noise associated with low precision regions (see Fig. 2b), the center of mass of the exocyst was used to estimate the distance to the average position of Sec2, Gyl1, Gyp5, Myo2 and Smy1. **(b)** Distance distributions between indicated pairs of components in the ensemble of 9,811 good-scoring models. The shaded area represents the kernel density estimate of the estimated distances. The interquartile range (25th–75th percentiles; thick central bar) and the median (white dot marks) are shown. **(c)** Proximity likelihood among Sec2, Gyl1, Gyp5, Myo2 and Smy1 computed from all the pairwise distances in the ensemble of 9,811 good-scoring models (see "Proximity likelihood analysis" in Methods). **(d)** Protein proximity to Gyp5-GFP. AP-MS in cell extracts of cells expressing untagged Gyp5, Gyp5-GFP, or Gyp5-GFP in *Δgyl1* cells, subjected to GFP pulldown. Bars represent the mean log₂-transformed top-3 peptide area (three paired biological replicates) for indicated proteins. Individual points showing the values for each replicate. Statistical significance was assessed using paired t-tests: *p < 0.05, **p < 0.01; n.d., detected in only one replicate. Undetected proteins were assigned a background threshold of log₂ = 18; enrichment for proteins absent from the untagged-Gyp5 control (e.g. Gyl1) was estimated relative to this threshold.

Although the average positions of the vesicle components lie close to each other, their location differ slightly, which may reflect differences in the distribution of proteins on the vesicle surface (Fig. 1c). For the 9,811 models, we computed the distance between pairs of average positions corresponding to the mNG tags fused to Gyp5, Gyl1, Sec2, Myo2 and Smy1 (Fig. 3b), followed by a proximity likelihood analysis (Fig. 3c). As expected, the mNG tags of the Sec2-Myo2 pair show a proximity likelihood of 0.74, consistent with the role of Sec2 in promoting Sec4-Myo2 binding ^9^. In line with their known interaction ^19,20,34,35^, the mNG tags of the Gyl1/Gyp5 pair are among the closest associated pairs across the ensemble of models (proximity likelihood of 0.73; Fig. 3c). However, the spatial organization of the secretory vesicle surface is not homogenous, with the mNG tag fused to Smy1 being poorly associated to the mNG tags fused to Gyp5, Sec2 and Myo2 (0.08, 0.23 and 0.02 of likelihood, respectively). In contrast, the proximity likelihood between the mNG tags of the Gyp5-Sec2 and Gyp5-Myo2 pairs (1 and 0.52, respectively; Fig. 3c), suggests a functional interplay of Gyp5 with the GEF and the motor protein.

Because the diffraction limit only allows us to measure distances between centroid positions of fluorescent tag puncta, we cannot resolve molecular proximities between individual molecules. To further explore the protein neighborhood surrounding Gyp5, we performed affinity purification– mass spectrometry (AP-MS) upon cross-linking extracts of cells expressing Gyp5-GFP. To evaluate proximity, we used partial cross-linking with DSS, a chemical cross-linker of 11.4 Å in length (see Methods). Gyl1 is the only protein identified with high confidence in the pulldown (log₂FC = 9.94, p = 0.001) (Fig. 3d). The proximity of Gyp5 to Sec2 could not be tested because the GEF showed non-specific binding to the resin similar to the binding of the GFP tag (Fig. S3). In agreement with the integrative ensemble of models (Fig. 1c and 2b-c), while we could not detect consistent proximity of Gyp5-GFP to Smy1 or to any subunit of the exocyst, Myo2 showed a mild yet reproducible cross-linking (log₂FC = 2.24, p = 0.048) (Fig. 3d). Overall, the synergy between live-cell imaging, integrative modeling and proteomics allowed us to map the populations of proteins on the surface of secretory vesicles during tethering, demonstrating that both the GEF and the GAP match the location of the Sec4 effector Myo2.

### Gyl1/Gyp5 heterodimer is the predominant GAP at vesicle tethering

The proximity of Gyp5 to Sec2 and Myo2 on the secretory vesicle supports a functional role of the GAP in exocytosis. *Saccharomyces cerevisiae* expresses eight Rab-GAPs ^36–40^, several of which show GAP activity with Sec4 *in vitro* ^36,41^. To understand the contribution of Gyp5 in exocytosis, we compared the subcellular localization of the eight GAPs by live-cell imaging. In growing cells, components of the exocytosis network accumulate in emerging buds and the bud neck ^4,42,43^, where a high occurrence of exocytic events contribute to plasma membrane expansion and cytokinesis, respectively. From the 8 GAPs, only mNG-Msb3, mNG-Msb4 and Gyp5-GFP localize to the plasma membrane of growing buds and necks (Fig. 4a). This agrees with previous immunofluorescence of endogenous Gyp5 ^34,35^. Although these proteins localize in membrane regions with abundant events of exocytosis, their biological function remains uncertain because this localization pattern is indistinguishable from other processes occurring in neighboring areas, such as endocytosis. To unambiguously assign protein’s role in exocytosis using live-cell imaging, it is necessary to map their fluorescence to isolated exocytic events, both spatially and temporally.

**Figure 4.**
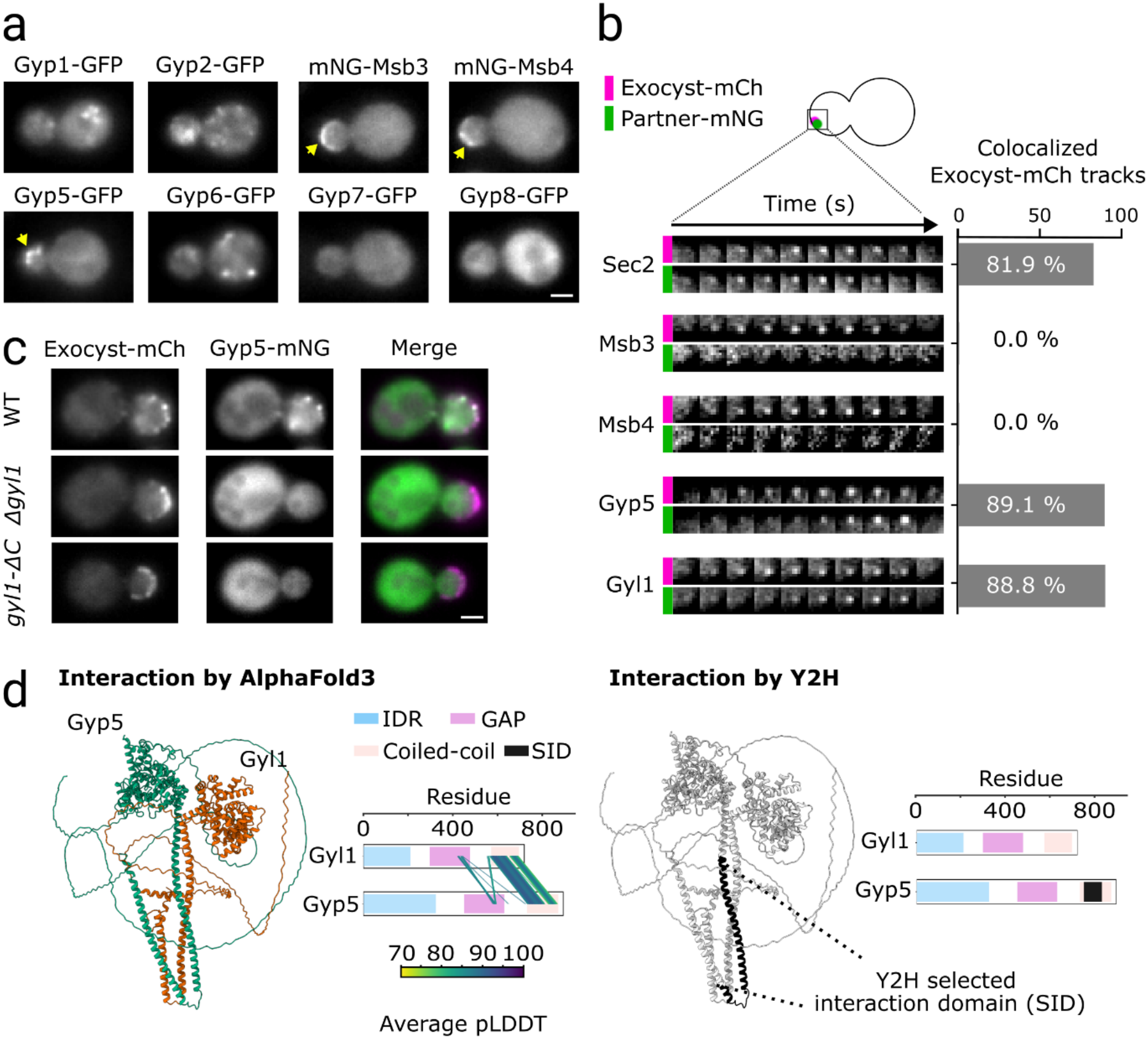
Gyl1/Gyp5 heterodimer is the predominant GAP in exocytosis. **(a)** Representative images of the equatorial plane of yeast cells expressing the indicated tagged protein. Arrowheads indicate fluorescence detected at the plasma membrane of bud tips. Scale bar, 1 µm. **(b)** Top: Illustration of a yeast cell co-expressing Exo84 tagged to mCh (exocyst-mCh; magenta) and one of five mNG-tagged proteins (partner-mNG; green) simultaneously imaged at the equatorial plane. Left: for each pair a representative single-particle montage shows the temporal evolution of an exocyst-mCh cluster (top row) alongside the indicated mNG fusion punctum (Sec2, Msb3, Msb4, Gyp5 or Gyl1; n= 171, 43, 31, 80 and 110; bottom row). Right: Bar graphs show the percentage of exocyst-mCh clusters colocalizing with the indicated mNG fusion. **(c)** Representative images of cells expressing exocyst-mCh (left) and Gyp5-mNG (centre) for the indicated genetic backgrounds. Merged images (right) show exocyst-mCh in magenta and Gyp5-mNG in green. Scale bar, 1 µm. **(d)** Left: AF3 model of the Gyl1–Gyp5 heterodimer coloured by chain (Gyl1, vermilion; Gyp5, bluish green). Interacting atom pairs at the interface (inter-protein atoms within contact distance whose per-atom pLDDT > 70) are shown as lines coloured by interface-pLDDT; domain schematics (IDR, GAP, coiled-coil) are aligned to residue index. Right: AF3 model highlighting the selected interaction domain (SID) in Gyp5 as defined by yeast two-hybrid (Y2H) (black).

We performed simultaneous dual-colour imaging of cells expressing exocyst fused to mCh (exocyst-mCh) and a GAP fused to mNG. For comparison, we also imaged cells expressing exocyst-mCh and the GEF Sec2-mNG. Upon fluorescence labeling, each isolated event can be observed as a diffraction-limited punctum (i.e. spot) associated with the plasma membrane, normally in mother cells and sufficiently large buds. We then quantified the spatio-temporal correlation of isolated exocytic events labelled with exocyst-mCh with each of the mNG-fusions. As expected, the Sec2-mNG signal was detected in the majority of exocytic events (82%, *n =* 171 events); similarly, Gyp5-mNG was detected in most events (89%, *n* = 80 events). In contrast, the mNG-Msb3 and mNG-Msb4 signals could not be detected in any of the isolated exocytic events imaged (*n =* 43 and 31 events, respectively) (Fig. 4b), indicating that Gyp5 is the predominant Sec4 GAP in exocytic events.

Because Gyp5 was found in close proximity to Gyl1 (Fig 3c-d), we investigated the prevalence of the non-catalytically active GAP in exocytic events. Simultaneous dual-colour imaging and single-particle tracking showed that 89% of exocytic events had detectable Gyl1-mNG (*n* = 110 events) (Fig. 4b). Consistent with its role in a complex with Gyp5 ^34^, deletion of GYL1 abolished bud-tip, neck, and punctate localization of Gyp5-mNG (Fig. 4c). Reciprocally, in cells lacking GYP5, Gyl1-mNG diffuses throughout the cytoplasm (Fig. S4a). To link the role of Gyp5 in secretory vesicles with the binding to Gyl1, we repeated the AP-MS upon cross-linking extracts of *Δgyl1* cells (Fig. 4c). As expected, we could not detect specific cross-linking between Gyp5-GFP and Myo2 in *Δgyl1* cells (Fig. 3d), indicating that the proximity between Gyp5 and the motor protein is specific to the process of exocytosis.

To understand the structural basis of the Gyl1-Gyp5 interplay, we predicted the heterodimer structure with AlphaFold3 (AF3) ^44^. In the model, both proteins have similar structures with an N-terminal intrinsically disordered region, followed by a GAP domain and a C-terminal helix that forms a coiled-coil in the heterodimer. AF3 generated a high-confidence model in which Gyl1 and Gyp5 GAP domains establish few interactions, but they are held together through intimate contacts between the corresponding coiled-coil domains. 94.2% of the inter-chain contacts cluster between residues 722 to 868 and 554 to 694 of Gyp5 and Gyl1, respectively (Fig. 4d, Fig. S4 b-d). The predicted interaction region matches the interaction domain of Gyp5 (residues 750 to 829) selected by yeast two-hybrid using Gyl1 as bait (Fig. 4d, Fig. S4e). These results suggest that the Gyl1 coiled-coil might be important for the role of Gyp5 in exocytosis. Indeed, in cells expressing a C-terminal truncation of Gyl1 (*gyl1-ΔC*, which lacks the Gyp5-binding coiled-coil), Gyp5-mNG signal is cytosolic, phenocopying *Δgyl1* cells (Fig. 4c). These results demonstrate that the interaction between Gyl1 and Gyp5 coiled-coils is specifically required for the recruitment of the GAP to exocytic events and that the Gyl1/Gyp5 heterodimer is the prevalent GAP module on the surface of tethered secretory vesicles.

### Exocytic events undergo a fast switch of GEF:GAP stoichiometry

The stoichiometry between GEF and GAP activities is central to understanding the regulation of exocytosis because it is thought to balance the levels of GDP and GTP-bound Sec4 ^14,41^. To estimate the average number of mNG fusions present in individual exocytic events, we employed a fluorescence intensity-ratiometric assay using Cse4-mNG kinetochore clusters as an internal reference ^45^ (Methods). The average number of Sec2-mNG (7 ± 1), which agrees with previous measurements (8 ± 1) ^3^, is smaller than the average number of Gyl1-mNG, Gyp5-mNG, Myo2-mNG and Smy1-mNG present in exocytic events (11 ± 2, 12 ± 2, 14 ± 2 and 13 ± 2 copies, respectively; Fig. 5a). Importantly for the mechanism of exocytosis, this does not imply that the GEF is permanently outnumbered by the other components of the vesicle surface, as the dynamics in number cannot be captured by this assay.

**Figure 5.**
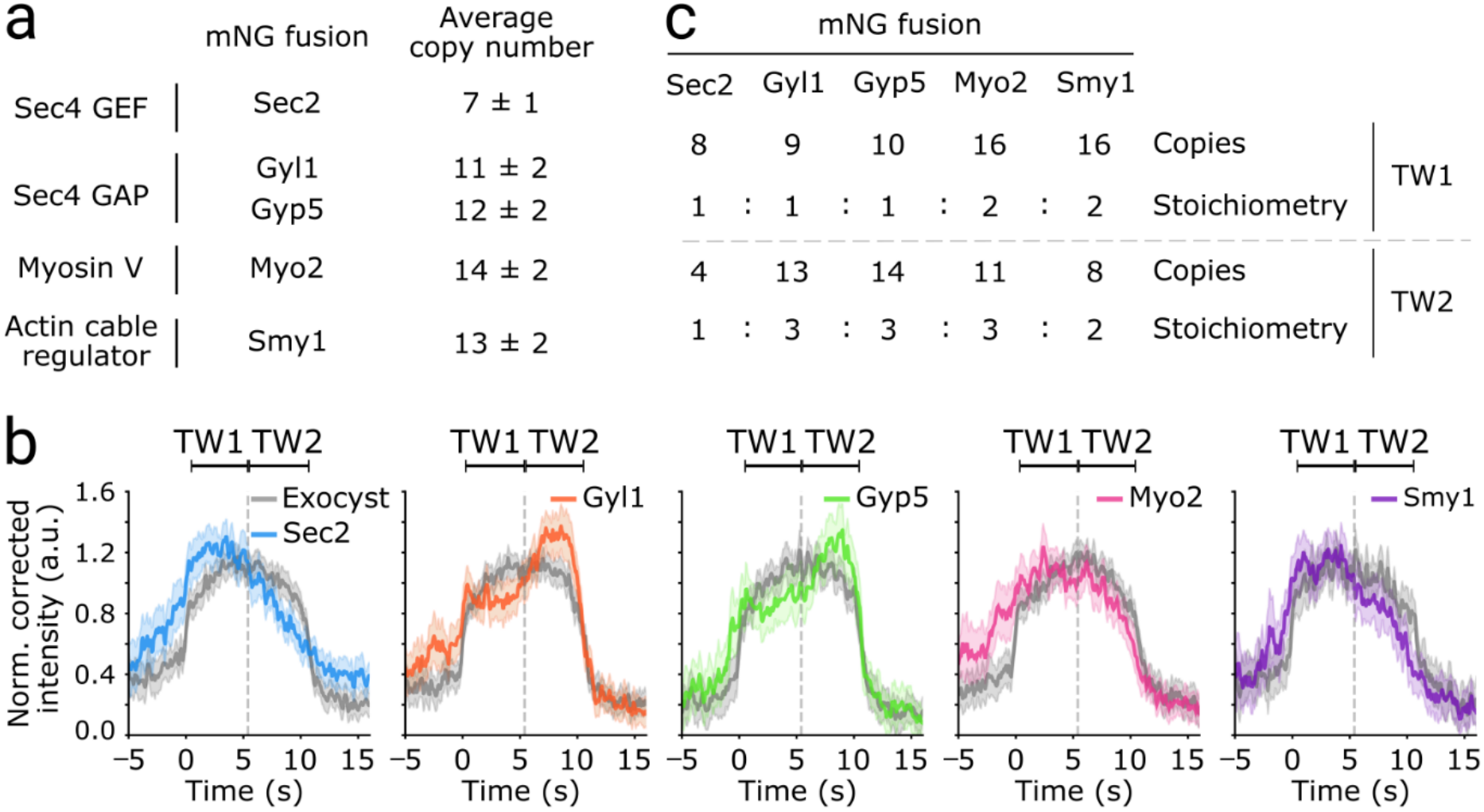
Stoichiometry and dynamics of the vesicle components. **(a)** Average copy number (± pooled SEM) of the indicated mNG fusion in individual exocytic events (see Methods). **(b)** Average normalized intensity profiles of exocyst-mCh (light gray) and the indicated mNG fusion (coloured). Profiles were aligned to the initial clustering of exocyst-mCh, which was arbitrarily assigned to t = 0 s. Shaded regions indicate 95% confidence intervals. The vertical dashed line marks the transition between TW1 and TW2, defined by the onset of the second increase in the average Gyl1-mNG intensity profile (t ≈ 5.4 s). Sec2-mNG, *n* = 59; Gyl1-mNG, *n* = 64; Gyp5-mNG, *n* = 33; Myo2-mNG, *n* = 46; Smy1-mNG, *n* = 27. **(c)** Time-resolved copy numbers of indicate mNG fusion during the two time-windows (TW1 and TW2). For each mNG fusion, the average copy number (top) and the relative stoichiometry (bottom) is given.

To time-resolve the stoichiometry of the vesicle components along exocytosis, we performed single-particle tracking of mNG fusions and analysed the corresponding average intensity profiles in isolated exocytic events labelled with exocyst-mCh (Methods). Temporal intensity profiles were aligned in time to the initial clustering of exocyst-mCh (t = 0 s) (Fig. 5b). In agreement with previous results, exocyst-mCh clusters present an average lifetime of 10.8 ± 3.4 s, also consistent across all the imaged strains (Fig. S5a) ^3,26^. Interestingly, the fluorescence intensity of Sec2-mNG, Gyl1-mNG, Gyp5-mNG, Myo2-mNG and Smy1-mNG puncta follows different patterns across time (Fig. 5b-c). While Sec2-mNG, Myo2-mNG and Smy1-mNG average intensity profiles present a single plateau followed by a progressive decrease of the average intensity, both Gyl1-mNG and Gyp5-mNG tracks displayed a characteristic biphasic average intensity profile. This sharp GAP intensity switch allowed us to define two symmetric time-windows during tethering: Time-window 1 (TW1, 0 to 5.4 s of the process) is characterised by lower levels of the GAP; Time-window 2 (TW2, 5.4 to 10.8 s of the process) corresponds to the time when the level of the GAP module is higher (Fig. 5b). We then approximated the copy number within each time-window, derived from the integrated intensity of mNG fusion and the Cse4-mNG reference. As expected for the GAP heterodimer, the number of Gyl1-mNG and Gyp5-mNG is equimolar in both time-windows, corresponding to 9-10 and 13-14 Gyl1/Gyp5 heterodimers in TW1 and TW2, respectively. In contrast, Sec2-mNG and Myo2-mNG decrease from approximately 8 and 16 copies in TW1, respectively, to 4 and 11 copies in TW2, respectively. Similarly, Smy1-mNG decreased from approximately 16 in TW1 to 8 copies in TW2. Overall, Sec2, Gyl1, Gyp5, Myo2 and Smy1 have a 1:1:1:2:2 stoichiometry during TW1 and a 1:3:3:3:2 stoichiometry during TW2, on average (Fig. 5c, Fig. S5b), linking a time-dependent switch in GEF:GAP ratio to exocytic events.

### The Gyl1/Gyp5 heterodimer does not control secretory vesicle components stoichiometry

The exchange of a GEF by a GAP induces the inactivation of GTPases ^46^. Given the coincidence of equimolar Sec2 and Gyl1/Gyp5 heterodimer on the vesicle surface, we speculated that the GAP might limit the Sec4:GTP levels during TW1, and consequently, the recruitment of effectors.

To probe the role of the Gyl1/Gyp5 heterodimer, we first analysed the copy number of its neighboring proteins on the vesicle surface, Sec2 and Myo2, in the *Δgyl1* cells. Unexpectedly, in the absence of the Gyl1/Gyp5 heterodimer, we could not detect any change in the maximum intensity of Sec2-mNG and Myo2-mNG puncta (Fig. 6a), which occurs during TW1. These observations were further confirmed by measuring the average copy number in exocytic events using the fluorescence intensity-ratiometric assay (Fig. 6b). We also analysed the maximum intensity of exocyst-mCh puncta, but we could not detect any significant change upon GYL1 deletion (Fig. S6-1a). Overall, single-particle tracking and the intensity-ratiometric assay imply that the recruitment of Sec2 to the vesicle surface is not limited by the presence of the GAP in exocytic events, and that the Gyl1/Gyp5 heterodimer is not required to control the stoichiometry of Sec4 effectors, Myo2 and exocyst, during the beginning of tethering.

**Figure 6.**
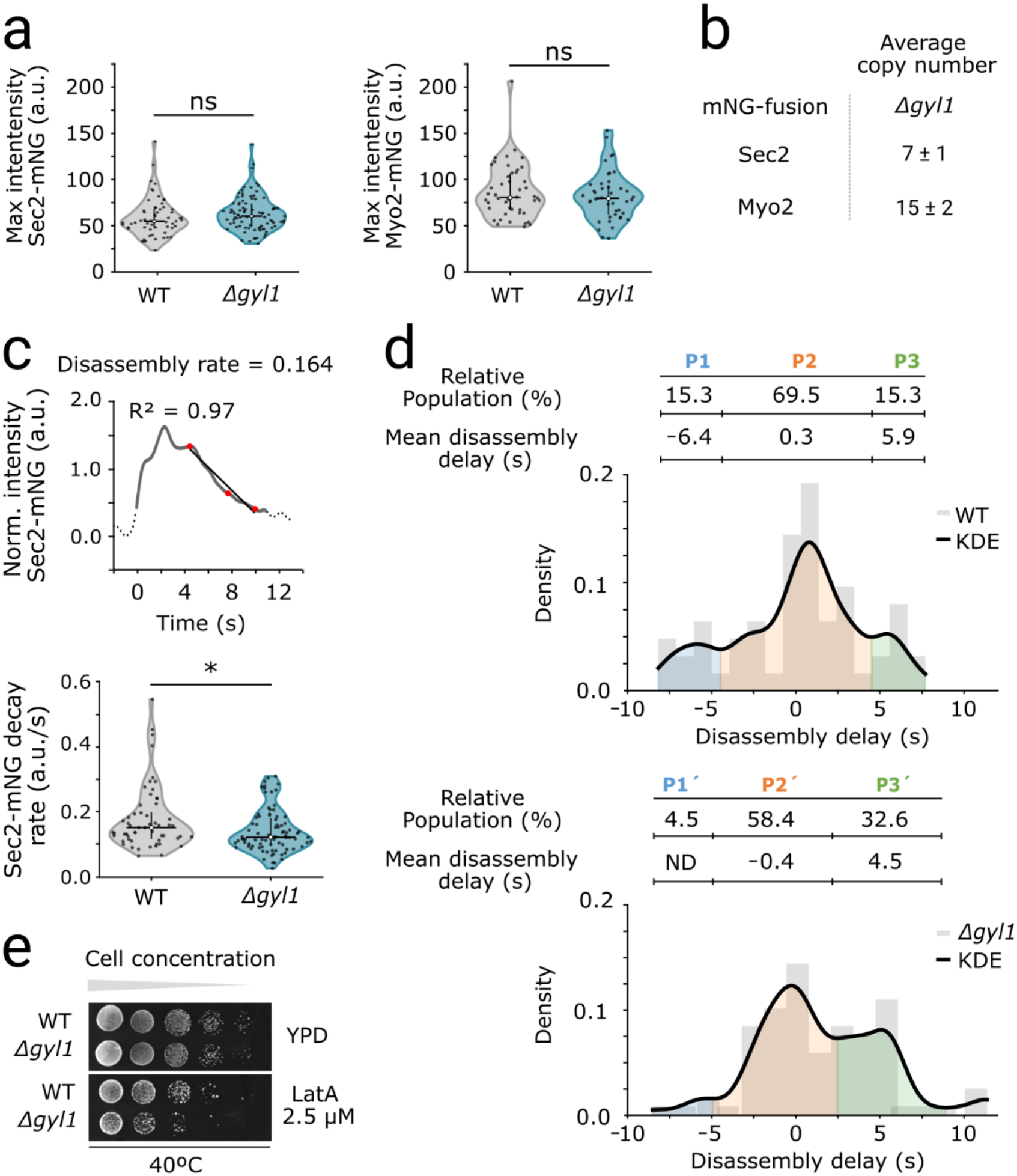
Functional analysis of the Gyl1/Gyp5 heterodimer. **(a)** Maximum fluorescence intensity of Sec2-mNG (left) and Myo2-mNG (right) clusters in WT (*n* = 59 and 46, respectively) and *Δgyl1* (*n* = 89 and 43, respectively) cells. Violin plots show the distribution of maximum intensity values for individual tracks. Dots represent individual tracks, and central bars indicate median ± interquartile range. Statistical significance was assessed using a Mann–Whitney U test; ns, not significant. **(b)** Average copy number of Sec2-mNG (n = 30) and Myo2-mNG (n = 32) in *Δgyl1* cells. Values indicate mean ± SD, see Methods. **(c)** Analysis of the disassembly rate of Sec2-mNG clusters. Representative example of the disassembly rate calculation (top). The decay phase of each normalized intensity profile (grey line) was fitted with a linear regression (black line), whose absolute slope was used as the disassembly rate. Red points indicate the region used for fitting, and R² values indicate goodness of fit. Distribution of Sec2-mNG clusters disassembly rates in WT and *Δgyl1* cells (bottom). Violin plots show individual track values, and central bars indicating median ± interquartile range. Statistical significance was assessed using a Mann–Whitney U test; ns, not significant; *p < 0.05. **(d)** Subpopulation analysis of exocytic events based on the disassembly delay (time difference between Sec2-mNG and exocyst-mCh disassembly) in WT (top) and *Δgyl1* (bottom) cells. Populations identified in WT (P1, P2 and P3) and in *Δgyl1* (P2’ and P3’) cells are colored shaded. The corresponding population size (%) and mean disassembly delay (s) is indicated. **(e)** Growth assay comparing WT and *Δgyl1* cells under heat stress (YPD rich medium at 40 °C) and heat + actin perturbation stress (YPD rich medium at 40 °C with 2.5 µM LatA) conditions. Serial dilutions of WT and *Δgyl1* cells were spotted and grown for 2 days (YPD) and 5 days (YPD + LatA).

### The functional analysis of the Gyl1/Gyp5 heterodimer unmasks heterogeneous populations of exocytic events

While it remains unclear what the function of the GAP heterodimer is during TW1, the accumulation of Gyl1/Gyp5 on the secretory vesicle in TW2 suggests that this module is critical for the termination of the exocytic event. To define how the GAP impacts exocytosis, we investigated the role of the Gyl1/Gyp5 heterodimer on the release of Sec2 and Sec4 effectors during TW2. The analysis of the terminal intensity decay of each track showed that for Sec2-mNG puncta, the disassembly rates in the *gyl1Δ* cells were 25% slower than in wild-type cells (Fig. 6c). In contrast, we could not detect an impact on the disassembly rate of ExHOS, which were imaged as exocyst-mCh puncta (Fig. S6-1b). Despite the impact on Sec2-mNG puncta disassembly rate, in *Δgyl1* cells, the average lifetimes of Sec2-mNG and Myo2-mNG puncta were not significantly affected by the lack of the GAP module (Fig. S6-1c, d).

Because data averaging may mask the heterogeneity present in cells, we quantified individual exocytic events. Single-particle tracking with ExoFILT, a deep-learning tool that increases the tracking throughput, allowed us to acquire sufficiently large datasets to capture heterogeneity^26^. For each exocytic event, we computed the time difference between Sec2-mNG and exocyst-mCh puncta disassembly. Wild-type cells show three populations of exocytic events with different dynamics: P1, with a mean disassembly delay of -6.4 s (Sec2-mNG molecules are released before the exocyst cluster, the ExHOS, disassembles), representing 15% of the events. P2, with a mean disassembly delay of 0.3 s (Sec2-mNG molecules are released at nearly the same time as exocyst cluster disassembles), representing 70% of the events. And P3, where Sec2-mNG molecules are released 5.9 s after exocyst cluster disassembles, on average, representing 15% of the events (Fig. 6d). However, the absence of the GAP resulted in an asymmetric delay of the Sec2 dynamics: in the *Δgyl1* cells, the P1’ population became negligible, P2’ population remained as the predominant population with 60% of the events, and the P3’s population increased 2-fold. An equivalent analysis of the dynamics of Myo2-mNG puncta did not identify distinct populations of events, in either wild-type or *Δgyl1* cells (Fig. S6-2a). Thus, single exocytic event analysis aided by ExoFILT revealed the different populations of exocytic events defined by characteristic dynamics of Sec2 release.

We then investigated the functional relevance of the P1 exocytic events, where Sec2 is released about 6 s before the exocyst cluster (i.e. the ExHOS) disassembles. As expected for the limited size of P1, under standard laboratory growth conditions *gyl1Δ* cells present no significant growth defect (Fig. S6-2b). In agreement, the overall secretion of the exocytosis cargo Bgl2 does not seem to be affected by the lack of Gyl1 (Fig. S6-2c). In contrast, a growth test suggests that the function of the Gyl1/Gyp5 heterodimer might be essential under non-optimal conditions, including high temperatures and when actin polymerization is compromised (Fig. 6e). Overall, our results indicate that the Gyl1/Gyp5 heterodimer is required for the correct clearance of Sec2 after vesicle fusion, coordinating the dynamics of exocyst and Sec2 and minimizing the number of events where ExHOS disassembles before Sec2 puncta through a mechanism that has not been explored. Future studies are required to improve our understanding of the mechanistic heterogeneity of exocytosis and the role of the different populations of exocytic events.

## Discussion

The combination of quantitative live-cell imaging, structural predictions, and integrative modeling allowed us to reconstruct a global architecture of the tethering machinery. Time-resolved stoichiometry provided fundamental insight into the temporal control of exocytosis. We showed that the Gyl1/Gyp5 heterodimer is the predominant Rab-GAP during tethering, and that it follows a 2-step recruitment behavior unique among the components of exocytosis analysed to date (Fig. 5) ^3,21^. The second recruitment of Gyl1 and Gyp5 on the vesicle surface (4 molecules each, about a 50% increment) marks the transition from TW1 to TW2. Using exocyst-mCh dynamics as reference, we could link changes in the stoichiometry of the exocytic machinery to the intermediate steps of the vesicle movement and the expansion of the ExHOS that occur during the process of exocytosis ^3^ (Fig. 7).

**Figure 7.**
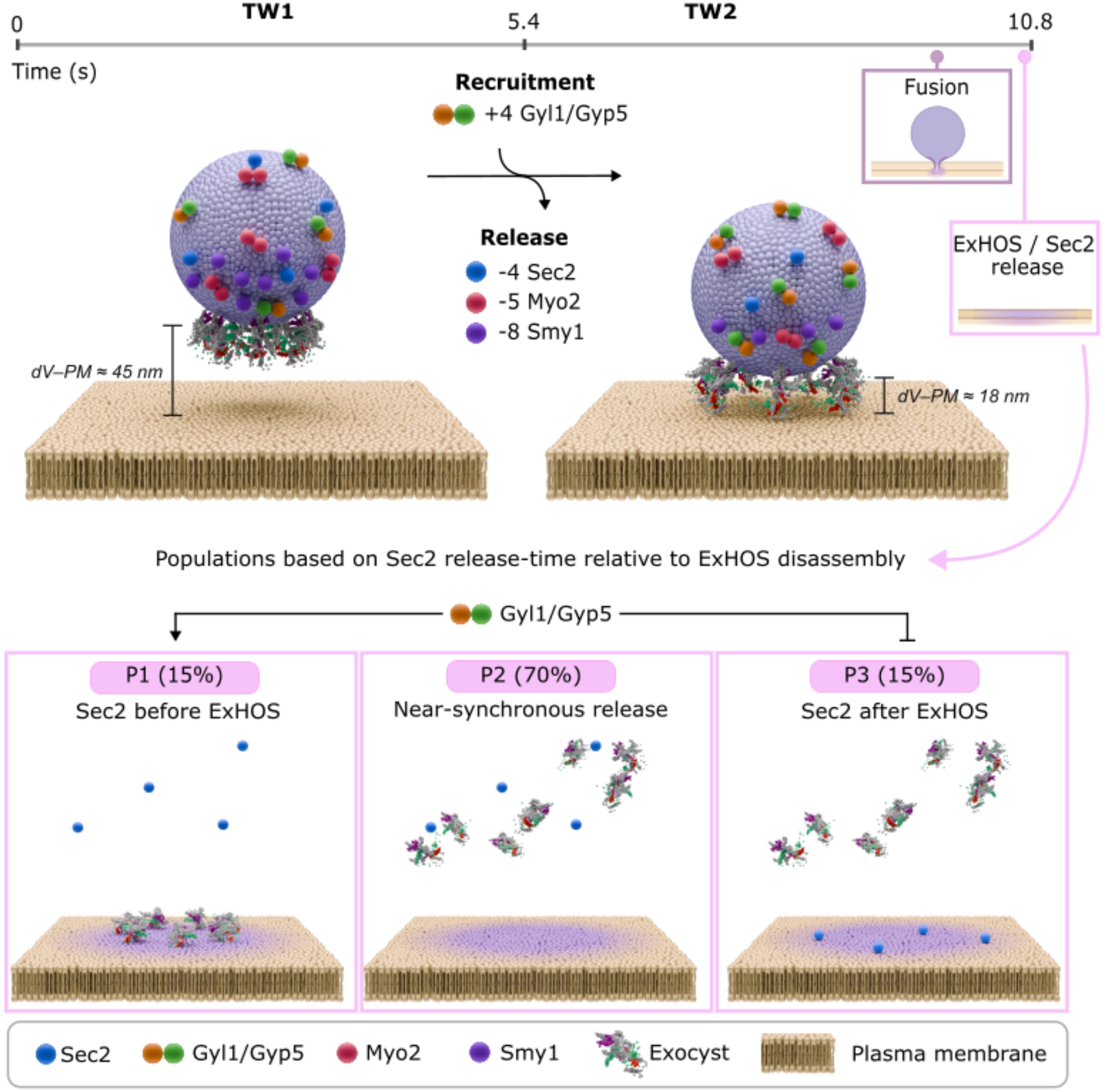
Time-resolved architecture and stoichiometry dynamics during vesicle tethering. Top: Structural model representing how seven exocyst complexes in open-hand conformations form an exocyst higher-order structure (ExHOS) that tethers a secretory vesicle (light purple) to the plasma membrane (beige) at the beginning of the two temporal windows (TW1 and TW2). The stoichiometry measured for each time-window is represented by coloured beads, and the estimated gains and loss are indicated in the transition from TW1 to TW2. While Gyl1/Gyp5 (orange-green pair), Sec2 (blue) and Myo2 (magenta) present a symmetric distribution along the vesicle surface, the distribution of multiple Smy1 (dark purple) is biased towards the region of the vesicle facing the ExHOS and the plasma membrane. During the transition from TW1 to TW2, Gyl1/Gyp5 copy number increases, whereas Sec2, Myo2 and Smy1 copy numbers decrease, suggesting a remodeling of the vesicle-associated transport and Sec4-regulatory machinery. The pink-bordered inset (right) illustrates the fusion of the secretory vesicle with the plasma membrane. Bottom: After fusion, the disassembly of Sec2 and exocyst clusters follow three different modalities. P1, where Sec2 leaves before the exocyst; P2, where both signals disappear together; and P3, where Sec2 persists after exocyst disassembly.

The structural model indicates that the GEF and the GAP occupy similar positions on the vesicle surface. Indeed, the estimated GFP-Sec4 number in secretory vesicles (50 ± 14 copies^10^) is large enough to accommodate interactions with both factors. Therefore, Sec4-GTP is likely distributed across the vesicle surface, which is further supported by the average location of Myo2-mNG, an effector of the Rab GTPase. The cooperativity between the binding of Sec15 to Sec4-GTP and Sec3/Exo70 to components of the plasma membrane could explain how multiple exocysts selectively accumulate, forming the ExHOS, at the interface between the vesicle and the plasma membrane (Fig. 7). The average position of Smy1-mNG sets it apart, likely reflecting its dual role as a facilitator of Myo2-Sec4 vesicle transport and an inhibitor of actin cable assembly ^12,13^. Consistently, Smy1 has been shown to bind vesicles without direct interaction with Sec4 ^10,11,47^.

While other GAP proteins might compensate for the loss of the Gyl1/Gyp5 heterodimer in *Δgyl1* cells ^41^, the lack of measurable phenotypes complicates functional analysis of the Sec4 GTP hydrolysis during TW1. Nevertheless, site-directed mutagenesis of the Sec4 catalytic site has showed that the rate of GTP hydrolysis impacts the rate of tethering ^17,21^. Continuous cycling between Sec4-GDP and Sec4-GTP on the vesicle surface might facilitates the exchange of Sec4 effectors. This might be important to prevent premature vesicle engagement, before the suitability of the tethering is confirmed by the specific pairing of vesicle and plasma membrane SNAREs ^48^. The exchange of effector molecules might provide conformational dynamisms required to adapt the spatial arrangement of the exocytic machinery to the large vesicle movement during the early stages of tethering. The reconstruction of the exocyst bound to a vesicle shows few lateral contacts between subunits, which provides molecular basis for a conformational stochasticity. Such plasticity might accommodate the ExHOS to the changing geometry as the vesicle approaches the plasma membrane. Indeed, during TW1 the mean ExHOS radius expands from 19 nm to more than 35 nm as the vesicle is pulled from about 45 nm to about 18 nm from the plasma membrane ^3^ (Fig. 7).

Being disconnected from the ExHOS, it is unlikely that Gyl1 and Gyp5 directly contribute to the vesicle movement during tethering and subsequent fusion. Instead, we suggest that their main role might be related to the coordination of protein dynamics in TW2. The switch from TW1 to TW2 coincides with the moment when the vesicle resumes its journey towards the plasma membrane after being held at about 18 nm ^3^, the longest of the intermediate steps of the tethering (Fig. 7). During TW2, when the GAP levels are higher, Myo2, Sec2, and Smy1 are progressively released from the vesicle surface (Fig. 5b, c). However, the release of Sec2 follows three different behaviors in the cell (Fig. 6d). The Gyl1/Gyp5 heterodimer is required for the population of exocytic events characterized by an unusual clearance of Sec2 6.4 s before the ExHOS disassembles, on average. The GAP is also required to minimize the number of events where the ExHOS disassembles prior to Sec2 release (Fig. 7). While the Gyl1/Gyp5 heterodimer is dispensable in cells grown at optimal conditions, under more demanding circumstances (40 °C and in the presence of LatA, a drug that targets actin cables), the GAP module is required for normal cell growth (Fig. 6e). This observation suggests that the various mechanistic modalities of the exocytosis pathway may acquire greater or lesser relevance depending on the cellular growth context.

Exocytosis is responsible for transporting cargoes with changing requirements (e.g., size, temporal control, destination), which calls for a mechanistic flexibility that can accommodate this heterogeneity. Averaging cellular phenomena inevitably masks mechanistic nuances, whose functional relevance might not be captured by the conditions typically used in the lab. The heterogeneity of exocytic events often cannot be tackled because low-throughput analysis limit the statistical power of small datasets. Here, we applied our recently developed deep-learning tool that accelerates bioimage analysis ^26^ to identify different modalities of exocytosis. While standardized experimental conditions are essential for cell biology, they limit the study of cellular processes in all their flavours. Thus, better methods should be developed to integrate data obtained from spatially and temporally heterogeneous samples into accurate, precise, and complete models of cellular mechanisms.

## Materials and Methods

### Yeast strain generation

Strains expressing endogenous protein fusions were generated by homologous recombination. For C-terminal tagging, PCR-amplified cassettes were generated using the pFA6 plasmid system ^49,50^ (Table S6). For seamless N-terminal tagging, a two-step strategy was used as described by Khmelinskii et al. ^51^. Correct genomic integration was verified by colony PCR, and fluorescent fusions were additionally confirmed by live-cell imaging. Deletion and truncation strains (*Δgyl1*, *Δgyp5*, and the C-terminal truncation mutant gyl1(1-579)) were generated by direct replacement of the corresponding genomic region with a URA3-containing cassette. Strains used for PICT and simultaneous dual-colour imaging experiments were generated by Synthetic Genetic Array (SGA)-based crossing ^52^. Strains that showed growth defects were excluded, including the strain expressing mNG-Sec4. The list of strains is provided in Table S2.

### Live-cell imaging

For all live-cell imaging experiments, cells were grown overnight in YPD at 25 °C with shaking at 180 rpm. The following morning, cultures were diluted into low-fluorescence medium (Low-fluorescence Yeast Nitrogen Base without amino acids, folic acid and riboflavin, supplemented with 2% complete drop-out mixture without tryptophan, and 2% glucose) and grown for 5 h until OD₆₀₀ = 0.6–1.0. Cells were attached to Concanavalin A-coated glass coverslips (1 mg/mL, 20 min at room temperature) and washed three times with low-fluorescence medium before imaging.

#### Microscope setups

All images were obtained with a Nikon Eclipse Ti2-E inverted microscope controlled by μManager software 2.0 ^53^ and configured in three optical setups depending on the experiment:

Setup 1 (sequential imaging): Prime 95B sCMOS camera (Photometrics), SR HP Apo TIRF 100×/1.49 NA objective (Nikon), 488 nm 50 mW and 561 nm 150 mW lasers (Coherent OBIS) from the iLas2 illumination module (Gataca Systems, Modular V2.0 software) for homogeneous illumination; ZET488/561x excitation, ZET488/561m-TRF emission, and ZT488/561rpc dichroic filters (all Chroma).

Setup 2 (Dual-colour simultaneous imaging): sCMOS Zyla 4.2 camera (Andor), SR HP Apo TIRF 100×/1.49 NA objective (Nikon); 488 nm 50 mW and 561 nm 150 mW lasers (Coherent OBIS) from the iLas2 illumination module (Gataca Systems, Modular V2.0 software); ZET488/561x excitation, ZT488/561rpc dichroic, ZET488/561m-TRF emission filters (all Chroma). Simultaneous dual-colour acquisition was achieved through an OptoSplit II Bypass image splitter (Cairn Research Ltd., Faversham, UK).

Setup 3 (PICT): sCMOS Zyla 4.2 camera (Andor), SR HP Apo TIRF 100×/1.49 NA objective (Nikon); SpectraX Lumencor LED illumination; 475/35 nm excitation for mNeonGreen (mNG) and 575/35 nm excitation for mCherry (mCh) (Chroma); FF505/606-Di01-25×36 dual band-pass dichroic mirror (Semrock); FF01-524/628-25 dual band-pass emission filter (Semrock). Channels were acquired sequentially.

#### Fluorescence imaging of protein localization

Images were acquired at the equatorial plane of the cell using microscope setup 1. Red and green channels were acquired sequentially with exposure times of 250–500 ms and laser powers of 40– 50% per channel, adjusted to avoid pixel saturation. This protocol was used to image Sec2-mNG, Gyl1-mNG, Gyp5-mNG, mNG-Msb3, and mNG-Msb4, together with Exo84-3xmCh (exocyst-mCh).

#### Simultaneous dual-colour live-cell imaging and Single-particle tracking

Single-particle tracking was performed largely as described in the ExoFILT workflow ^26^. Simultaneous dual-colour live-cell movies were acquired using microscope setup 2 at 25 °C. Movies were recorded at 8.7 fps for 70 s (exposure 80 ms per frame), using a 512 × 1024 pixel region of interest and 2×2 camera binning.

Time-lapses were pre-processed in Fiji ^54^ using a custom pipeline ^26^. Briefly, the images were split into channel 1 (exocyst-mCh) and channel 2 (mNG fusion). Extracellular background was reduced frame by frame by applying the rolling-ball algorithm (radius = 60 pixels), photobleaching was corrected by exponential fitting with the Fiji Bleach Correction plugin, and the images were slightly denoised with a 3D Gaussian filter (σ = 0.5 pixels spatially, 2 frames temporally).

The automated detection and linking of fluorescent puncta were performed on the exocyst-mCh channel using a custom Fiji/TrackMate pipeline ^26,55^. Puncta were detected with a Difference of Gaussians detector (particle diameter: 3 pixels) and linked with the Simple LAP tracker (maximum linking distance: 1.5 pixels; gap-closing distance: 2 pixels; maximum frame gap: 1). Tracks located near image borders, detected within the first or last 10 frames, or shorter than 16 frames were excluded from further analysis.

Exocyst-mCh tracks were filtered by the ExoFILT neural-network-based classifier ^26^, to provide a set of bona fide exocytic events and discard most ambiguous puncta. The bona fide events were further manually curated to only keep transient, nearly static, diffraction-limited puncta located at the plasma membrane also exhibiting an intensity well above the local background throughout their lifetime, free of overlap with neighboring events, and showing a clearly identifiable appearance and disappearance. Outlier filtering was subsequently applied based on the distribution of exocyst-mCh (C1) track durations: tracks were excluded if their duration fell outside the 5th–95th percentile range and outside the 85% highest-density interval of a Gaussian kernel density estimate (KDE) of the duration, thus removing extreme and low-probability events.

For dual-colour analysis, only manually curated bona fide exocytic events were retained. For each C1 exocyst-mCh track, the corresponding signal in C2 was only tracked when co-localization was visually observed, C1 tracks without a visually detectable co-localizing C2 signal were excluded from the dual-colour analysis. To ensure temporal consistency between channels, tracks were rejected when the ratio of track durations between C1 and C2 exceeded a threshold (C1/C2 > 3 or C2/C1 < 3).

For both channels, Intensity traces were extracted as the mean intensity within a circular ROI of radius *r* centred on the spot, minus the mean intensity of the surrounding annulus (*r* to 2*r*) to correct for local background, and normalized to the median intensity of the track. To compare events of different lifetimes, each trace was aligned to a reference event (t = 0; C2 appearance for exocyst–partner profiles, C1 appearance for inter-partner comparisons) and time normalized to C1/C2 track duration (0-1). Averaged normalized intensity traces were used to generate the average intensity profiles. This workflow was adapted from Puig-Tintó et al. ^3^.

#### Analysis of single-particle tracking

##### Track duration

For colocalizing tracks only, track duration was measured independently for each channel (C1 and C2) as the interval between a punctum’s first and last linked frames (TrackMate TRACK_DURATION; 0.115 s per frame).

##### Maximum brightness comparison

Track brightness was estimated from the maximum value of each track’s intensity profile (without median normalization), after smoothing the profile with a Gaussian filter (σ = 3). Track brightness distributions were compared between WT and *Δgyl1* cells using the non-parametric Mann–Whitney U test.

##### Disassembly delay

Disassembly delay was defined, for each colocalizing pair, as the difference between the C2 and C1 disassembly times, where each channel’s disassembly time is its track’s last detected frame (TrackMate TRACK_STOP). Positive values indicate that C2 persists after C1 disappears. Distributions were compared between WT and *Δgyl1* cells using the non-parametric Mann–Whitney U test.

##### Disassembly rate

Disassembly rates were calculated from normalized intensity profiles. Briefly, intensity profiles were first smoothed with a temporal rolling Gaussian filter (σ = 1). The decay phase was then identified based on a 55% drop in intensity after the maximum intensity peak/plateau. Three reference points along the decay were selected: the end of the plateau, the midpoint and the three-quarter point of the decay. A linear model was fitted to these three-anchor point, and the disassembly rate was defined as the fitted slope. Only tracks with a good linear fit (R² > 0.8) were retained for analysis. Disassembly rate distributions were compared between WT and *Δgyl1* cells using the non-parametric Mann–Whitney U test.

##### Univariate Subpopulation Analysis

Subpopulations were identified from the one-dimensional distributions of a single timing-derived feature -The C2-versus-C1 disassembly delay (stop shift)-using kernel density estimation (KDE). The probability density function was estimated with a Gaussian KDE (SciPy gaussian_kde, fixed bandwidth factor = 0.25) on a 512-point grid over the pooled WT and *Δgyl1* data, and local minima in the KDE profile were used as cut-points to partition the distribution into discrete subpopulations. Each individual track was then assigned to a subpopulation according to its associated interval, and disassembly delays were compared between WT and *Δgyl1* cells using the non-parametric Mann–Whitney U test.

##### Time-window Stoichiometry

Time-window stoichiometry was estimated from average time-aligned fluorescence intensity profiles. For each protein, colocalizing trajectories were first averaged with intensity normalization, temporal alignment to the C1 start frame and normalization of each trajectory’s time axis to its track duration. For each averaged profile, a time interval of interest was defined from 0 s to 10.8 s and divided into two temporal windows: window 1 (0–5.4 s) and window 2 (5.4–10.8 s). The background level was estimated from the mean intensity before the start of the analysis window and after its end, using the pre- and post-window regions of the averaged profile within the plotting range. The final background level was taken as the mean of these two values and subtracted from the intensity profile before stoichiometry estimation.

For each temporal window, the background-corrected intensity was integrated over time by trapezoidal numerical integration, yielding XTW1 and XTW2. Mean window intensities IMeanTW1 and IMeanTW2 were then calculated, and their ratio was used to define the relative brightness factor:

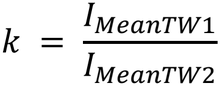

The average copy number measured independently for each protein (intensity-ratiometric assay) was used as a calibration constraint: it was taken as the total number of molecules over the analysis interval and partitioned between the two windows in proportion to their integrated intensities. The window-specific copy numbers were estimated by solving:

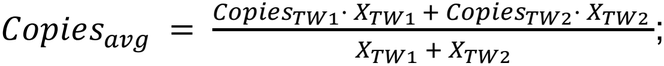

with,

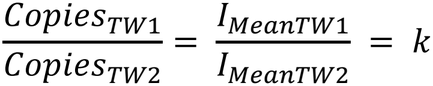

#### Protein interactions from Imaging Complexes after Translocation (PICT)

PICT is a live-cell imaging method that enables *in situ* characterization of protein–protein interactions and fluorophore-to-fluorophore distance estimations within and between protein complexes directly in living yeast cells. The full experimental protocol and image analysis pipeline have been described in detail previously ^23,27,56^.

PICT relies on the rapamycin-induced heterodimerization of FKBP and FRB ^57^ to recruit an FRB-tagged bait protein to static anchoring platforms, associated with the plasma membrane, labelled with FKBP. Proteins that interact directly or indirectly with the bait (prey) are co-recruited to these platforms and, if labelled with GFP or mNG, can be detected as diffraction-limited fluorescent puncta colocalizing with the mCh anchor signal. The immobilization of Sla2-based flat platforms by treatment with latrunculin A (LatA) and the spherical topology of yeast cells allow reproducible imaging of the anchored complexes, enabling fluorophore-to-fluorophore distance estimation with 2–5 nm precision ^23,58^. All PICT strains were generated in a *tor1-1 Δfpr1* background to prevent rapamycin-mediated Tor1 inhibition. All fluorescent fusions were expressed from their endogenous loci.

First, we assembled a list of 37 proteins that, based on literature and functional annotations in the Saccharomyces Genome Database ^59^, are likely to contribute to the mechanism of exocytosis (Table S1). We generated mNG-tagged strains for these candidates, and tested whether their mNG signal redistributed into discrete diffraction-limited puncta colocalizing with anchor-mCh upon recruitment of Exo70-FRB (which recruits the whole exocyst bound to a secretory vesicle ^23^). Sec4 and Sec17 could not be tested because their tagging impacts the cell fitness. Recruitment to the anchor-mCh was quantified in Fiji using a diffraction-limited spot-overlap macro ^60^. In each cell, red spots (the exocyst; “dock”) and green spots (the prey) were detected, adjusting the green spot-detection sensitivity to the signal of each prey; the per-cell readout was the overlap area between green and red spots divided by the total red (exocyst) area (Area_ovl/Area_dck). For each protein, the recruitment score was defined as the mean of this ratio in rapamycin-treated cells divided by its mean in untreated control cells, and its uncertainty was obtained by error propagation for a ratio of means, SD = score × √[(SD_treated/mean_treated)² + (SD_control/mean_control)²]. The screen is shown for 27 of these fusions (Fig. 1b), excluding controls and strains with non-viable tags. Selected mNG fusions were included in the list of preys for further analysis when their mNG signal is redistributed into discrete diffraction-limited spots colocalizing with the anchor-mCh. mNG-Snc1 and mNG-Snc2 did not fulfil this criterion. Additionally, exocyst subunits were included in the list of preys as N-terminal fusions with GFP and as C-terminal fusions with mNG, as both have been validated previously ^23^.

Then, we performed systematic distance estimations to characterize intra-complex and inter-complex spatial organization. Strains were generated to express one exocyst subunit (Sec3, Sec5, Sec6, Sec8, Sec10, Sec15, Exo70, and Exo84) at a time as bait-FRB, combined with the expression of a protein from the preys list (note that this includes intra-complex and inter-complex pairs of proteins). Overall, we generated a collection of 146 strains whose growth was not impaired.

Before imaging, cells were treated sequentially with low-fluorescence media containing rapamycin (10 µM) for 10 minutes and low-fluorescence media containing rapamycin (10 µM) and LatA (200 µM) for 10 more minutes. Cells were imaged at the equatorial plane. Images were acquired with microscope setup 3 using sequential two-channel illumination with 2.5 s exposure per channel.

#### Fluorophore-to-fluorophore distance estimations

PICT datasets were analysed using PyF2F ^56^ to estimate distances between fluorophore pairs. The pipeline comprises: (i) registration map calculation from bead images using a global affine transformation; (ii) image pre-processing by rolling-ball background subtraction and median-filter cytoplasmic correction; (iii) diffraction-limited spot detection, spot-pair linking, and chromatic aberration correction; (iv) filtering of high-quality, in-focus spot-pairs using 2D kernel density estimation (KDE) and 2D Gaussian fitting; and (v) centroid-to-centroid distance estimation by Maximum Likelihood Estimation (MLE) under a Rician distribution with iterative bootstrap-based outlier rejection.

Analysis parameters were optimized for our optical system (100×/1.49 NA objective; 6.45 μm pixel size): digital pixel size 64.5 nm; image registration with 99.5% percentile detection and global affine warping; background subtraction with rolling-ball radius 70 pixels and median filter radius 10 pixels; spot detection diameter 11 pixels; spot-pair linking with maximum displacement of 2 pixels (intra-complex) or 3 pixels (inter-complex); spot-pair filtering with maximum distance-to-cell-contour 13 pixels, maximum nearest-neighbor distance 9 pixels, 2D-KDE threshold 0.5, and 2D-Gaussian R² threshold 0.35; MLE bootstrap cutoff at one-third of the distance distribution tail. Overall, a dataset of 123 distances was generated.

### Integrative modeling of the tethering architecture

The molecular architecture of the exocyst (Sec3, Sec5, Sec6, Sec8, Sec10, Sec15, Exo70, and Exo84) in its vesicle-interacting state was computed using integrative modeling. The workflow followed four stages: (i) gathering of experimental information, (ii) defining model representation and spatial restraints, (iii) structural sampling, and (iv) model analysis and validation ^61,62^. The modeling protocol was scripted using the Python Modeling Interface (PMI) package, a library for modeling macromolecular complex structures based on our open-source *Integrative Modeling Platform* (IMP v2.21 ^28^; https://integrativemodeling.org).

#### Experimental information

Fluorophore-to-fluorophore distances: a total of 123 distance estimations between specific anchor–prey pairs were computed from 3,272 high-quality PICT images using PyF2F ^23,56^ (Table S3). Fluorophore-to-protein maximum separations were used to constrain the position of each exocyst subunit terminus relative to its fluorophore; maximum separations were estimated from linker lengths as detailed in Table S5. Protein–protein interactions between exocyst subunits from published yeast two-hybrid (Y2H) and co-immunoprecipitation (co-IP) experiments were used as additional proximity restraints (Table S4).

Exocyst subunit structure: coarse-grained representations of each exocyst subunit were derived from AF2 v2.3.2 predictions ^30^, using --max_template_date 2017-01-01 to avoid inclusion of the isolated yeast exocyst cryo-EM structure ^8^ as a modeling template. The CorEx (the core exocyst assembly region ^8^) assembly was predicted using AlphaFold-Multimer ^31^. Twenty-five predictions with different random seeds were computed for each target; the top five ranked predictions were used for assessment. Prediction accuracy was evaluated with per-residue pLDDT scores ^30,63^ and, for multimer predictions, with pTM, ipTM ^31^ and pDockQ ^64,65^ scores. Secondary structure was additionally predicted using PSSpred ^66^.

#### Model representation and spatial restraints

Each exocyst subunit was represented in a multiscale coarse-grained manner to balance the accuracy of the restraint formulation and the structural sampling efficiency. Regions were represented at different resolutions (amino acids per bead) based on AF2 pLDDT confidence: 1 aa/bead for pLDDT ≥ 90 (high confidence), 10 aa/bead for 70 ≤ pLDDT < 90 (medium confidence), and 20 aa/bead for pLDDT < 70 (low confidence; Table S7). The CorEx assembly was represented at 1 aa/bead throughout. Each fluorophore centroid was represented as a 1-Å-radius bead.

Spatial restraints included: (i) pairwise simple harmonic distance restraints for each fluorophore-to-fluorophore distance estimation; (ii) upper-bound harmonic restraints for fluorophore-to-terminus maximum separations; (iii) sequence connectivity restraints between consecutive beads; (iv) excluded volume restraints between non-bonded beads; and (v) protein-residue proximity restraints derived from Y2H interactions, applied to constrain inter-subunit contacts where *in situ* data alone were insufficient.

#### Structural sampling

Initial positions and orientations of all rigid bodies and flexible beads were randomized. Each sampling run comprised three optimization steps: (i) rigid body connectivity using 500 Replica Exchange Gibbs Monte Carlo (MC) steps ^67,68^; (ii) fluorophore position determination using 2,000 additional MC steps with exocyst subunit movers disabled; (iii) full system optimization for 5,000 and then 50,000 MC steps, the latter including excluded volume. Replica exchange used 4 replicas per run to maximize conformational sampling. The complete sampling comprised 100 independent runs of 57,500 MC steps each, coupled with parallel replica exchange, yielding approximately 5,000,000 model configurations.

#### Model analysis and validation

Good-scoring models were identified by splitting sampled models into two independent subsets (samples A and B) and applying Hierarchical DBSCAN clustering based on the distributions of scoring function terms ^62^. Models satisfying > 95% of all distance restraints (fluorophore-to-fluorophore and fluorophore-to-terminus) were retained for subsequent analysis. Sampling precision was estimated as the RMSD clustering threshold at which three criteria were simultaneously satisfied: χ² p-value < 0.05, Cramér’s V < 0.1, and > 80% of models retained in clusters containing ≥ 10 models from each sample ^61^. Model precision was quantified by the root-mean-square fluctuation (RMSF) of beads across the ensemble. Bead-wise precision was annotated using PrISM ^69^.

Validation used two complementary approaches. Models were first validated against the input distance restraints (Fig. S1-4) and then validated against data not used in modeling, including: (i) comparison with the exocyst cryo-EM structure (Fig. 2a) ^8^; (ii) comparison with the previously published *in situ* exocyst architecture ^23^; and (iii) integration of the secretory vesicle shape and radius derived from cryo-ET experiments ^3^. Localization probability density (LPD) maps were computed at a resolution equal to the sampling precision. Individual models and full ensembles were visualized in ChimeraX ^70^.

##### Proximity likelihood analysis

Proximity likelihood was calculated from the average pairwise distances between protein centroids across the structural ensemble. Mean distances were converted into normalized proximity scores using min–max scaling:

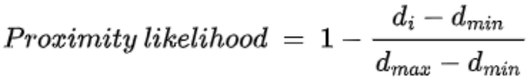

where *di* is the mean distance of a given protein pair, and *dmin* and *dmax* are the minimum and maximum mean distances observed among all pairs. Scores range from 0 (most distant pair) to 1 (closest pair).

### Gyl1/Gyp5 AlphaFold predictions

The Gyl1/Gyp5 heterodimer structure was predicted with the AlphaFold3 server ^44^ using the Gyl1 (Q04322) and Gyp5 (Q12344) protein sequences. Fifteen independent predictions with different random seeds were computed. Prediction accuracy was evaluated with per-residue pLDDT ^30,63^, PAE, pTM and ipTM scores ^31^. The top five ranked predictions were used for assessment, and the top-ranked prediction was used for visualization.

### Cryo-electron tomography

Cryo-electron tomograms were processed as described in detail by ^3^. Briefly, yeast cells expressing fluorescently tagged exocytic markers were vitrified, cryo-FIB milled into lamellae, correlated by cryo-fluorescence microscopy, and imaged by cryo-electron tomography. Tilt series were motion-corrected, aligned, and reconstructed following the workflow reported previously.

For the analysis presented here, the software Dynamo ^71^ was employed to perform subtomogram averaging (STA) in the vesicle–plasma membrane interstitial region. Despite this approach, no consistent exocyst-like density could be resolved, supporting the interpretation that the functional exocyst at tethering sites is highly conformationally heterogeneous and therefore not amenable to STA under current conditions. The secretory vesicle radius estimated from these tomograms was used as a structural constraint in the integrative modeling.

### Affinity purification coupled to mass spectrometry (AP-MS)

#### Cell lysis, cross-linking, and immunoprecipitation

Yeast cells were grown overnight at 30 °C and 180 rpm to saturation. Cultures were diluted into 200 mL YPD and grown at 30 °C to OD₆₀₀ = 0.8–1.0. Cells were harvested by centrifugation (1,000 × g, 10 min, 4 °C) and washed twice with resuspension buffer (50 mM HEPES, 150 mM NaCl, pH 7.4, supplemented with protease inhibitors: 100 ng/mL antipain, leupeptin, and pepstatin A in DMSO, and 1 mM PMSF). The final pellet was resuspended in 1 mL resuspension buffer, snap-frozen in liquid nitrogen, and lysed by cryogenic grinding using a Freezer/Mill 6775 (SPEX SamplePrep; 1 min pre-cooling, 3 cycles of 2 min grinding / 1 min cooling, rate 11). Lysates were resuspended in a 2 mL resuspension buffer and clarified by centrifugation (17,000 × g, 10 min, 4 °C).

Chemical cross-linking was performed with disuccinimidyl suberate (DSS; spacer arm 11.4 Å). A fresh 100 mM DSS stock (in DMSO) was equilibrated at room temperature for 10 min, then added to the lysate at a final concentration of 0.5 mM and incubated for 1 h at 4 °C with gentle mixing. The reaction was quenched with 100 mM glycine (15 min, at 4 °C). Samples were re-clarified by centrifugation (17,000 × g, 10 min, 4 °C).

GFP-Trap agarose beads (ChromoTek) and blocking agarose beads were equilibrated by three washes in the resuspension buffer. For each sample, 30 μL of blocking beads were pre-incubated with the lysate for 1 h at 4 °C on an orbital shaker to reduce nonspecific binding. The pre-cleared lysate was then incubated with 30 μL of GFP-Trap beads for 1 hour at 4 °C on an orbital shaker. Beads were collected by centrifugation (7,000 rpm, 30 s, 4 °C) and washed five times with stringent buffer (2 M NaCl, 8 M urea, 1% Triton X-100) followed by five washes with intermediate buffer (2 M NaCl, 1% Triton X-100) and finally five washes with PBS, changing tubes after the final wash of each condition.

#### Sample preparation

Beads were washed three times with 500 µl of 200 mM ammonium bicarbonate and 60 µl of 6M Urea / 200mM ammonium bicarbonate were added. Samples were then reduced with dithiothreitol (30 nmol, 37 °C, 60 min), alkylated in the dark with iodoacetamide (60 nmol, 25 °C, 30 min) and diluted to 1 M urea with 200 mM ammonium bicarbonate for trypsin digestion (1 µg, 37 °C, 8h, Promega cat # V5113).

After digestion, the peptide mix was acidified with formic acid and desalted with a MicroSpin C18 column (The Nest Group, Inc) prior to LC-MS/MS analysis.

#### Chromatographic and mass spectrometric analysis

Samples were analysed using an Orbitrap Fusion Lumos mass spectrometer (Thermo Fisher Scientific, San Jose, CA, USA) coupled to an EASY-nLC 1200 (Thermo Fisher Scientific (Proxeon), Odense, Denmark). Peptides were loaded directly onto the analytical column and were separated by reversed-phase chromatography using a 50-cm column with an inner diameter of 75 μm, packed with 2 μm C18 particles (Thermo Fisher Scientific, cat # ES903).

Chromatographic gradients started at 95% buffer A and 5% buffer B with a flow rate of 300 nl/min and gradually increased to 25% buffer B and 75% A in 52 min and then to 40% buffer B and 60% A in 8 min. After each analysis, the column was washed for 10 min with 100% buffer B. Buffer A: 0.1% formic acid in water. Buffer B: 0.1% formic acid in 80% acetonitrile.

The mass spectrometer was operated in positive ionization mode with nanospray voltage set at 2.4 kV and source temperature at 305 °C. The acquisition was performed in data-dependent acquisition (DDA) mode and full MS scans with 1 micro scans at resolution of 120,000 were used over a mass range of m/z 350-1400 with detection in the Orbitrap mass analyser. Auto gain control (AGC) was set to ‘standard’ and injection time to ‘auto’. In each cycle of data-dependent acquisition analysis, following each survey scan, the most intense ions above a threshold ion count of 10000 were selected for fragmentation. The number of selected precursor ions for fragmentation was determined by the “Top Speed” acquisition algorithm and a dynamic exclusion of 60 seconds. Fragment ion spectra were produced via high-energy collision dissociation (HCD) at normalized collision energy of 28% and they were acquired in the ion trap mass analyser. AGC and injection time were set to ‘Standard’ and ‘Dynamic’, respectively, and an isolation window of 1.4 m/z was used.

Digested bovine serum albumin (New England Biolabs cat # P8108S) was analysed between each sample to avoid sample carryover and to assure stability of the instrument and QCloud ^72^ has been used to control instrument longitudinal performance during the project.

#### Data Analysis

Acquired spectra were analysed using the Proteome Discoverer software suite (v2.5, Thermo Fisher Scientific) and the Mascot search engine (v2.6, Matrix Science) ^73^. The data was searched against Saccharomyces Genome database ^59^ (as in April 2022, 6049 entries) plus a list of common contaminants ^74^ and all the corresponding decoy entries ^75^. For peptide identification a precursor ion mass tolerance of 7 ppm was used for MS1 level, trypsin was chosen as enzyme and up to three missed cleavages were allowed. The fragment ion mass tolerance was set to 0.5 Da for MS2 spectra. Oxidation of methionine and N-terminal protein acetylation were used as variable modifications whereas carbamidomethylation on cysteines was set as a fixed modification. False discovery rate (FDR) in peptide identification was set to a maximum of 1%.

Peptide quantification data were retrieved from the “Precursor ions quantifier” node from Proteome Discoverer (v2.5) using 2 ppm mass tolerance for the peptide extracted ion current (XIC). The obtained values were used to calculate protein fold-changes and their corresponding p-value and adjusted p-values, calculated using Top3 peptide-area quantification.

The raw proteomics data have been deposited to the PRIDE ^76^ repository with the dataset identifier PXD084304.

### Yeast growth assay

Strain fitness was assessed by serial dilution spot assay. An initial cell suspension at OD₆₀₀ = 1.0 was prepared and subjected to 1:10 serial dilutions. Cells were spotted onto YPD or YPD + LatA 2.5 µM agar plates and incubated for 24 h to 15 days at 40, 30, or 10 °C. Growth was compared between engineered strains and a wild-type control.

### Bgl2 secretion assay

Bgl2 secretion assays were performed as previously described ^4,77^ with minor modifications. Overnight cultures were diluted into 20 mL YPD and grown at 25 °C to OD₆₀₀ = 1.0. Sodium azide (NaN₃) and sodium fluoride (NaF) were added to a final concentration of 10 mM each to arrest metabolism. Cells were pelleted (2,500 rpm, 5 min, room temperature) and washed twice with 20 mM Tris–HCl pH 7.5, 10 mM NaN₃, 10 mM NaF. The pellet was resuspended in 300 μL spheroplasting buffer (50 mM Tris–HCl pH 7.5, 1.4 M sorbitol, 10 mM NaN₃, 10 mM NaF, 30 mM 2-mercaptoethanol, 0.2 mg/mL zymolyase) and incubated at 37 °C for 30 min.

Spheroplasts were centrifuged at 1,000 rpm for 5 min at 4 °C. A 100 μL aliquot of the supernatant (extracellular pool) was mixed with SDS sample buffer. The remaining supernatant was aspirated and spheroplasts were washed twice with spheroplast wash buffer (50 mM Tris–HCl pH 7.5, 1.4 M sorbitol, 10 mM NaN₃, 10 mM NaF). Spheroplasts were lysed in lysis buffer (20 mM Tris–HCl pH 7.5, 100 mM NaCl, 2 mM MgCl₂, 0.5% Triton X-100, 1× protease inhibitor cocktail) for 10 min on ice. Lysates were cleared at 13,000 rpm for 5 min at 4 °C, and a 100 μL aliquot (intracellular pool) was mixed with SDS sample buffer. Samples were denatured at 95 °C for 5 min and analysed by SDS-PAGE and western blotting using an anti-Bgl2 antibody (gift from Prof. Randy Schekman; 1:2,000 in TBST + 5% milk). Three biological replicates were analysed. Band intensities were quantified using the Fiji Gel Analyser and normalised to total protein (Ponceau S staining). Secretion efficiency was calculated as: % secreted = [extracellular intensity / (extracellular + intracellular intensity)] × 100.

### Yeast two-hybrid

A yeast two-hybrid (Y2H) screen was performed by Hybrigenics Services (Paris, France) using *Saccharomyces cerevisiae* Gyl1 (YMR192W, amino acids 1–720) as bait, fused to the LexA DNA-binding domain in the pB29 vector (N-bait–LexA–C configuration). The screen was carried out against a *S. cerevisiae* G1 cDNA prey library cloned in the pB66 vector (N–GAL4 activation domain fusion).

Two independent screens were performed using the pB29 and pB66 systems. A total of 19 clones (pB29 screen; 45.3 million interactions tested) and 83 clones (pB66 screen; 53.8 million interactions tested) were recovered on selective medium lacking histidine. Positive interactions were ranked by Predicted Biological Score (PBS), where PBS-A represents the highest confidence interactions and PBS-C lower confidence hits. Experimental artifacts were excluded. The resulting interaction map is shown in Fig. S4e.

## Acknowledgements

We thank Randy Schekman for the sharing of reagents. This work was supported by the Human Frontiers Science Program (HFSP; grant RGP0017/2020), by Spanish funding agency (PID2024-162166NB-I00, PID2023-150068OB-I00 and PID2021-127773NB-I00 funded by MICIU/AEI/10.13039/501100011033/FEDER/UE, the Unidad de Ex-celencia María de Maeztu [CEX2018-000792-M and CEX2024-001431-M] and CNS2022-135349 funded by MICIU/AEI/10.13039/501100011033). I.E. was supported by NIH NIGMS grant R35GM151256. D.H.M. was supported by a Wellcome Trust/Royal Society Sir Henry Dale Fellowship (211193/Z/18/Z) and a Royal Society (RGS\R2\180284) grant.

