## Supplementary Information for "*In situ* quantitative reconstruction of secretory vesicle tethering exposes the role of Gyl1/Gyp5"

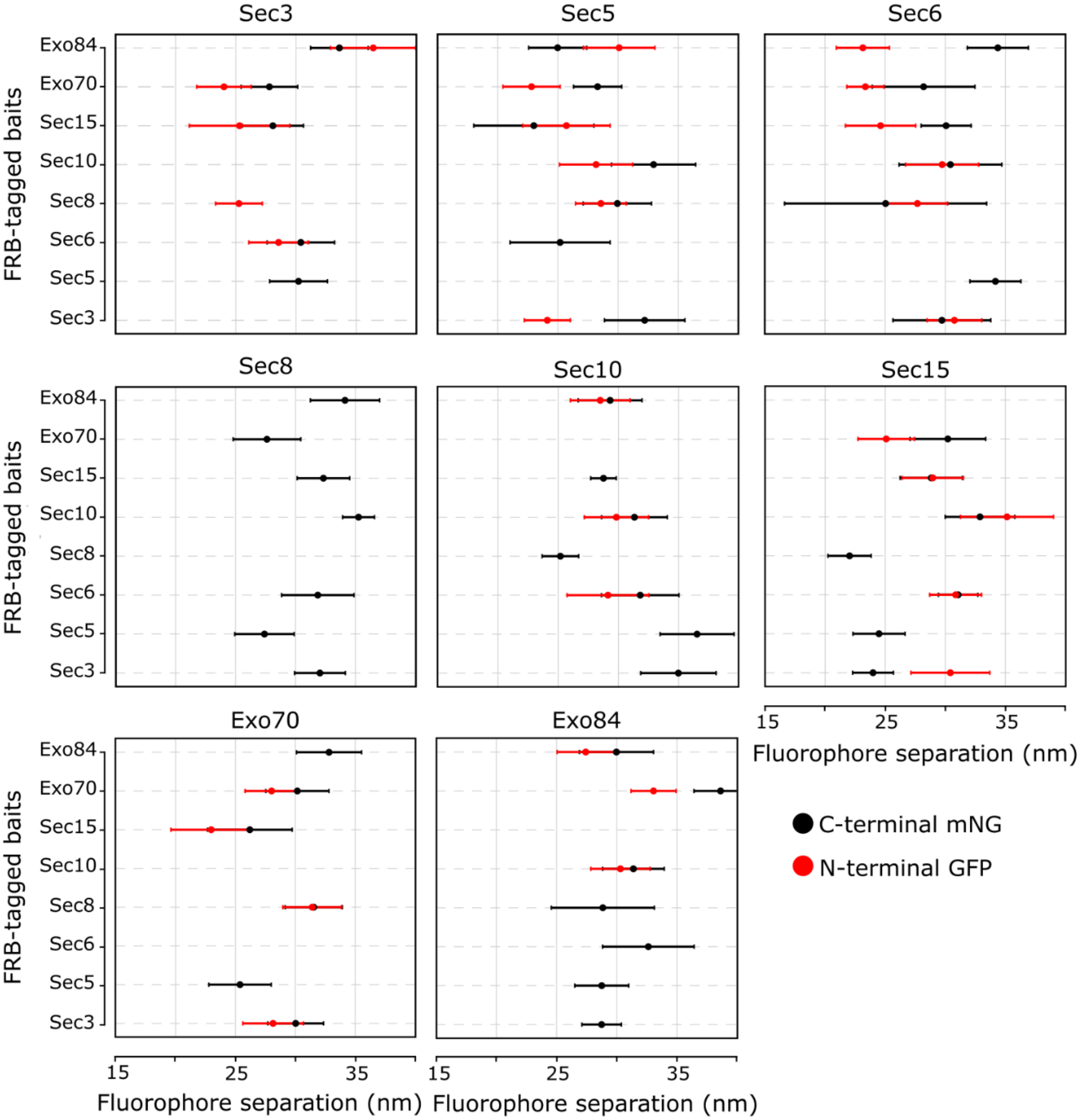

### Figure S1-1 | Dataset of distances between the anchor-mCh and fluorescently labelled exocyst subunits.

Distances between Sla2-RFP-FKBP and the fluorophore tagging the indicated exocyst subunit at the N-terminus (GFP, red lines) or at the C-terminus (mNG, black lines), measured in cells expressing the bait-FRB indicated on the Y axis. Error bars show the estimated standard error. For the distance values, see Table S3.

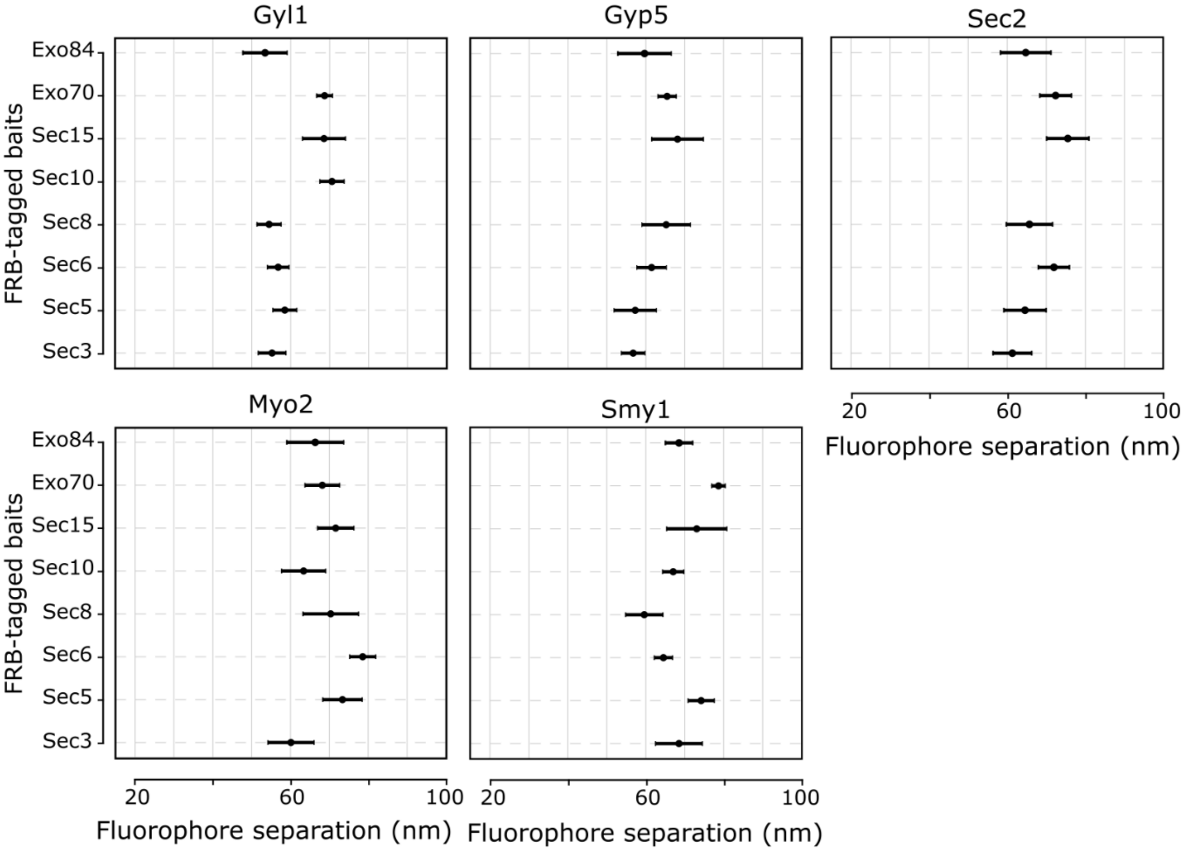


#### Figure S1-2 | Dataset of distances between the anchor-RFP-FKBP and mNG-labelled Gyl1, Gyp5, Sec2, Myo2, and Smy1.

Distances between Sla2-RFP-FKBP and the mNG tagging the C-terminus of the indicated prey, were measured in cells expressing the bait-FRB indicated in the Y axis. Error bars show the estimated standard error. For the distance values, see Table S3.

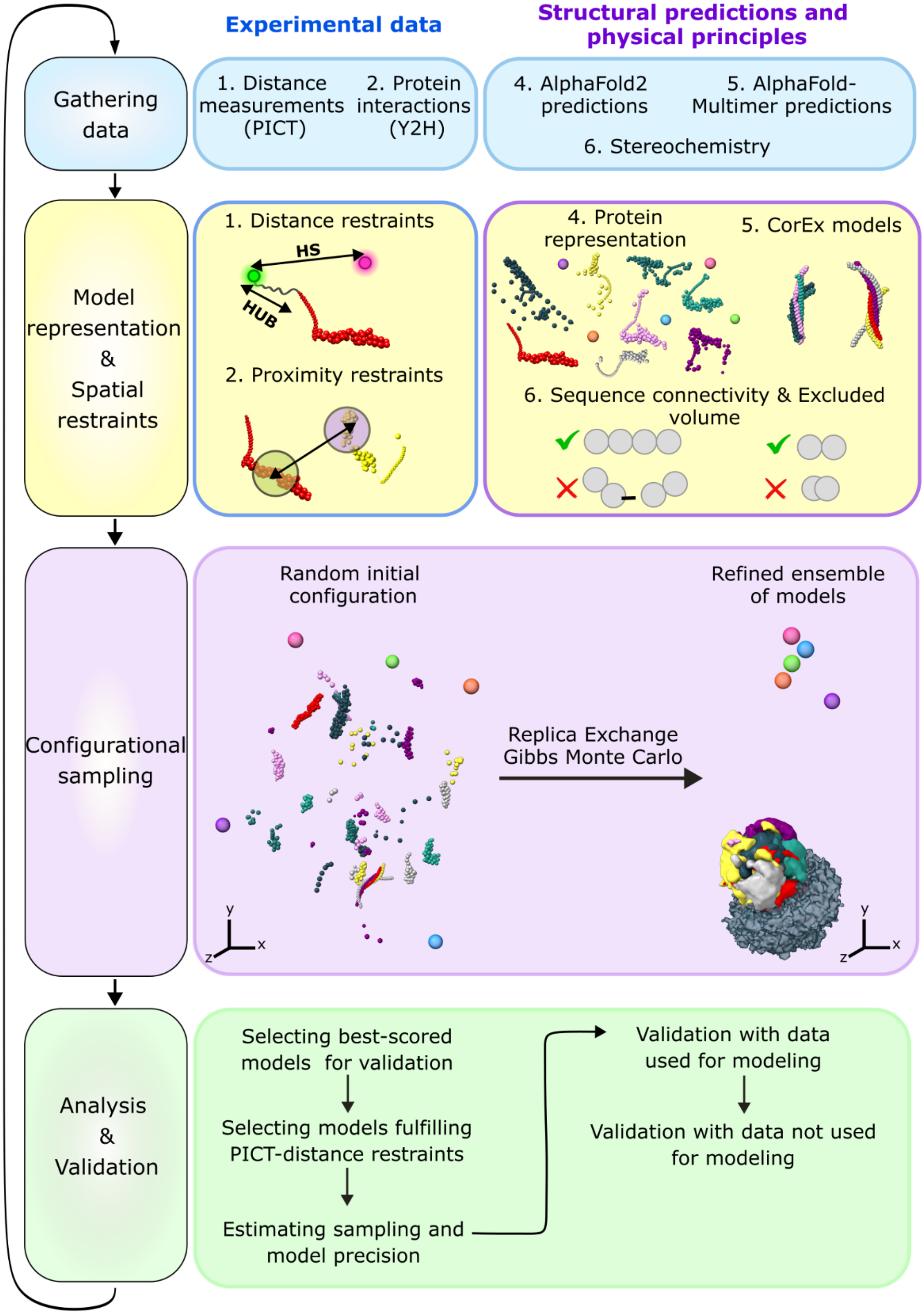

Experimental data
Structural predictions and physical principles
Gathering data
1. Distance measurements (PICT)
2. Protein interactions (Y2H)
4. AlphaFold2 predictions
5. AlphaFold-Multimer predictions
6. Stereochemistry
Model representation & Spatial restraints
1. Distance restraints
HS
HUB
2. Proximity restraints
4. Protein representation
5. CorEx models
6. Sequence connectivity & Excluded volume
Configurational sampling
Random initial configuration
Replica Exchange Gibbs Monte Carlo
Refined ensemble of models
y
x
z
y
x
z
Analysis & Validation
Selecting best-scored models for validation
Selecting models fulfilling PICT-distance restraints
Estimating sampling and model precision
Validation with data used for modeling
Validation with data not used for modeling

### Figure S1-3 | Scheme for integrative modeling.

Stage 1, experimental information used in this study for integrative modeling of the exocyst bound to a secretory vesicle and Sec2, Gyl1, Gyp5, Myo2 and Smy1.

Stage 2, model representation of exocyst subunits (Sec3, deep teal - Sec5, teal - Sec6, greenish teal - Sec8, pink - Sec10, light gray - Sec15, purple - Exo70, red - Exo84, warm yellow) (see Table S3) and average position of Gyl1-mNG (vermillion), Gyp5-mNG (bluish green), Sec2-mNG (steel blue), Myo2-mNG (orange) and Smy1-mNG (reddish purple) represented as beads. The spatial restraints (harmonic simple - HS, harmonic upper bound - HUB) are imposed according to the experimental information gathered in stage 1 (see Table S5 and S7).

Stage 3, configurational sampling of models that satisfy the input information. Replica Exchange Gibbs Monte Carlo starting from a random initial configuration of the system generates the ensemble of best-scoring models (i.e. best ranked models that satisfy the input information used as spatial restraints).

Stage 4, model selection, analysis and validation protocol. The ensemble of best-scoring models from Stage 3 is analysed for sampling exhaustiveness and model precision. Model quality is further validated by assessing the fit of the ensemble to the input restraints and to information not used during modeling.

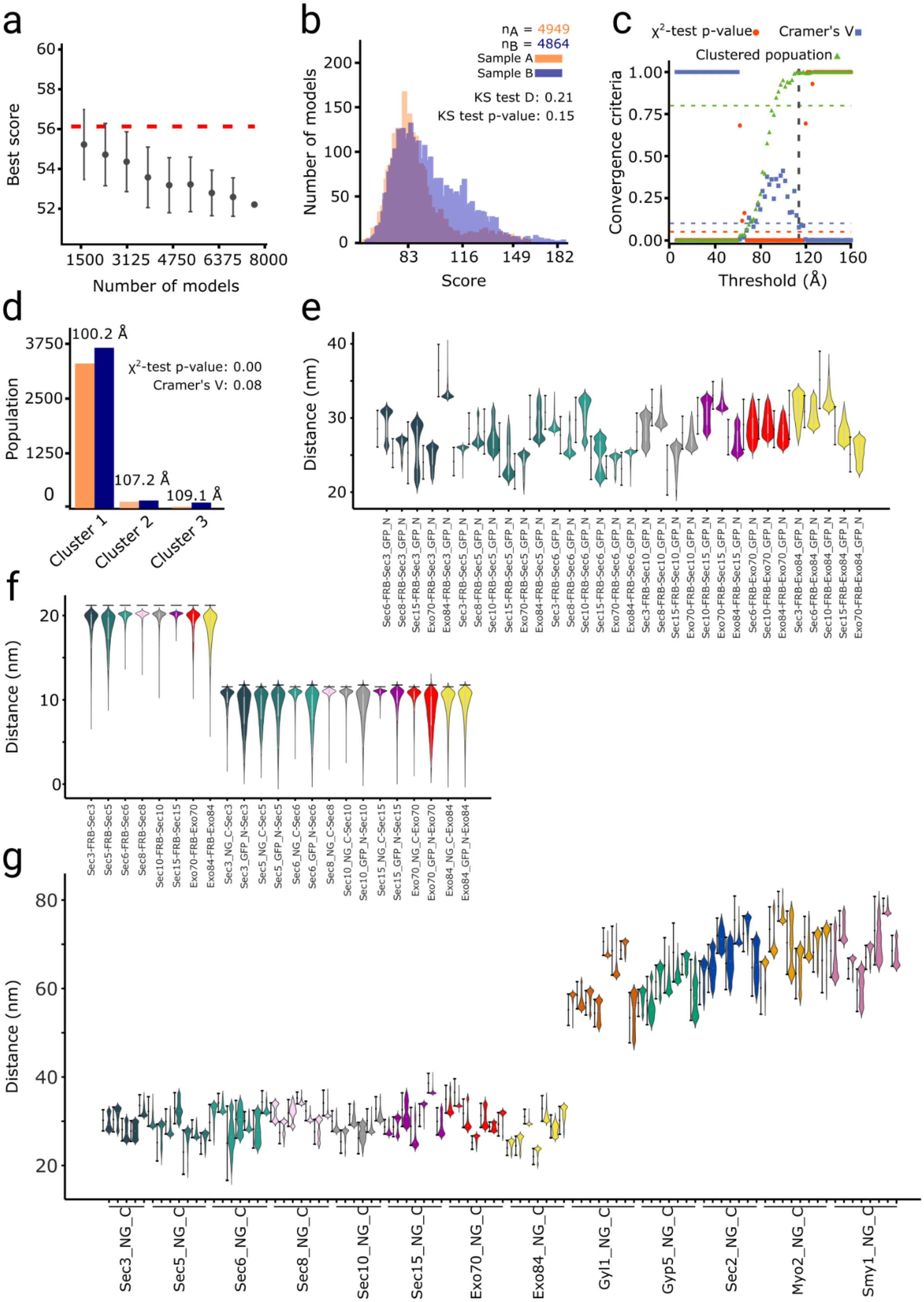

a
Best score
60
58
56
54
52
1500 3125 4750 6375 8000
Number of models
b
$n_A$ = 4949
$n_B$ = 4864
Sample A
Sample B
KS test D: 0.21
KS test p-value: 0.15
Number of models
200
150
100
50
0
83 116 149 182
Score
c
$\chi^2$-test p-value
Cramer's V
Clustered popuation
Convergence criteria
1.00
0.75
0.50
0.25
0.00
0 40 80 120 160
Threshold (Å)
d
Population
3750
2500
1250
0
100.2 Å
107.2 Å
109.1 Å
$\chi^2$-test p-value: 0.00
Cramer's V: 0.08
Cluster 1
Cluster 2
Cluster 3
e
Distance (nm)
40
30
20
Sec6-FRB-Sec3_GFP_N
Sec8-FRB-Sec3_GFP_N
Sec15-FRB-Sec3_GFP_N
Exo70-FRB-Sec3_GFP_N
Exo84-FRB-Sec3_GFP_N
Sec3-FRB-Sec5_GFP_N
Sec8-FRB-Sec5_GFP_N
Sec10-FRB-Sec5_GFP_N
Sec15-FRB-Sec5_GFP_N
Exo70-FRB-Sec5_GFP_N
Exo84-FRB-Sec5_GFP_N
Sec3-FRB-Sec6_GFP_N
Sec8-FRB-Sec6_GFP_N
Sec10-FRB-Sec6_GFP_N
Sec15-FRB-Sec6_GFP_N
Exo70-FRB-Sec6_GFP_N
Exo84-FRB-Sec6_GFP_N
Sec3-FRB-Sec10_GFP_N
Sec8-FRB-Sec10_GFP_N
Sec15-FRB-Sec10_GFP_N
Exo70-FRB-Sec10_GFP_N
Sec10-FRB-Sec15_GFP_N
Exo70-FRB-Sec15_GFP_N
Exo84-FRB-Sec15_GFP_N
Sec6-FRB-Exo70_GFP_N
Sec10-FRB-Exo70_GFP_N
Exo84-FRB-Exo70_GFP_N
Sec3-FRB-Exo84_GFP_N
Sec6-FRB-Exo84_GFP_N
Sec10-FRB-Exo84_GFP_N
Sec15-FRB-Exo84_GFP_N
Exo70-FRB-Exo84_GFP_N
f
Distance (nm)
20
10
0
Sec3-FRB-Sec3
Sec5-FRB-Sec5
Sec6-FRB-Sec6
Sec8-FRB-Sec8
Sec10-FRB-Sec10
Sec15-FRB-Sec15
Exo70-FRB-Exo70
Exo84-FRB-Exo84
Sec3_NG_C-Sec3
Sec3_GFP_N-Sec3
Sec5_NG_C-Sec5
Sec5_GFP_N-Sec5
Sec6_NG_C-Sec6
Sec6_GFP_N-Sec6
Sec8_NG_C-Sec8
Sec10_NG_C-Sec10
Sec10_GFP_N-Sec10
Sec15_NG_C-Sec15
Sec15_GFP_N-Sec15
Exo70_NG_C-Exo70
Exo70_GFP_N-Exo70
Exo84_NG_C-Exo84
Exo84_GFP_N-Exo84
g
Distance (nm)
80
60
40
20
Sec3_NG_C
Sec5_NG_C
Sec6_NG_C
Sec8_NG_C
Sec10_NG_C
Sec15_NG_C
Exo70_NG_C
Exo84_NG_C
Gyl1_NG_C
Gyp5_NG_C
Sec2_NG_C
Myo2_NG_C
Smy1_NG_C

### Figure S1-4 | Validation of the integrative models with data used for modeling.

**(a)** Convergence of the model score. The score reaches a plateau, no longer improving as more models are computed, indicating that sampling has converged. The error bar represents the SD of the best score, estimated by repeating sampling of models 10 times. The red dotted line indicates a lower bound on the total score.

**(b)** Similarity of model score distributions between samples A (orange) and B (blue). The difference in distribution of scores is not significant (KS two-sample test p value $> 0.05$) and the magnitude of the difference is small (the KS two-sample test statistic $D < 0.3$).

**(c)** Criteria for determining the sampling precision (y axis) evaluated as a function of the RMSD clustering threshold (x axis) ($n$ = 9,811 models). The vertical dotted gray line indicates the RMSD clustering threshold at which the three conditions are satisfied (Cramer’s V (0.076) < 0.1 (blue horizontal dotted lines), p-value (0.0) < 0.05 and the population of clustered structures (0.96) > 0.8 (green horizontal dotted lines)), thus defining the sampling precision of 111 Å.

**(d)** Populations of sample A and B models in the clusters are obtained by threshold-based clustering using the RMSD threshold of 111 Å. Cluster precision (i.e., model precision) is shown for each cluster.

**(e)** Fluorophore-to-fluorophore distance distribution between the anchor-mCh and the GFP N-terminally tagged to exocyst subunits. Each violin plot corresponds to the anchor-mCh to GFP-tagged prey distance when the exocyst is anchored at different orientations (bait-FRB). Error bars (black lines) indicate the input distance ± SE used as restraints in the integrative modeling workflow.

**(f)** Violin plots show the fluorophore-to-C-terminal protein distance distributions used to constrain the C-termini of each exocyst subunit.

**(g)** Fluorophore-to-fluorophore distance distribution between the anchor-mCh and the mNG C-terminally tagged to exocyst subunits or Sec2, Gyl1, Gyp5, Myo2 or Smy1. Each violin plot corresponds to the anchor-mCh to mNG-tagged prey distance when the exocyst is anchored at different orientations (bait-FRB). Error bars (black lines) indicate the input distance ± SE used as restraints in the integrative modeling workflow.

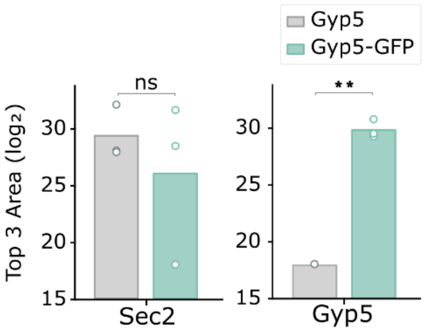


#### Figure S3 | AP-MS analysis of Gyp5-GFP pull-downs.

Top-3 peptide area quantification for the indicated proteins. Bar plots show $log_2$-transformed top-3 peptide area values across three paired biological replicates. Individual points represent biological replicates. Statistical significance was assessed using paired t-tests; ns, not significant. Because Gyp5 was not detected by AP-MS in cell extracts of cells expressing untagged Gyp5. Its fold change was estimated relative to the background detection threshold, set at $log_2 = 18$.

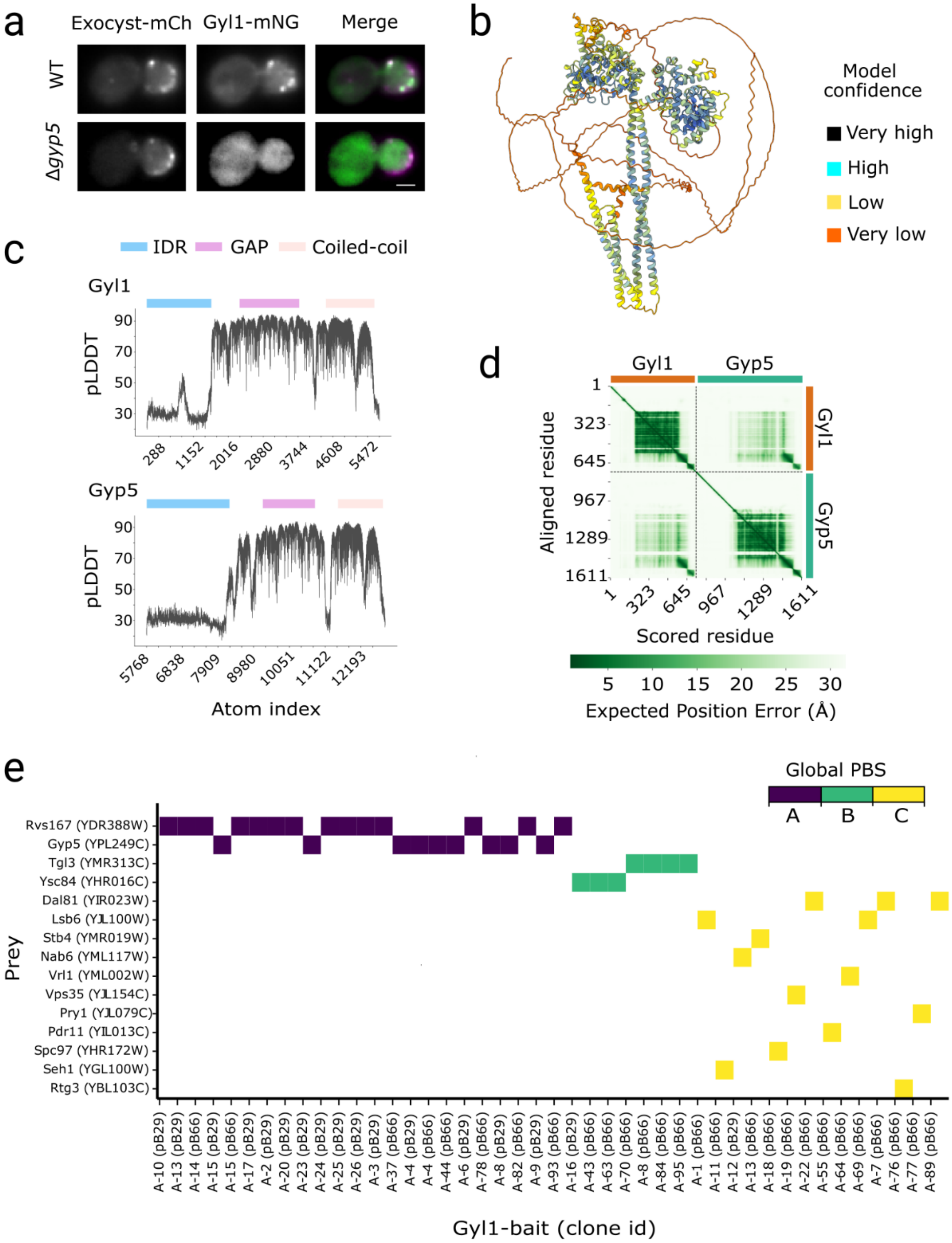

a
Exocyst-mCh
Gyl1-mNG
Merge
WT
Δgyp5
b
Model confidence
Very high
High
Low
Very low
c
IDR
GAP
Coiled-coil
Gyl1
pLDDT
90
70
50
30
288
1152
2016
2880
3744
4608
5472
Gyp5
pLDDT
90
70
50
30
5768
6838
7909
8980
10051
11122
12193
Atom index
d
Gyl1
Gyp5
Gyl1
Gyp5
Aligned residue
1
323
645
967
1289
1611
1
323
645
967
1289
1611
Scored residue
5
10
15
20
25
30
Expected Position Error (Å)
e
Global PBS
A
B
C
Prey
Rvs167 (YDR388W)
Gyp5 (YPL249C)
Tgl3 (YMR313C)
Ysc84 (YHR016C)
Dal81 (YIR023W)
Lsb6 (YJL100W)
Stb4 (YMR019W)
Nab6 (YML117W)
Vrl1 (YML002W)
Vps35 (YJL154C)
Pry1 (YJL079C)
Pdr11 (YIL013C)
Spc97 (YHR172W)
Seh1 (YGL100W)
Rtg3 (YBL103C)
A-10 (pB29)
A-13 (pB29)
A-14 (pB66)
A-15 (pB29)
A-15 (pB66)
A-17 (pB29)
A-2 (pB29)
A-20 (pB29)
A-23 (pB29)
A-24 (pB29)
A-25 (pB29)
A-26 (pB29)
A-3 (pB29)
A-37 (pB66)
A-4 (pB29)
A-4 (pB66)
A-44 (pB66)
A-6 (pB29)
A-78 (pB66)
A-8 (pB29)
A-82 (pB66)
A-9 (pB29)
A-93 (pB66)
A-16 (pB29)
A-43 (pB66)
A-63 (pB66)
A-70 (pB66)
A-8 (pB66)
A-84 (pB66)
A-95 (pB66)
A-1 (pB66)
A-11 (pB66)
A-12 (pB29)
A-13 (pB66)
A-18 (pB66)
A-19 (pB66)
A-22 (pB66)
A-55 (pB66)
A-64 (pB66)
A-69 (pB66)
A-7 (pB66)
A-76 (pB66)
A-77 (pB66)
A-89 (pB66)
Gyl1-bait (clone id)

### Figure S4 | Gyl1 and Gyp5 form a heterodimer and are mutually dependent for localization to exocytic events.

**(a)** Representative images showing exocyst-mCh (left) and Gyl1-mNG (centre) localization in WT and *Δgyp5* cells. Merged images (right) show exocyst-mCh in magenta and Gyl1-mNG in green. Scale bar, 1 µm.

**(b)** AF3 model of the Gyl1/Gyp5 heterodimer coloured by pLDDT (orange, 0-50; yellow, 50-70; cyan, 70-90; and blue, 90-100).

**(c)** Per-atom pLDDT profiles for Gyl1 (top) and Gyp5 (bottom), showing high confidence across the C-terminal helical/coil regions (see Methods for AF3 settings).

**(d)** Predicted Aligned Error (PAE) matrix for the same model (dark green, low expected error/high confidence in relative placement; light green, higher error/lower confidence). Vertical/horizontal dashed lines mark chain boundaries (side bars: Gyl1, vermilion; Gyp5, green).

**(e)** Y2H screen using Gyl1(1-720) as bait against a *S. cerevisiae* genomic library. Prey hits are ranked by the Predicted Biological Score (PBS; A, very high confidence - B, high confidence - C, moderate confidence). Coloured squares indicate PBS category per clone ID.

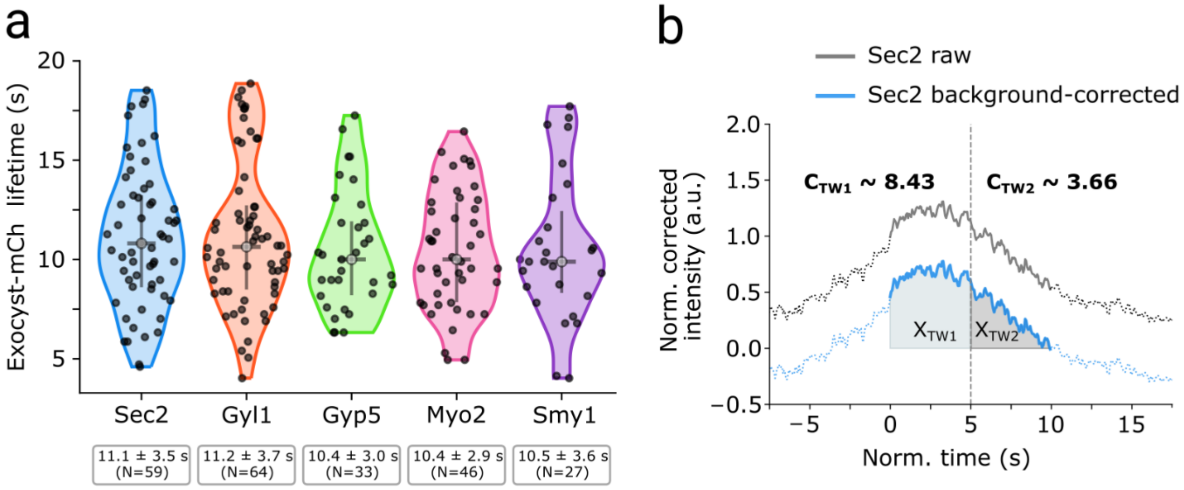


### Figure S5 | Clustering and stoichiometry in exocytic events.

**(a)** Distribution of exocyst-mCh cluster lifetimes for the tracks analysed with indicated mNG fusion dataset. Each point represents an exocyst-mCh clustering event associated with the indicated mNG fusion dataset. Violin plots show the distribution of exocyst-mCh cluster lifetimes, the horizontal bar indicates the median, and the vertical bar corresponds to the interquartile range (25th-75th percentiles). Values below each violin indicate mean ± SD and the number of analysed tracks.

**(b)** Illustration how the time-resolved copy number were estimated. Representative average intensity profiles (raw and background corrected) for Sec2-mNG puncta. The grey-dashed vertical line defines two time-windows (TW) with areas XW1 and XW2.

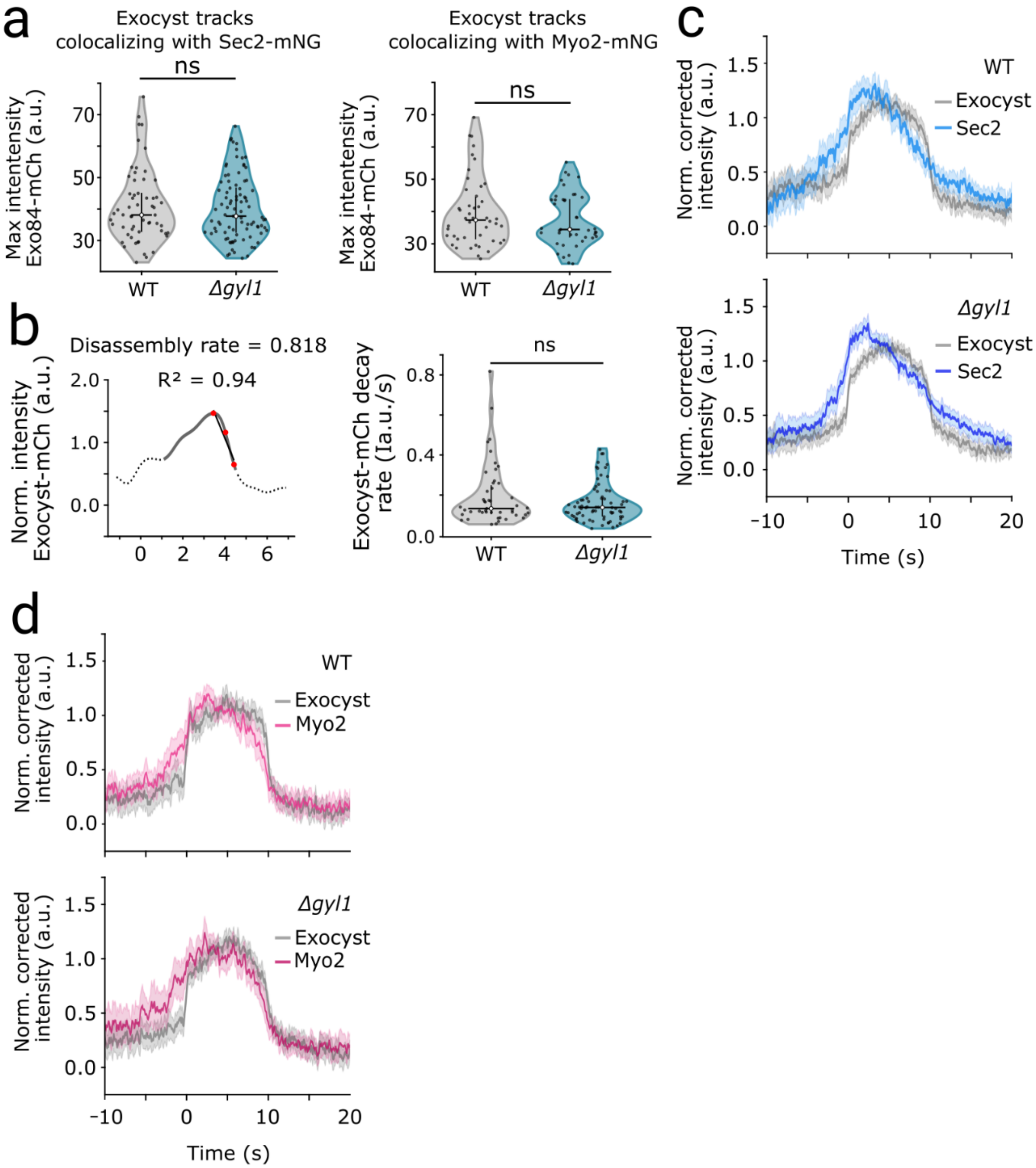


a
Exocyst tracks colocalizing with Sec2-mNG
ns
Max intentensity Exo84-mCh (a.u.)
70
50
30
WT
Δgyl1
Exocyst tracks colocalizing with Myo2-mNG
ns
Max intentensity Exo84-mCh (a.u.)
70
50
30
WT
Δgyl1
b
Disassembly rate = 0.818
$R^2$ = 0.94
Norm. intensity Exocyst-mCh (a.u.)
2.0
1.0
0.0
0 2 4 6
ns
Exocyst-mCh decay rate (Ia.u./s)
0.8
0.4
0.0
WT
Δgyl1
c
WT
Exocyst
Sec2
Norm. corrected intensity (a.u.)
1.5
1.0
0.5
0.0
Δgyl1
Exocyst
Sec2
Norm. corrected intensity (a.u.)
1.5
1.0
0.5
0.0
−10 0 10 20
Time (s)
d
WT
Exocyst
Myo2
Norm. corrected intensity (a.u.)
1.5
1.0
0.5
0.0
Δgyl1
Exocyst
Myo2
Norm. corrected intensity (a.u.)
1.5
1.0
0.5
0.0
−10 0 10 20
Time (s)

### Figure S6-1 | Loss of Gyl1/Gyp5 heterodimer does not alter overall Sec2 and Myo2 dynamics.

**(a)** Maximum fluorescence intensity of Exo84-mCh clusters belonging to exocyst tracks that colocalize with Sec2-mNG (left; WT, $n = 59$; *Δgyl1*, $n = 89$) or Myo2-mNG (right; WT, $n = 46$; *Δgyl1*, $n = 43$). Violin plots show the distribution of maximum Exo84-mCh fluorescence intensity for individual tracks. Dots represent individual tracks, and central bars indicate the median ± interquartile range. Statistical significance was assessed using a two-sided Mann–Whitney U test; ns, not significant.

**(b)** Analysis of the disassembly rate of exocyst-mCh clusters. Representative example of the disassembly rate calculation (left). The decay phase of each normalized intensity profile (grey line) was fitted with a linear regression (black line), whose absolute slope was used as the disassembly rate. Red points indicate the region used for fitting, and $R^2$ values indicate goodness of fit. Distribution of exocyst-mCh clusters disassembly rates in WT and *Δgyl1* cells (right). Violin plots show individual track values, and central bars indicating mean ± SD. Statistical significance was assessed using a Mann–Whitney U test; ns, not significant; *$p < 0.05$.

**(c)** Average intensity profiles of colocalizing exocyst-mCh and Sec2-mNG clusters in WT and *Δgyl1* cells. Profiles were aligned to the initial clustering of Sec2-mNG at $t = 0$ s. Solid lines represent the mean normalized, corrected fluorescence intensity, and shaded regions indicate 95% confidence intervals.

**(d)** Average intensity profiles of colocalizing exocyst-mCh and Myo2-mNG clusters in WT and *Δgyl1* cells. Profiles were aligned to the initial clustering of Myo2-mNG at $t = 0$ s. Solid lines represent the mean normalized, corrected fluorescence intensity, and shaded regions indicate 95% confidence intervals.

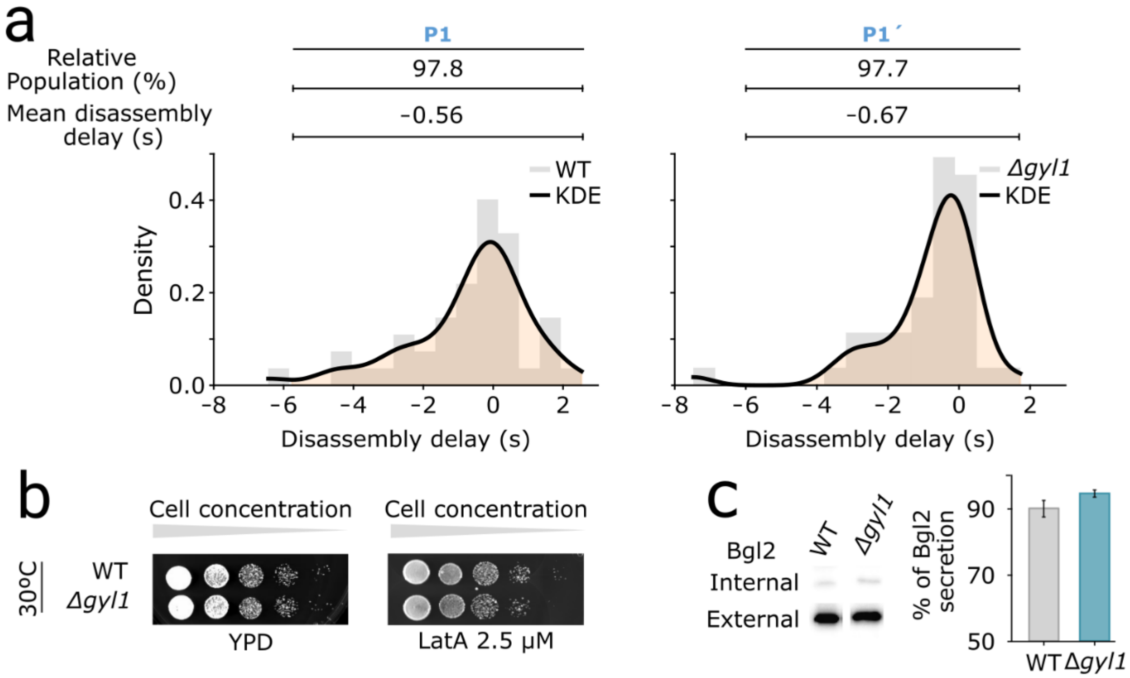


#### Figure S6-2 | Gyl1/Gyp5 heterodimer in Myo2 single event dynamics and in exocytosis performance.

**(a)** Kernel density estimation (KDE)-based subpopulation analysis of Myo2-mNG disassembly delay relative to exocyst-mCh in WT and *Δgyl1* cells. Disassembly delay was defined as the difference between Myo2-mNG and exocyst-mCh disassembly times; negative values indicate Myo2-mNG departure before exocyst-mCh, whereas positive values indicate departure after exocyst-mCh. Local minima in the KDE curves were used to define subpopulations. In both WT and *Δgyl1* cells, one major population, P1, and a minor early-disassembly tail, were identified. Colored shaded regions indicate the corresponding subpopulations. The relative population size (%) and mean disassembly delay for each group are indicated above each plot.

**(b)** Growth assay of WT and *Δgyl1* cells under optimal conditions and upon actin perturbation. Serial dilutions of WT and *Δgyl1* cells were spotted on YPD plates supplemented or not with 2.5 µM LatA and incubated at the indicated temperature for 1 day (YPD) and 3 days (YPD + LatA).

**(c)** Bgl2 secretion assay in WT and *Δgyl1* cells. Representative western blot showing internal and external Bgl2 pools, together with quantification of the percentage of Bgl2 secretion. Bars indicate mean ± SD of three biological replicates.

### Supplementary tables

#### Table S1. Candidate proteins used in the exocyst recruitment screen.

List of yeast proteins tested for rapamycin-dependent cotranslocation with the exocyst in the recruitment assay. Proteins were selected through database mining and manual curation based on literature in constitutive exocytosis, including exocyst subunits, SNARE machinery, Rab-GTPases regulators and effectors, polarity regulators, and vesicle transport factors. Standard gene names, UniProt accessions, human homologs, and brief functional annotations are indicated.

| Standard name | Uniprot Code | Human homologues | Brief description |
|---|---|---|---|
| SEC3 | P33332 | EXOC1 | Aids in plasma membrane binding, SNARE assembly.<br>Exocyst component. |
| SEC5 | P89102 | EXOC2 | Exocyst component. |
| SEC6 | P32844 | EXOC3 | Aids in SNARE assembly. Exocyst component. |
| SEC8 | P32855 | EXOC4 | Exocyst component. |
| SEC10 | Q06245 | EXOC5 | Exocyst component. |
| SEC15 | P22224 | EXOC6, EXOC6B | Directs the exocyst to secretory vesicles. Exocyst component. |
| EXO70 | P19658 | EXOC7 | Aids in initial plasma membrane binding. Exocyst component. |
| EXO84 | P38261 | EXOC8 | Aids in SNARE assembly. Exocyst component. |
| SNC2 | P33328 | VAMP1, VAMP2, VAMP3, VAMP4 | Paralog of Snc1. |
| SNC1 | P31109 | VAMP1, VAMP2, VAMP3, VAMP4 | Secretory vesicle resident v-SNARE protein. |
| SSO2 | P39926 | STX1A, STX1B, STX2, STX3, STX4, STX11, STX19 | Paralog of Sso1. |
| SSO1 | P32867 | STX1A, STX1B, STX2, STX3, STX4, STX11, STX19 | Plasma membrane resident t-SNARE protein. |
| SEC9 | P40357 | SNAP23, SNAP25 | Cytosolic SNARE protein. |
| SEC1 | P30619 | STXBP1, STXBP2, STXBP3 | SM Family protein essential for secretory vesicle fusion with the plasma membrane. |
| MSO1 | P53604 | - | Small fungal Sec1 accessory which is thought to aid in SNARE assembly. Reported Sec4 effector. |

| | | | |
|---|---|---|---|
| SEC18 | P18759 | NSF | AAA ATPase and SNARE disassembly chaperone. |
| SEC17 | P32602 | α-SNAP | SNARE-complex adaptor for Sec18 (NSF) during the disassembly of postfusion cis-SNARE complexes; stimulates the ATPase activity of Sec18p. |
| SEC2 | P17065 | RAB3IL1, RAB3IP | GEF (Guanine-nucleotide Exchange Factor) for Sec4. |
| SEC4 | P07560 | RAB8A, RAB8B, RAB10, RAB13 | The secretory vesicle Rab protein which recruits effectors critical to exocytosis. |
| RHO3 | Q00245 | RND1, RND2, RND3, RHOD, RHOF | Polarity regulating Rho-GTPase. Helps “activate” the exocyst through Exo70. |
| RHO1 | P06780 | RHOA, RHOB, RHOC | Polarity regulating Rho-GTPase. Helps “activate” the exocyst through Sec3. |
| RHO4 | Q00246 | RND1, RND2, RND3, RHOD, RHOF | Non-essential polarity-regulating Rho-GTPase; close relative of Rho3. Functions in cell polarity and bud growth, and (with Rho3) in regulation of secretion/exocytosis. Target of the GAP Rgd1/Rgd3. |
| CDC42 | P19073 | CDC42 | Polarity regulating Rho-GTPase. Helps “activate” the exocyst through Sec3 and Exo70. |
| CDC24 | P11433 | PLEKHG4B, KALRN | GEF of CDC42. |
| SRO7 | Q12038 | STXBP5, STXBP5L, LLGL2 | Lgl/Tomosyn homolog and effectors of Sec4. Aids in vesicle tethering and Sec9 regulation. |
| SRO77 | P38163 | STXBP5, STXBP5L, LLGL1, LLGL2 | Paralog of Sro7. |
| MYO2 | P19524 | MYO5A, MYO5C | Class V Myosin motor protein responsible for transporting secretory vesicles (among other cargo) to the growing bud. Effector of Ypt31 and Sec4. |
| BOI2 | P39969 | - | Yeast-specific protein. Paralog of Boi1. |
| BOI1 | P38041 | - | Yeast-specific protein. Have been shown to interact with Rho proteins and their regulators (GEFs) at the plasma membrane, as well as formins (the actin assembly machinery). |
| BEM2 | P39960 | - | GAP activity specific for both Rho1p and Cdc42p. |
| BEM1 | P29366 | SH3PXD2B, NCF4 | Involved in establishing cell polarity and morphogenesis. |
| GYL1 | Q04322 | RABGAP1, RABGAP1L, EVI5, EVI5L | Paralog of Gyp5. Putative GAP of Sec4, interacts with Gyp5 and stimulates its GAP activity towards Ypt1 and Sec4. |
| GYP5 | Q12344 | RABGAP1, RABGAP1L, EVI5, EVI5L | GAP of Sec4 and Ypt1. |
| KIN1 | P13185 | SIK1, SIK2, SIK3, NUAK1, NUAK2 | S/T kinase |
| KIN2 | P13186 | SIK1, SIK2, SIK3, NUAK1, NUAK2 | S/T kinase |

| | | | |
|---|---|---|---|
| SMY1 | P32364 | KIF5A, KIF5B, KIF5C | Kinesin-like myosin passenger-protein; interacts with Myo2p and enhances its interaction with Sec4p during transport of secretory vesicles; controls actin cable structure and dynamics |
| RGD3 | P39930 | - | GTPase activating protein (GAP) for Rho3p, involved in cell polarity. |

### Table S2. Complete list of strains used in this study.

List of *Saccharomyces cerevisiae* strains used in this study, including strain identifiers and relevant genotypes. For each strain, the table specifies the endogenous tags, deletions, truncations, and background features required for the corresponding assays.

| Strain | Genotype | Source / reference |
|---|---|---|
| OGY1151 | *MATa*, *his3*Δ1 *leu2*Δ0 *ura3*Δ0 *LYS2*+, *tor1*-1, *can1*Δ::*STE2*pr-*Leu2*, *lyp1*Δ::, *EXO84*-3×mCherry::natNT2, *GYL1*-mNeonGreen::kanMX4 | This study |
| OGY1152 | *MATa*, *his3*Δ1 *leu2*Δ0 *ura3*Δ0 *LYS2*+, *tor1*-1, *can1*Δ::*STE2*pr-*Leu2*, *lyp1*Δ::, *EXO84*-3×mCherry::natNT2, *GYP5*-mNeonGreen::kanMX4 | This study |
| OGY1635 | *MATα*, *his3*Δ1 *leu2*Δ0 *ura3*Δ0 *LYS2*+, *can1*Δ::*STE2*pr-*Leu2*, *lyp1*Δ::, *leu2*Δ0::*GAL1*pr-I-SceI::HIS3MX6, *EXO84*-3×mCherry::natNT2, mNeonGreen-*MSB4*::kanMX4 | This study |
| OGY1646 | *MATα*, *his3*Δ1 *leu2*Δ0 *ura3*Δ0 *LYS2*+, *can1*Δ::*STE2*pr-*Leu2*, *lyp1*Δ::, *leu2*Δ0::*GAL1*pr-I-SceI::HIS3MX6, *EXO84*-3×mCherry::natNT2, mNeonGreen-*MSB3*::kanMX4 | This study |
| OGY1154 | *MATa*, *his3*Δ1 *leu2*Δ0 *ura3*Δ0 *LYS2*+, *tor1*-1, *can1*Δ::*STE2*pr-*Leu2*, *lyp1*Δ::, *EXO84*-3×mCherry::natNT2, *SEC2*-mNeonGreen::kanMX4 | This study |
| OGY1538 | *MATa*, *his3*Δ200, *leu2*-3,112, *ura3*-52, *lys2*-801, *tor1*-1, *fpr1*Δ::, *CSE4*-mNeonGreen::kanMX4 | This study |
| OGY1155 | *MATa*, *his3*Δ1 *leu2*Δ0 *ura3*Δ0 *LYS2*+, *tor1*-1, *can1*Δ::*STE2*pr-*Leu2*, *lyp1*Δ::, *EXO84*-3×mCherry::natNT2, *MYO2*-mNeonGreen::kanMX4 | This study |
| OGY1610 | *MATa*, *his3*Δ1 *leu2*Δ0 *ura3*Δ0 *LYS2*+, *tor1*-1, *can1*Δ::*STE2*pr-*Leu2*, *lyp1*Δ::, *EXO84*-3×mCherry::natNT2, *gyl1*Δ::*URA3*, *MYO2*-mNeonGreen::kanMX4 | This study |
| OGY1157 | *MATa*, *his3*Δ1 *leu2*Δ0 *ura3*Δ0 *LYS2*+, *tor1*-1, *can1*Δ::*STE2*pr-*Leu2*, *lyp1*Δ::, *EXO84*-3×mCherry::natNT2, *SMY1*-mNeonGreen::kanMX4 | This study |
| OGY1662 | *MATa*, *his3*Δ1 *leu2*Δ0 *met15*Δ0 *ura3*Δ0, *GYP5*-GFP::HIS3MX6, *gyl1*Δ::*URA3* | This study |
| GFP-10 H6 | *MATa*, *his3*Δ1 *leu2*Δ0 *met15*Δ0 *ura3*Δ0, *GYP1*-GFP::HIS3MX6 | GFP collection [1] |
| GFP-4 H8 | *MATa*, *his3*Δ1 *leu2*Δ0 *met15*Δ0 *ura3*Δ0, *GYP2*-GFP::HIS3MX6 | GFP collection [1] |
| GFP-10 B8 | *MATa*, *his3*Δ1 *leu2*Δ0 *met15*Δ0 *ura3*Δ0, *MSB3*-GFP::HIS3MX6 | GFP collection [1] |
| GFP-15 A5 | *MATa*, *his3*Δ1 *leu2*Δ0 *met15*Δ0 *ura3*Δ0, *MSB4*-GFP::HIS3MX6 | GFP collection [1] |
| GFP-5 H4 | *MATa*, *his3*Δ1 *leu2*Δ0 *met15*Δ0 *ura3*Δ0, *GYP5*-GFP::HIS3MX6 | GFP collection [1] |
| GFP-16 E12 | *MATa*, *his3*Δ1 *leu2*Δ0 *met15*Δ0 *ura3*Δ0, *GYP6*-GFP::HIS3MX6 | GFP collection [1] |

| | | |
|---|---|---|
| GFP-7 E10 | *MATa*, *his3*Δ1 *leu2*Δ0 *met15*Δ0 *ura3*Δ0, *GYP7*-GFP::HIS3MX6 | GFP collection [1] |
| GFP-15 H2 | *MATa*, *his3*Δ1 *leu2*Δ0 *met15*Δ0 *ura3*Δ0, *GYP8*-GFP::HIS3MX6 | GFP collection [1] |
| GFP-8 B4 | *MATa*, *his3*Δ1 *leu2*Δ0 *met15*Δ0 *ura3*Δ0, *GYL1*-GFP::HIS3MX6 | GFP collection [1] |
| OGY1608 | *MATa*, *his3*Δ1 *leu2*Δ0 *ura3*Δ0, *tor1*-1 *LYS2*+, *can1*Δ::*STE2*pr-*Leu2*, *lyp1*Δ::, *EXO84*-3×mCherry::natNT2, *gyl1*Δ::*URA3*, *GYP5*-mNeonGreen::kanMX4 | This study |
| OGY1609 | *MATa*, *his3*Δ1 *leu2*Δ0 *ura3*Δ0, *tor1*-1 *LYS2*+, *can1*Δ::*STE2*pr-*Leu2*, *lyp1*Δ::, *EXO84*-3×mCherry::natNT2, *gyl1*Δ::*URA3*, *SEC2*-mNeonGreen::kanMX4 | This study |
| OGY1796 | *MATα*, *his3*Δ1 *leu2*Δ0 *ura3*Δ0, *tor1*-1, *LYS2*+, *can1*Δ::*STE2*pr-*Leu2*, *lyp1*Δ::, *EXO84*-3×mCherry::natNT2, *gyl1*(1738-2163Δ)::*URA3*, *GYP5*-mNeonGreen::kanMX4 | This study |
| SGA1301_B1 | *MATa*, *can1*Δ::*STE2*pr-*LEU2*, *lyp1*Δ::, *his3*Δ1, *leu2*Δ0, *ura3*Δ0, *LYS2*+, *tor1*-1, *fpr1*Δ::kl*URA3*, *SLA2*-mCh-FKBP::natNT2, *SEC3*-FRB::hphNT1, *SEC5*-mNG::kanMX4 | This study |
| SGA1301_C1 | *MATa*, *can1*Δ::*STE2*pr-*LEU2*, *lyp1*Δ::, *his3*Δ1, *leu2*Δ0, *ura3*Δ0, *LYS2*+, *tor1*-1, *fpr1*Δ::kl*URA3*, *SLA2*-mCh-FKBP::natNT2, *SEC3*-FRB::hphNT1, *SEC6*-mNG::kanMX4 | This study |
| SGA1301_F1 | *MATa*, *can1*Δ::*STE2*pr-*LEU2*, *lyp1*Δ::, *his3*Δ1, *leu2*Δ0, *ura3*Δ0, *LYS2*+, *tor1*-1, *fpr1*Δ::kl*URA3*, *SLA2*-mCh-FKBP::natNT2, *SEC3*-FRB::hphNT1, *SEC15*-mNG::kanMX4 | This study |
| SGA1301_G1 | *MATa*, *can1*Δ::*STE2*pr-*LEU2*, *lyp1*Δ::, *his3*Δ1, *leu2*Δ0, *ura3*Δ0, *LYS2*+, *tor1*-1, *fpr1*Δ::kl*URA3*, *SLA2*-mCh-FKBP::natNT2, *SEC3*-FRB::hphNT1, *EXO70*-mNG::kanMX4 | This study |
| SGA1301_H1 | *MATa*, *can1*Δ::*STE2*pr-*LEU2*, *lyp1*Δ::, *his3*Δ1, *leu2*Δ0, *ura3*Δ0, *LYS2*+, *tor1*-1, *fpr1*Δ::kl*URA3*, *SLA2*-mCh-FKBP::natNT2, *SEC3*-FRB::hphNT1, *EXO84*-mNG::kanMX4 | This study |
| SGA1301_A2 | *MATa*, *can1*Δ::*STE2*pr-*LEU2*, *lyp1*Δ::, *his3*Δ1, *leu2*Δ0, *ura3*Δ0, *LYS2*+, *tor1*-1, *fpr1*Δ::kl*URA3*, *SLA2*-mCh-FKBP::natNT2, *SEC5*-FRB::hphNT1, *SEC3*-mNG::kanMX4 | This study |
| SGA1301_C2 | *MATa*, *can1*Δ::*STE2*pr-*LEU2*, *lyp1*Δ::, *his3*Δ1, *leu2*Δ0, *ura3*Δ0, *LYS2*+, *tor1*-1, *fpr1*Δ::kl*URA3*, *SLA2*-mCh-FKBP::natNT2, *SEC5*-FRB::hphNT1, *SEC6*-mNG::kanMX4 | This study |
| SGA1301_D2 | *MATa*, *can1*Δ::*STE2*pr-*LEU2*, *lyp1*Δ::, *his3*Δ1, *leu2*Δ0, *ura3*Δ0, *LYS2*+, *tor1*-1, *fpr1*Δ::kl*URA3*, *SLA2*-mCh-FKBP::natNT2, *SEC5*-FRB::hphNT1, *SEC8*-mNG::kanMX4 | This study |
| SGA1301_E2 | *MATa*, *can1*Δ::*STE2*pr-*LEU2*, *lyp1*Δ::, *his3*Δ1, *leu2*Δ0, *ura3*Δ0, *LYS2*+, *tor1*-1, *fpr1*Δ::kl*URA3*, *SLA2*-mCh-FKBP::natNT2, *SEC5*-FRB::hphNT1, *SEC10*-mNG::kanMX4 | This study |
| SGA1301_F2 | *MATa*, *can1*Δ::*STE2*pr-*LEU2*, *lyp1*Δ::, *his3*Δ1, *leu2*Δ0, *ura3*Δ0, *LYS2*+, *tor1*-1, *fpr1*Δ::kl*URA3*, *SLA2*-mCh-FKBP::natNT2, *SEC5*-FRB::hphNT1, *SEC15*-mNG::kanMX4 | This study |
| SGA1301_G2 | *MATa*, *can1*Δ::*STE2*pr-*LEU2*, *lyp1*Δ::, *his3*Δ1, *leu2*Δ0, *ura3*Δ0, *LYS2*+, *tor1*-1, *fpr1*Δ::kl*URA3*, *SLA2*-mCh-FKBP::natNT2, *SEC5*-FRB::hphNT1, *EXO70*-mNG::kanMX4 | This study |
| SGA1301_H2 | *MATa*, *can1*Δ::*STE2*pr-*LEU2*, *lyp1*Δ::, *his3*Δ1, *leu2*Δ0, *ura3*Δ0, *LYS2*+, *tor1*-1, *fpr1*Δ::kl*URA3*, *SLA2*-mCh-FKBP::natNT2, *SEC5*-FRB::hphNT1, *EXO84*-mNG::kanMX4 | This study |

| | | |
|---|---|---|
| SGA1301_A3 | *MATa*, *can1*Δ::*STE2*pr-*LEU2*, *lyp1*Δ::, *his3*Δ1, *leu2*Δ0, *ura3*Δ0, *LYS2*+, *tor1*-1, *fpr1*Δ::kl*URA3*, *SLA2*-mCh-FKBP::natNT2, *SEC6*-FRB::hphNT1, *SEC3*-mNG::kanMX4 | This study |
| SGA1301_B3 | *MATa*, *can1*Δ::*STE2*pr-*LEU2*, *lyp1*Δ::, *his3*Δ1, *leu2*Δ0, *ura3*Δ0, *LYS2*+, *tor1*-1, *fpr1*Δ::kl*URA3*, *SLA2*-mCh-FKBP::natNT2, *SEC6*-FRB::hphNT1, *SEC5*-mNG::kanMX4 | This study |
| SGA1301_D3 | *MATa*, *can1*Δ::*STE2*pr-*LEU2*, *lyp1*Δ::, *his3*Δ1, *leu2*Δ0, *ura3*Δ0, *LYS2*+, *tor1*-1, *fpr1*Δ::kl*URA3*, *SLA2*-mCh-FKBP::natNT2, *SEC6*-FRB::hphNT1, *SEC8*-mNG::kanMX4 | This study |
| SGA1301_E3 | *MATa*, *can1*Δ::*STE2*pr-*LEU2*, *lyp1*Δ::, *his3*Δ1, *leu2*Δ0, *ura3*Δ0, *LYS2*+, *tor1*-1, *fpr1*Δ::kl*URA3*, *SLA2*-mCh-FKBP::natNT2, *SEC6*-FRB::hphNT1, *SEC10*-mNG::kanMX4 | This study |
| SGA1301_F3 | *MATa*, *can1*Δ::*STE2*pr-*LEU2*, *lyp1*Δ::, *his3*Δ1, *leu2*Δ0, *ura3*Δ0, *LYS2*+, *tor1*-1, *fpr1*Δ::kl*URA3*, *SLA2*-mCh-FKBP::natNT2, *SEC6*-FRB::hphNT1, *SEC15*-mNG::kanMX4 | This study |
| SGA1301_G3 | *MATa*, *can1*Δ::*STE2*pr-*LEU2*, *lyp1*Δ::, *his3*Δ1, *leu2*Δ0, *ura3*Δ0, *LYS2*+, *tor1*-1, *fpr1*Δ::kl*URA3*, *SLA2*-mCh-FKBP::natNT2, *SEC6*-FRB::hphNT1, *EXO70*-mNG::kanMX4 | This study |
| SGA1301_H3 | *MATa*, *can1*Δ::*STE2*pr-*LEU2*, *lyp1*Δ::, *his3*Δ1, *leu2*Δ0, *ura3*Δ0, *LYS2*+, *tor1*-1, *fpr1*Δ::kl*URA3*, *SLA2*-mCh-FKBP::natNT2, *SEC6*-FRB::hphNT1, *EXO84*-mNG::kanMX4 | This study |
| SGA1301_A4 | *MATa*, *can1*Δ::*STE2*pr-*LEU2*, *lyp1*Δ::, *his3*Δ1, *leu2*Δ0, *ura3*Δ0, *LYS2*+, *tor1*-1, *fpr1*Δ::kl*URA3*, *SLA2*-mCh-FKBP::natNT2, *SEC8*-FRB::hphNT1, *SEC3*-mNG::kanMX4 | This study |
| SGA1301_B4 | *MATa*, *can1*Δ::*STE2*pr-*LEU2*, *lyp1*Δ::, *his3*Δ1, *leu2*Δ0, *ura3*Δ0, *LYS2*+, *tor1*-1, *fpr1*Δ::kl*URA3*, *SLA2*-mCh-FKBP::natNT2, *SEC8*-FRB::hphNT1, *SEC5*-mNG::kanMX4 | This study |
| SGA1301_C4 | *MATa*, *can1*Δ::*STE2*pr-*LEU2*, *lyp1*Δ::, *his3*Δ1, *leu2*Δ0, *ura3*Δ0, *LYS2*+, *tor1*-1, *fpr1*Δ::kl*URA3*, *SLA2*-mCh-FKBP::natNT2, *SEC8*-FRB::hphNT1, *SEC6*-mNG::kanMX4 | This study |
| SGA1301_E4 | *MATa*, *can1*Δ::*STE2*pr-*LEU2*, *lyp1*Δ::, *his3*Δ1, *leu2*Δ0, *ura3*Δ0, *LYS2*+, *tor1*-1, *fpr1*Δ::kl*URA3*, *SLA2*-mCh-FKBP::natNT2, *SEC8*-FRB::hphNT1, *SEC10*-mNG::kanMX4 | This study |
| SGA1301_F4 | *MATa*, *can1*Δ::*STE2*pr-*LEU2*, *lyp1*Δ::, *his3*Δ1, *leu2*Δ0, *ura3*Δ0, *LYS2*+, *tor1*-1, *fpr1*Δ::kl*URA3*, *SLA2*-mCh-FKBP::natNT2, *SEC8*-FRB::hphNT1, *SEC15*-mNG::kanMX4 | This study |
| SGA1301_G4 | *MATa*, *can1*Δ::*STE2*pr-*LEU2*, *lyp1*Δ::, *his3*Δ1, *leu2*Δ0, *ura3*Δ0, *LYS2*+, *tor1*-1, *fpr1*Δ::kl*URA3*, *SLA2*-mCh-FKBP::natNT2, *SEC8*-FRB::hphNT1, *EXO70*-mNG::kanMX4 | This study |
| SGA1301_H4 | *MATa*, *can1*Δ::*STE2*pr-*LEU2*, *lyp1*Δ::, *his3*Δ1, *leu2*Δ0, *ura3*Δ0, *LYS2*+, *tor1*-1, *fpr1*Δ::kl*URA3*, *SLA2*-mCh-FKBP::natNT2, *SEC8*-FRB::hphNT1, *EXO84*-mNG::kanMX4 | This study |
| SGA1301_A5 | *MATa*, *can1*Δ::*STE2*pr-*LEU2*, *lyp1*Δ::, *his3*Δ1, *leu2*Δ0, *ura3*Δ0, *LYS2*+, *tor1*-1, *fpr1*Δ::kl*URA3*, *SLA2*-mCh-FKBP::natNT2, *SEC10*-FRB::hphNT1, *SEC3*-mNG::kanMX4 | This study |
| SGA1301_B5 | *MATa*, *can1*Δ::*STE2*pr-*LEU2*, *lyp1*Δ::, *his3*Δ1, *leu2*Δ0, *ura3*Δ0, *LYS2*+, *tor1*-1, *fpr1*Δ::kl*URA3*, *SLA2*-mCh-FKBP::natNT2, *SEC10*-FRB::hphNT1, *SEC5*-mNG::kanMX4 | This study |
| SGA1301_C5 | *MATa*, *can1*Δ::*STE2*pr-*LEU2*, *lyp1*Δ::, *his3*Δ1, *leu2*Δ0, *ura3*Δ0, *LYS2*+, *tor1*-1, *fpr1*Δ::kl*URA3*, *SLA2*-mCh-FKBP::natNT2, *SEC10*-FRB::hphNT1, *SEC6*-mNG::kanMX4 | This study |

| | | |
|---|---|---|
| SGA1301_D5 | *MATa*, *can1*Δ::*STE2*pr-*LEU2*, *lyp1*Δ::, *his3*Δ1, *leu2*Δ0, *ura3*Δ0, *LYS2*+, *tor1*-1, *fpr1*Δ::kl*URA3*, *SLA2*-mCh-FKBP::natNT2, *SEC10*-FRB::hphNT1, *SEC8*-mNG::kanMX4 | This study |
| SGA1301_F5 | *MATa*, *can1*Δ::*STE2*pr-*LEU2*, *lyp1*Δ::, *his3*Δ1, *leu2*Δ0, *ura3*Δ0, *LYS2*+, *tor1*-1, *fpr1*Δ::kl*URA3*, *SLA2*-mCh-FKBP::natNT2, *SEC10*-FRB::hphNT1, *SEC15*-mNG::kanMX4 | This study |
| SGA1301_G5 | *MATa*, *can1*Δ::*STE2*pr-*LEU2*, *lyp1*Δ::, *his3*Δ1, *leu2*Δ0, *ura3*Δ0, *LYS2*+, *tor1*-1, *fpr1*Δ::kl*URA3*, *SLA2*-mCh-FKBP::natNT2, *SEC10*-FRB::hphNT1, *EXO70*-mNG::kanMX4 | This study |
| SGA1301_H5 | *MATa*, *can1*Δ::*STE2*pr-*LEU2*, *lyp1*Δ::, *his3*Δ1, *leu2*Δ0, *ura3*Δ0, *LYS2*+, *tor1*-1, *fpr1*Δ::kl*URA3*, *SLA2*-mCh-FKBP::natNT2, *SEC10*-FRB::hphNT1, *EXO84*-mNG::kanMX4 | This study |
| SGA1301_A6 | *MATa*, *can1*Δ::*STE2*pr-*LEU2*, *lyp1*Δ::, *his3*Δ1, *leu2*Δ0, *ura3*Δ0, *LYS2*+, *tor1*-1, *fpr1*Δ::kl*URA3*, *SLA2*-mCh-FKBP::natNT2, *SEC15*-FRB::hphNT1, *SEC3*-mNG::kanMX4 | This study |
| SGA1301_B6 | *MATa*, *can1*Δ::*STE2*pr-*LEU2*, *lyp1*Δ::, *his3*Δ1, *leu2*Δ0, *ura3*Δ0, *LYS2*+, *tor1*-1, *fpr1*Δ::kl*URA3*, *SLA2*-mCh-FKBP::natNT2, *SEC15*-FRB::hphNT1, *SEC5*-mNG::kanMX4 | This study |
| SGA1301_C6 | *MATa*, *can1*Δ::*STE2*pr-*LEU2*, *lyp1*Δ::, *his3*Δ1, *leu2*Δ0, *ura3*Δ0, *LYS2*+, *tor1*-1, *fpr1*Δ::kl*URA3*, *SLA2*-mCh-FKBP::natNT2, *SEC15*-FRB::hphNT1, *SEC6*-mNG::kanMX4 | This study |
| SGA1301_D6 | *MATa*, *can1*Δ::*STE2*pr-*LEU2*, *lyp1*Δ::, *his3*Δ1, *leu2*Δ0, *ura3*Δ0, *LYS2*+, *tor1*-1, *fpr1*Δ::kl*URA3*, *SLA2*-mCh-FKBP::natNT2, *SEC15*-FRB::hphNT1, *SEC8*-mNG::kanMX4 | This study |
| SGA1301_E6 | *MATa*, *can1*Δ::*STE2*pr-*LEU2*, *lyp1*Δ::, *his3*Δ1, *leu2*Δ0, *ura3*Δ0, *LYS2*+, *tor1*-1, *fpr1*Δ::kl*URA3*, *SLA2*-mCh-FKBP::natNT2, *SEC15*-FRB::hphNT1, *SEC10*-mNG::kanMX4 | This study |
| SGA1301_G6 | *MATa*, *can1*Δ::*STE2*pr-*LEU2*, *lyp1*Δ::, *his3*Δ1, *leu2*Δ0, *ura3*Δ0, *LYS2*+, *tor1*-1, *fpr1*Δ::kl*URA3*, *SLA2*-mCh-FKBP::natNT2, *SEC15*-FRB::hphNT1, *EXO70*-mNG::kanMX4 | This study |
| SGA1301_H6 | *MATa*, *can1*Δ::*STE2*pr-*LEU2*, *lyp1*Δ::, *his3*Δ1, *leu2*Δ0, *ura3*Δ0, *LYS2*+, *tor1*-1, *fpr1*Δ::kl*URA3*, *SLA2*-mCh-FKBP::natNT2, *SEC15*-FRB::hphNT1, *EXO84*-mNG::kanMX4 | This study |
| SGA1301_A7 | *MATa*, *can1*Δ::*STE2*pr-*LEU2*, *lyp1*Δ::, *his3*Δ1, *leu2*Δ0, *ura3*Δ0, *LYS2*+, *tor1*-1, *fpr1*Δ::kl*URA3*, *SLA2*-mCh-FKBP::natNT2, *EXO70*-FRB::hphNT1, *SEC3*-mNG::kanMX4 | This study |
| SGA1301_B7 | *MATa*, *can1*Δ::*STE2*pr-*LEU2*, *lyp1*Δ::, *his3*Δ1, *leu2*Δ0, *ura3*Δ0, *LYS2*+, *tor1*-1, *fpr1*Δ::kl*URA3*, *SLA2*-mCh-FKBP::natNT2, *EXO70*-FRB::hphNT1, *SEC5*-mNG::kanMX4 | This study |
| SGA1301_C7 | *MATa*, *can1*Δ::*STE2*pr-*LEU2*, *lyp1*Δ::, *his3*Δ1, *leu2*Δ0, *ura3*Δ0, *LYS2*+, *tor1*-1, *fpr1*Δ::kl*URA3*, *SLA2*-mCh-FKBP::natNT2, *EXO70*-FRB::hphNT1, *SEC6*-mNG::kanMX4 | This study |
| SGA1301_D7 | *MATa*, *can1*Δ::*STE2*pr-*LEU2*, *lyp1*Δ::, *his3*Δ1, *leu2*Δ0, *ura3*Δ0, *LYS2*+, *tor1*-1, *fpr1*Δ::kl*URA3*, *SLA2*-mCh-FKBP::natNT2, *EXO70*-FRB::hphNT1, *SEC8*-mNG::kanMX4 | This study |
| SGA1301_E7 | *MATa*, *can1*Δ::*STE2*pr-*LEU2*, *lyp1*Δ::, *his3*Δ1, *leu2*Δ0, *ura3*Δ0, *LYS2*+, *tor1*-1, *fpr1*Δ::kl*URA3*, *SLA2*-mCh-FKBP::natNT2, *EXO70*-FRB::hphNT1, *SEC10*-mNG::kanMX4 | This study |
| SGA1301_F7 | *MATa*, *can1*Δ::*STE2*pr-*LEU2*, *lyp1*Δ::, *his3*Δ1, *leu2*Δ0, *ura3*Δ0, *LYS2*+, *tor1*-1, *fpr1*Δ::kl*URA3*, *SLA2*-mCh-FKBP::natNT2, *EXO70*-FRB::hphNT1, *SEC15*-mNG::kanMX4 | This study |

| | | |
|---|---|---|
| SGA1301_H7 | *MATa*, *can1*Δ::*STE2*pr-*LEU2*, *lyp1*Δ::, *his3*Δ1, *leu2*Δ0, *ura3*Δ0, *LYS2*+, *tor1*-1, *fpr1*Δ::kl*URA3*, *SLA2*-mCh-FKBP::natNT2, *EXO70*-FRB::hphNT1, *EXO84*-mNG::kanMX4 | This study |
| SGA1301_A8 | *MATa*, *can1*Δ::*STE2*pr-*LEU2*, *lyp1*Δ::, *his3*Δ1, *leu2*Δ0, *ura3*Δ0, *LYS2*+, *tor1*-1, *fpr1*Δ::kl*URA3*, *SLA2*-mCh-FKBP::natNT2, *EXO84*-FRB::hphNT1, *SEC3*-mNG::kanMX4 | This study |
| SGA1301_B8 | *MATa*, *can1*Δ::*STE2*pr-*LEU2*, *lyp1*Δ::, *his3*Δ1, *leu2*Δ0, *ura3*Δ0, *LYS2*+, *tor1*-1, *fpr1*Δ::kl*URA3*, *SLA2*-mCh-FKBP::natNT2, *EXO84*-FRB::hphNT1, *SEC5*-mNG::kanMX4 | This study |
| SGA1301_C8 | *MATa*, *can1*Δ::*STE2*pr-*LEU2*, *lyp1*Δ::, *his3*Δ1, *leu2*Δ0, *ura3*Δ0, *LYS2*+, *tor1*-1, *fpr1*Δ::kl*URA3*, *SLA2*-mCh-FKBP::natNT2, *EXO84*-FRB::hphNT1, *SEC6*-mNG::kanMX4 | This study |
| SGA1301_D8 | *MATa*, *can1*Δ::*STE2*pr-*LEU2*, *lyp1*Δ::, *his3*Δ1, *leu2*Δ0, *ura3*Δ0, *LYS2*+, *tor1*-1, *fpr1*Δ::kl*URA3*, *SLA2*-mCh-FKBP::natNT2, *EXO84*-FRB::hphNT1, *SEC8*-mNG::kanMX4 | This study |
| SGA1301_E8 | *MATa*, *can1*Δ::*STE2*pr-*LEU2*, *lyp1*Δ::, *his3*Δ1, *leu2*Δ0, *ura3*Δ0, *LYS2*+, *tor1*-1, *fpr1*Δ::kl*URA3*, *SLA2*-mCh-FKBP::natNT2, *EXO84*-FRB::hphNT1, *SEC10*-mNG::kanMX4 | This study |
| SGA1301_F8 | *MATa*, *can1*Δ::*STE2*pr-*LEU2*, *lyp1*Δ::, *his3*Δ1, *leu2*Δ0, *ura3*Δ0, *LYS2*+, *tor1*-1, *fpr1*Δ::kl*URA3*, *SLA2*-mCh-FKBP::natNT2, *EXO84*-FRB::hphNT1, *SEC15*-mNG::kanMX4 | This study |
| SGA1301_G8 | *MATa*, *can1*Δ::*STE2*pr-*LEU2*, *lyp1*Δ::, *his3*Δ1, *leu2*Δ0, *ura3*Δ0, *LYS2*+, *tor1*-1, *fpr1*Δ::kl*URA3*, *SLA2*-mCh-FKBP::natNT2, *EXO84*-FRB::hphNT1, *EXO70*-mNG::kanMX4 | This study |
| SGA1301_A12 | *MATa*, *can1*Δ::*STE2*pr-*LEU2*, *lyp1*Δ::, *his3*Δ1, *leu2*Δ0, *ura3*Δ0, *LYS2*+, *tor1*-1, *fpr1*Δ::kl*URA3*, *SLA2*-mCh-FKBP::natNT2, *SEC3*-FRB::hphNT1, *GYL1*-mNG::kanMX4 | This study |
| SGA1301_B12 | *MATa*, *can1*Δ::*STE2*pr-*LEU2*, *lyp1*Δ::, *his3*Δ1, *leu2*Δ0, *ura3*Δ0, *LYS2*+, *tor1*-1, *fpr1*Δ::kl*URA3*, *SLA2*-mCh-FKBP::natNT2, *SEC5*-FRB::hphNT1, *GYL1*-mNG::kanMX4 | This study |
| SGA1301_C12 | *MATa*, *can1*Δ::*STE2*pr-*LEU2*, *lyp1*Δ::, *his3*Δ1, *leu2*Δ0, *ura3*Δ0, *LYS2*+, *tor1*-1, *fpr1*Δ::kl*URA3*, *SLA2*-mCh-FKBP::natNT2, *SEC6*-FRB::hphNT1, *GYL1*-mNG::kanMX4 | This study |
| SGA1301_D12 | *MATa*, *can1*Δ::*STE2*pr-*LEU2*, *lyp1*Δ::, *his3*Δ1, *leu2*Δ0, *ura3*Δ0, *LYS2*+, *tor1*-1, *fpr1*Δ::kl*URA3*, *SLA2*-mCh-FKBP::natNT2, *SEC8*-FRB::hphNT1, *GYL1*-mNG::kanMX4 | This study |
| SGA1301_E12 | *MATa*, *can1*Δ::*STE2*pr-*LEU2*, *lyp1*Δ::, *his3*Δ1, *leu2*Δ0, *ura3*Δ0, *LYS2*+, *tor1*-1, *fpr1*Δ::kl*URA3*, *SLA2*-mCh-FKBP::natNT2, *SEC10*-FRB::hphNT1, *GYL1*-mNG::kanMX4 | This study |
| SGA1301_F12 | *MATa*, *can1*Δ::*STE2*pr-*LEU2*, *lyp1*Δ::, *his3*Δ1, *leu2*Δ0, *ura3*Δ0, *LYS2*+, *tor1*-1, *fpr1*Δ::kl*URA3*, *SLA2*-mCh-FKBP::natNT2, *SEC15*-FRB::hphNT1, *GYL1*-mNG::kanMX4 | This study |
| SGA1301_G12 | *MATa*, *can1*Δ::*STE2*pr-*LEU2*, *lyp1*Δ::, *his3*Δ1, *leu2*Δ0, *ura3*Δ0, *LYS2*+, *tor1*-1, *fpr1*Δ::kl*URA3*, *SLA2*-mCh-FKBP::natNT2, *EXO70*-FRB::hphNT1, *GYL1*-mNG::kanMX4 | This study |
| SGA1301_H12 | *MATa*, *can1*Δ::*STE2*pr-*LEU2*, *lyp1*Δ::, *his3*Δ1, *leu2*Δ0, *ura3*Δ0, *LYS2*+, *tor1*-1, *fpr1*Δ::kl*URA3*, *SLA2*-mCh-FKBP::natNT2, *EXO84*-FRB::hphNT1, *GYL1*-mNG::kanMX4 | This study |
| SGA1302_A1 | *MATa*, *can1*Δ::*STE2*pr-*LEU2*, *lyp1*Δ::, *his3*Δ1, *leu2*Δ0, *ura3*Δ0, *LYS2*+, *tor1*-1, *fpr1*Δ::kl*URA3*, *SLA2*-mCh-FKBP::natNT2, *SEC3*-FRB::hphNT1, *GYP5*-mNG::kanMX4 | This study |

| | | |
|---|---|---|
| SGA1302_B1 | *MATa*, *can1*Δ::*STE2*pr-*LEU2*, *lyp1*Δ::, *his3*Δ1, *leu2*Δ0, *ura3*Δ0, *LYS2*+, *tor1*-1, *fpr1*Δ::kl*URA3*, *SLA2*-mCh-FKBP::natNT2, *SEC5*-FRB::hphNT1, *GYP5*-mNG::kanMX4 | This study |
| SGA1302_C1 | *MATa*, *can1*Δ::*STE2*pr-*LEU2*, *lyp1*Δ::, *his3*Δ1, *leu2*Δ0, *ura3*Δ0, *LYS2*+, *tor1*-1, *fpr1*Δ::kl*URA3*, *SLA2*-mCh-FKBP::natNT2, *SEC6*-FRB::hphNT1, *GYP5*-mNG::kanMX4 | This study |
| SGA1302_D1 | *MATa*, *can1*Δ::*STE2*pr-*LEU2*, *lyp1*Δ::, *his3*Δ1, *leu2*Δ0, *ura3*Δ0, *LYS2*+, *tor1*-1, *fpr1*Δ::kl*URA3*, *SLA2*-mCh-FKBP::natNT2, *SEC8*-FRB::hphNT1, *GYP5*-mNG::kanMX4 | This study |
| SGA1302_E1 | *MATa*, *can1*Δ::*STE2*pr-*LEU2*, *lyp1*Δ::, *his3*Δ1, *leu2*Δ0, *ura3*Δ0, *LYS2*+, *tor1*-1, *fpr1*Δ::kl*URA3*, *SLA2*-mCh-FKBP::natNT2, *SEC10*-FRB::hphNT1, *GYP5*-mNG::kanMX4 | This study |
| SGA1302_F1 | *MATa*, *can1*Δ::*STE2*pr-*LEU2*, *lyp1*Δ::, *his3*Δ1, *leu2*Δ0, *ura3*Δ0, *LYS2*+, *tor1*-1, *fpr1*Δ::kl*URA3*, *SLA2*-mCh-FKBP::natNT2, *SEC15*-FRB::hphNT1, *GYP5*-mNG::kanMX4 | This study |
| SGA1302_G1 | *MATa*, *can1*Δ::*STE2*pr-*LEU2*, *lyp1*Δ::, *his3*Δ1, *leu2*Δ0, *ura3*Δ0, *LYS2*+, *tor1*-1, *fpr1*Δ::kl*URA3*, *SLA2*-mCh-FKBP::natNT2, *EXO70*-FRB::hphNT1, *GYP5*-mNG::kanMX4 | This study |
| SGA1302_H1 | *MATa*, *can1*Δ::*STE2*pr-*LEU2*, *lyp1*Δ::, *his3*Δ1, *leu2*Δ0, *ura3*Δ0, *LYS2*+, *tor1*-1, *fpr1*Δ::kl*URA3*, *SLA2*-mCh-FKBP::natNT2, *EXO84*-FRB::hphNT1, *GYP5*-mNG::kanMX4 | This study |
| SGA1302_A2 | *MATa*, *can1*Δ::*STE2*pr-*LEU2*, *lyp1*Δ::, *his3*Δ1, *leu2*Δ0, *ura3*Δ0, *LYS2*+, *tor1*-1, *fpr1*Δ::kl*URA3*, *SLA2*-mCh-FKBP::natNT2, *SEC3*-FRB::hphNT1, *MSO1*-mNG::kanMX4 | This study |
| SGA1302_B2 | *MATa*, *can1*Δ::*STE2*pr-*LEU2*, *lyp1*Δ::, *his3*Δ1, *leu2*Δ0, *ura3*Δ0, *LYS2*+, *tor1*-1, *fpr1*Δ::kl*URA3*, *SLA2*-mCh-FKBP::natNT2, *SEC5*-FRB::hphNT1, *MSO1*-mNG::kanMX4 | This study |
| SGA1302_C2 | *MATa*, *can1*Δ::*STE2*pr-*LEU2*, *lyp1*Δ::, *his3*Δ1, *leu2*Δ0, *ura3*Δ0, *LYS2*+, *tor1*-1, *fpr1*Δ::kl*URA3*, *SLA2*-mCh-FKBP::natNT2, *SEC6*-FRB::hphNT1, *MSO1*-mNG::kanMX4 | This study |
| SGA1302_D2 | *MATa*, *can1*Δ::*STE2*pr-*LEU2*, *lyp1*Δ::, *his3*Δ1, *leu2*Δ0, *ura3*Δ0, *LYS2*+, *tor1*-1, *fpr1*Δ::kl*URA3*, *SLA2*-mCh-FKBP::natNT2, *SEC8*-FRB::hphNT1, *MSO1*-mNG::kanMX4 | This study |
| SGA1302_E2 | *MATa*, *can1*Δ::*STE2*pr-*LEU2*, *lyp1*Δ::, *his3*Δ1, *leu2*Δ0, *ura3*Δ0, *LYS2*+, *tor1*-1, *fpr1*Δ::kl*URA3*, *SLA2*-mCh-FKBP::natNT2, *SEC10*-FRB::hphNT1, *MSO1*-mNG::kanMX4 | This study |
| SGA1302_F2 | *MATa*, *can1*Δ::*STE2*pr-*LEU2*, *lyp1*Δ::, *his3*Δ1, *leu2*Δ0, *ura3*Δ0, *LYS2*+, *tor1*-1, *fpr1*Δ::kl*URA3*, *SLA2*-mCh-FKBP::natNT2, *SEC15*-FRB::hphNT1, *MSO1*-mNG::kanMX4 | This study |
| SGA1302_G2 | *MATa*, *can1*Δ::*STE2*pr-*LEU2*, *lyp1*Δ::, *his3*Δ1, *leu2*Δ0, *ura3*Δ0, *LYS2*+, *tor1*-1, *fpr1*Δ::kl*URA3*, *SLA2*-mCh-FKBP::natNT2, *EXO70*-FRB::hphNT1, *MSO1*-mNG::kanMX4 | This study |
| SGA1302_H2 | *MATa*, *can1*Δ::*STE2*pr-*LEU2*, *lyp1*Δ::, *his3*Δ1, *leu2*Δ0, *ura3*Δ0, *LYS2*+, *tor1*-1, *fpr1*Δ::kl*URA3*, *SLA2*-mCh-FKBP::natNT2, *EXO84*-FRB::hphNT1, *MSO1*-mNG::kanMX4 | This study |
| SGA1302_A3 | *MATa*, *can1*Δ::*STE2*pr-*LEU2*, *lyp1*Δ::, *his3*Δ1, *leu2*Δ0, *ura3*Δ0, *LYS2*+, *tor1*-1, *fpr1*Δ::kl*URA3*, *SLA2*-mCh-FKBP::natNT2, *SEC3*-FRB::hphNT1, *SEC2*-mNG::kanMX4 | This study |
| SGA1302_B3 | *MATa*, *can1*Δ::*STE2*pr-*LEU2*, *lyp1*Δ::, *his3*Δ1, *leu2*Δ0, *ura3*Δ0, *LYS2*+, *tor1*-1, *fpr1*Δ::kl*URA3*, *SLA2*-mCh-FKBP::natNT2, *SEC5*-FRB::hphNT1, *SEC2*-mNG::kanMX4 | This study |

| | | |
|---|---|---|
| SGA1302_C3 | *MATa*, *can1*Δ::*STE2*pr-*LEU2*, *lyp1*Δ::, *his3*Δ1, *leu2*Δ0, *ura3*Δ0, *LYS2*+, *tor1*-1, *fpr1*Δ::kl*URA3*, *SLA2*-mCh-FKBP::natNT2, *SEC6*-FRB::hphNT1, *SEC2*-mNG::kanMX4 | This study |
| SGA1302_D3 | *MATa*, *can1*Δ::*STE2*pr-*LEU2*, *lyp1*Δ::, *his3*Δ1, *leu2*Δ0, *ura3*Δ0, *LYS2*+, *tor1*-1, *fpr1*Δ::kl*URA3*, *SLA2*-mCh-FKBP::natNT2, *SEC8*-FRB::hphNT1, *SEC2*-mNG::kanMX4 | This study |
| SGA1302_F3 | *MATa*, *can1*Δ::*STE2*pr-*LEU2*, *lyp1*Δ::, *his3*Δ1, *leu2*Δ0, *ura3*Δ0, *LYS2*+, *tor1*-1, *fpr1*Δ::kl*URA3*, *SLA2*-mCh-FKBP::natNT2, *SEC15*-FRB::hphNT1, *SEC2*-mNG::kanMX4 | This study |
| SGA1302_G3 | *MATa*, *can1*Δ::*STE2*pr-*LEU2*, *lyp1*Δ::, *his3*Δ1, *leu2*Δ0, *ura3*Δ0, *LYS2*+, *tor1*-1, *fpr1*Δ::kl*URA3*, *SLA2*-mCh-FKBP::natNT2, *EXO70*-FRB::hphNT1, *SEC2*-mNG::kanMX4 | This study |
| SGA1302_H3 | *MATa*, *can1*Δ::*STE2*pr-*LEU2*, *lyp1*Δ::, *his3*Δ1, *leu2*Δ0, *ura3*Δ0, *LYS2*+, *tor1*-1, *fpr1*Δ::kl*URA3*, *SLA2*-mCh-FKBP::natNT2, *EXO84*-FRB::hphNT1, *SEC2*-mNG::kanMX4 | This study |
| SGA1302_A4 | *MATa*, *can1*Δ::*STE2*pr-*LEU2*, *lyp1*Δ::, *his3*Δ1, *leu2*Δ0, *ura3*Δ0, *LYS2*+, *tor1*-1, *fpr1*Δ::kl*URA3*, *SLA2*-mCh-FKBP::natNT2, *SEC3*-FRB::hphNT1, *MYO2*-mNG::kanMX4 | This study |
| SGA1302_B4 | *MATa*, *can1*Δ::*STE2*pr-*LEU2*, *lyp1*Δ::, *his3*Δ1, *leu2*Δ0, *ura3*Δ0, *LYS2*+, *tor1*-1, *fpr1*Δ::kl*URA3*, *SLA2*-mCh-FKBP::natNT2, *SEC5*-FRB::hphNT1, *MYO2*-mNG::kanMX4 | This study |
| SGA1302_C4 | *MATa*, *can1*Δ::*STE2*pr-*LEU2*, *lyp1*Δ::, *his3*Δ1, *leu2*Δ0, *ura3*Δ0, *LYS2*+, *tor1*-1, *fpr1*Δ::kl*URA3*, *SLA2*-mCh-FKBP::natNT2, *SEC6*-FRB::hphNT1, *MYO2*-mNG::kanMX4 | This study |
| SGA1302_D4 | *MATa*, *can1*Δ::*STE2*pr-*LEU2*, *lyp1*Δ::, *his3*Δ1, *leu2*Δ0, *ura3*Δ0, *LYS2*+, *tor1*-1, *fpr1*Δ::kl*URA3*, *SLA2*-mCh-FKBP::natNT2, *SEC8*-FRB::hphNT1, *MYO2*-mNG::kanMX4 | This study |
| SGA1302_E4 | *MATa*, *can1*Δ::*STE2*pr-*LEU2*, *lyp1*Δ::, *his3*Δ1, *leu2*Δ0, *ura3*Δ0, *LYS2*+, *tor1*-1, *fpr1*Δ::kl*URA3*, *SLA2*-mCh-FKBP::natNT2, *SEC10*-FRB::hphNT1, *MYO2*-mNG::kanMX4 | This study |
| SGA1302_F4 | *MATa*, *can1*Δ::*STE2*pr-*LEU2*, *lyp1*Δ::, *his3*Δ1, *leu2*Δ0, *ura3*Δ0, *LYS2*+, *tor1*-1, *fpr1*Δ::kl*URA3*, *SLA2*-mCh-FKBP::natNT2, *SEC15*-FRB::hphNT1, *MYO2*-mNG::kanMX4 | This study |
| SGA1302_G4 | *MATa*, *can1*Δ::*STE2*pr-*LEU2*, *lyp1*Δ::, *his3*Δ1, *leu2*Δ0, *ura3*Δ0, *LYS2*+, *tor1*-1, *fpr1*Δ::kl*URA3*, *SLA2*-mCh-FKBP::natNT2, *EXO70*-FRB::hphNT1, *MYO2*-mNG::kanMX4 | This study |
| SGA1302_H4 | *MATa*, *can1*Δ::*STE2*pr-*LEU2*, *lyp1*Δ::, *his3*Δ1, *leu2*Δ0, *ura3*Δ0, *LYS2*+, *tor1*-1, *fpr1*Δ::kl*URA3*, *SLA2*-mCh-FKBP::natNT2, *EXO84*-FRB::hphNT1, *MYO2*-mNG::kanMX4 | This study |
| SGA1302_A6 | *MATa*, *can1*Δ::*STE2*pr-*LEU2*, *lyp1*Δ::, *his3*Δ1, *leu2*Δ0, *ura3*Δ0, *LYS2*+, *tor1*-1, *fpr1*Δ::kl*URA3*, *SLA2*-mCh-FKBP::natNT2, *SEC3*-FRB::hphNT1, *SMY1*-mNG::kanMX4 | This study |
| SGA1302_B6 | *MATa*, *can1*Δ::*STE2*pr-*LEU2*, *lyp1*Δ::, *his3*Δ1, *leu2*Δ0, *ura3*Δ0, *LYS2*+, *tor1*-1, *fpr1*Δ::kl*URA3*, *SLA2*-mCh-FKBP::natNT2, *SEC5*-FRB::hphNT1, *SMY1*-mNG::kanMX4 | This study |
| SGA1302_C6 | *MATa*, *can1*Δ::*STE2*pr-*LEU2*, *lyp1*Δ::, *his3*Δ1, *leu2*Δ0, *ura3*Δ0, *LYS2*+, *tor1*-1, *fpr1*Δ::kl*URA3*, *SLA2*-mCh-FKBP::natNT2, *SEC6*-FRB::hphNT1, *SMY1*-mNG::kanMX4 | This study |
| SGA1302_D6 | *MATa*, *can1*Δ::*STE2*pr-*LEU2*, *lyp1*Δ::, *his3*Δ1, *leu2*Δ0, *ura3*Δ0, *LYS2*+, *tor1*-1, *fpr1*Δ::kl*URA3*, *SLA2*-mCh-FKBP::natNT2, *SEC8*-FRB::hphNT1, *SMY1*-mNG::kanMX4 | This study |

| | | |
|---|---|---|
| SGA1302_E6 | *MATa*, *can1*Δ::*STE2*pr-*LEU2*, *lyp1*Δ::, *his3*Δ1, *leu2*Δ0, *ura3*Δ0, *LYS2*+, *tor1*-1, *fpr1*Δ::kl*URA3*, *SLA2*-mCh-FKBP::natNT2, *SEC10*-FRB::hphNT1, *SMY1*-mNG::kanMX4 | This study |
| SGA1302_F6 | *MATa*, *can1*Δ::*STE2*pr-*LEU2*, *lyp1*Δ::, *his3*Δ1, *leu2*Δ0, *ura3*Δ0, *LYS2*+, *tor1*-1, *fpr1*Δ::kl*URA3*, *SLA2*-mCh-FKBP::natNT2, *SEC15*-FRB::hphNT1, *SMY1*-mNG::kanMX4 | This study |
| SGA1302_G6 | *MATa*, *can1*Δ::*STE2*pr-*LEU2*, *lyp1*Δ::, *his3*Δ1, *leu2*Δ0, *ura3*Δ0, *LYS2*+, *tor1*-1, *fpr1*Δ::kl*URA3*, *SLA2*-mCh-FKBP::natNT2, *EXO70*-FRB::hphNT1, *SMY1*-mNG::kanMX4 | This study |
| SGA1302_H6 | *MATa*, *can1*Δ::*STE2*pr-*LEU2*, *lyp1*Δ::, *his3*Δ1, *leu2*Δ0, *ura3*Δ0, *LYS2*+, *tor1*-1, *fpr1*Δ::kl*URA3*, *SLA2*-mCh-FKBP::natNT2, *EXO84*-FRB::hphNT1, *SMY1*-mNG::kanMX4 | This study |
| MKYSGA0070 | *MATa*, *can1*Δ::*STE2*pr-*LEU2*, *lyp1*Δ::, *his3*Δ1, *leu2*Δ0::HIS3MX6-*GAL1*pr-I-SceI, *ura3*Δ0, *LYS2*+, *tor1*-1, *fpr1*Δ::kanMX4, *SLA2*-mCh-FKBP::natNT2, *SEC3*-FRB::hphNT1, sfGFP-*SEC5* | Picco et al. [2] |
| MKYSGA0071 | *MATa*, *can1*Δ::*STE2*pr-*LEU2*, *lyp1*Δ::, *his3*Δ1, *leu2*Δ0::HIS3MX6-*GAL1*pr-I-SceI, *ura3*Δ0, *LYS2*+, *tor1*-1, *fpr1*Δ::kanMX4, *SLA2*-mCh-FKBP::natNT2, *SEC3*-FRB::hphNT1, sfGFP-*SEC6* | Picco et al. [2] |
| MKYSGA0072 | *MATa*, *can1*Δ::*STE2*pr-*LEU2*, *lyp1*Δ::, *his3*Δ1, *leu2*Δ0::HIS3MX6-*GAL1*pr-I-SceI, *ura3*Δ0, *LYS2*+, *tor1*-1, *fpr1*Δ::kanMX4, *SLA2*-mCh-FKBP::natNT2, *SEC3*-FRB::hphNT1, sfGFP-*SEC10* | Picco et al. [2] |
| MKY2968 (OGY1424) | *MATa*, *can1*Δ::*STE2*pr-*LEU2*, *lyp1*Δ::, *his3*Δ1, *leu2*Δ0::HIS3MX6-*GAL1*pr-I-SceI, *ura3*Δ0, *LYS2*+, *tor1*-1, *fpr1*Δ::kanMX4, *SLA2*-mCh-FKBP::natNT2, *SEC3*-FRB::hphNT1, sfGFP-*EXO84* | Picco et al. [2] |
| MKYSGA0074 | *MATa*, *can1*Δ::*STE2*pr-*LEU2*, *lyp1*Δ::, *his3*Δ1, *leu2*Δ0::HIS3MX6-*GAL1*pr-I-SceI, *ura3*Δ0, *LYS2*+, *tor1*-1, *fpr1*Δ::kanMX4, *SLA2*-mCh-FKBP::natNT2, *SEC6*-FRB::hphNT1, sfGFP-*SEC3* | Picco et al. [2] |
| MKY2924 | *MATa*, *can1*Δ::*STE2*pr-*LEU2*, *lyp1*Δ::, *his3*Δ1, *leu2*Δ0::HIS3MX6-*GAL1*pr-I-SceI, *ura3*Δ0, *LYS2*+, *tor1*-1, *fpr1*Δ::kanMX4, *SLA2*-mCh-FKBP::natNT2, *SEC6*-FRB::hphNT1, sfGFP-*EXO70* | Picco et al. [2] |
| MKY2969 | *MATa*, *can1*Δ::*STE2*pr-*LEU2*, *lyp1*Δ::, *his3*Δ1, *leu2*Δ0::HIS3MX6-*GAL1*pr-I-SceI, *ura3*Δ0, *LYS2*+, *tor1*-1, *fpr1*Δ::kanMX4, *SLA2*-mCh-FKBP::natNT2, *SEC6*-FRB::hphNT1, sfGFP-*EXO84* | Picco et al. [2] |
| MKYSGA0077 | *MATa*, *can1*Δ::*STE2*pr-*LEU2*, *lyp1*Δ::, *his3*Δ1, *leu2*Δ0::HIS3MX6-*GAL1*pr-I-SceI, *ura3*Δ0, *LYS2*+, *tor1*-1, *fpr1*Δ::kanMX4, *SLA2*-mCh-FKBP::natNT2, *SEC8*-FRB::hphNT1, sfGFP-*SEC3* | Picco et al. [2] |
| MKYSGA0078 | *MATa*, *can1*Δ::*STE2*pr-*LEU2*, *lyp1*Δ::, *his3*Δ1, *leu2*Δ0::HIS3MX6-*GAL1*pr-I-SceI, *ura3*Δ0, *LYS2*+, *tor1*-1, *fpr1*Δ::kanMX4, *SLA2*-mCh-FKBP::natNT2, *SEC8*-FRB::hphNT1, sfGFP-*SEC5* | Picco et al. [2] |
| MKYSGA0079 | *MATa*, *can1*Δ::*STE2*pr-*LEU2*, *lyp1*Δ::, *his3*Δ1, *leu2*Δ0::HIS3MX6-*GAL1*pr-I-SceI, *ura3*Δ0, *LYS2*+, *tor1*-1, *fpr1*Δ::kanMX4, *SLA2*-mCh-FKBP::natNT2, *SEC8*-FRB::hphNT1, sfGFP-*SEC6* | Picco et al. [2] |

| | | |
|---|---|---|
| MKYSGA0080 | *MATa*, *can1*Δ::*STE2*pr-*LEU2*, *lyp1*Δ::, *his3*Δ1, *leu2*Δ0::HIS3MX6-*GAL1*pr-I-SceI, *ura3*Δ0, *LYS2*+, *tor1*-1, *fpr1*Δ::kanMX4, *SLA2*-mCh-FKBP::natNT2, *SEC8*-FRB::hphNT1, sfGFP-*SEC10* | Picco et al. [2] |
| MKYSGA0082 | *MATa*, *can1*Δ::*STE2*pr-*LEU2*, *lyp1*Δ::, *his3*Δ1, *leu2*Δ0::HIS3MX6-*GAL1*pr-I-SceI, *ura3*Δ0, *LYS2*+, *tor1*-1, *fpr1*Δ::kanMX4, *SLA2*-mCh-FKBP::natNT2, *SEC10*-FRB::hphNT1, sfGFP-*SEC5* | Picco et al. [2] |
| MKYSGA0083 | *MATa*, *can1*Δ::*STE2*pr-*LEU2*, *lyp1*Δ::, *his3*Δ1, *leu2*Δ0::HIS3MX6-*GAL1*pr-I-SceI, *ura3*Δ0, *LYS2*+, *tor1*-1, *fpr1*Δ::kanMX4, *SLA2*-mCh-FKBP::natNT2, *SEC10*-FRB::hphNT1, sfGFP-*SEC6* | Picco et al. [2] |
| MKYSGA0084 | *MATa*, *can1*Δ::*STE2*pr-*LEU2*, *lyp1*Δ::, *his3*Δ1, *leu2*Δ0::HIS3MX6-*GAL1*pr-I-SceI, *ura3*Δ0, *LYS2*+, *tor1*-1, *fpr1*Δ::kanMX4, *SLA2*-mCh-FKBP::natNT2, *SEC10*-FRB::hphNT1, sfGFP-*SEC15* | Picco et al. [2] |
| MKY2926 | *MATa*, *can1*Δ::*STE2*pr-*LEU2*, *lyp1*Δ::, *his3*Δ1, *leu2*Δ0::HIS3MX6-*GAL1*pr-I-SceI, *ura3*Δ0, *LYS2*+, *tor1*-1, *fpr1*Δ::kanMX4, *SLA2*-mCh-FKBP::natNT2, *SEC10*-FRB::hphNT1, sfGFP-*EXO70* | Picco et al. [2] |
| MKY2934 | *MATa*, *can1*Δ::*STE2*pr-*LEU2*, *lyp1*Δ::, *his3*Δ1, *leu2*Δ0::HIS3MX6-*GAL1*pr-I-SceI, *ura3*Δ0, *LYS2*+, *tor1*-1, *fpr1*Δ::kanMX4, *SLA2*-mCh-FKBP::natNT2, *SEC10*-FRB::hphNT1, sfGFP-*EXO84* | Picco et al. [2] |
| MKYSGA0085 | *MATa*, *can1*Δ::*STE2*pr-*LEU2*, *lyp1*Δ::, *his3*Δ1, *leu2*Δ0::HIS3MX6-*GAL1*pr-I-SceI, *ura3*Δ0, *LYS2*+, *tor1*-1, *fpr1*Δ::kanMX4, *SLA2*-mCh-FKBP::natNT2, *SEC15*-FRB::hphNT1, sfGFP-*SEC3* | Picco et al. [2] |
| MKYSGA0086 | *MATa*, *can1*Δ::*STE2*pr-*LEU2*, *lyp1*Δ::, *his3*Δ1, *leu2*Δ0::HIS3MX6-*GAL1*pr-I-SceI, *ura3*Δ0, *LYS2*+, *tor1*-1, *fpr1*Δ::kanMX4, *SLA2*-mCh-FKBP::natNT2, *SEC15*-FRB::hphNT1, sfGFP-*SEC5* | Picco et al. [2] |
| MKYSGA0087 | *MATa*, *can1*Δ::*STE2*pr-*LEU2*, *lyp1*Δ::, *his3*Δ1, *leu2*Δ0::HIS3MX6-*GAL1*pr-I-SceI, *ura3*Δ0, *LYS2*+, *tor1*-1, *fpr1*Δ::kanMX4, *SLA2*-mCh-FKBP::natNT2, *SEC15*-FRB::hphNT1, sfGFP-*SEC6* | Picco et al. [2] |
| MKYSGA0088 | *MATa*, *can1*Δ::*STE2*pr-*LEU2*, *lyp1*Δ::, *his3*Δ1, *leu2*Δ0::HIS3MX6-*GAL1*pr-I-SceI, *ura3*Δ0, *LYS2*+, *tor1*-1, *fpr1*Δ::kanMX4, *SLA2*-mCh-FKBP::natNT2, *SEC15*-FRB::hphNT1, sfGFP-*SEC10* | Picco et al. [2] |
| MKY2971 | *MATa*, *can1*Δ::*STE2*pr-*LEU2*, *lyp1*Δ::, *his3*Δ1, *leu2*Δ0::HIS3MX6-*GAL1*pr-I-SceI, *ura3*Δ0, *LYS2*+, *tor1*-1, *fpr1*Δ::kanMX4, *SLA2*-mCh-FKBP::natNT2, *SEC15*-FRB::hphNT1, sfGFP-*EXO84* | Picco et al. [2] |
| MKYSGA0089 | *MATa*, *can1*Δ::*STE2*pr-*LEU2*, *lyp1*Δ::, *his3*Δ1, *leu2*Δ0::HIS3MX6-*GAL1*pr-I-SceI, *ura3*Δ0, *LYS2*+, *tor1*-1, *fpr1*Δ::kanMX4, *SLA2*-mCh-FKBP::natNT2, *EXO70*-FRB::hphNT1, sfGFP-*SEC3* | Picco et al. [2] |
| MKYSGA0090 | *MATa*, *can1*Δ::*STE2*pr-*LEU2*, *lyp1*Δ::, *his3*Δ1, *leu2*Δ0::HIS3MX6-*GAL1*pr-I-SceI, *ura3*Δ0, *LYS2*+, *tor1*-1, *fpr1*Δ::kanMX4, *SLA2*-mCh-FKBP::natNT2, *EXO70*-FRB::hphNT1, sfGFP-*SEC5* | Picco et al. [2] |
| MKYSGA0091 | *MATa*, *can1*Δ::*STE2*pr-*LEU2*, *lyp1*Δ::, *his3*Δ1, *leu2*Δ0::HIS3MX6-*GAL1*pr-I-SceI, *ura3*Δ0, *LYS2*+, *tor1*-1, | Picco et al. [2] |

| | | |
|---|---|---|
| | *fpr1*Δ::kanMX4, *SLA2*-mCh-FKBP::natNT2, *EXO70*-FRB::hphNT1, sfGFP-*SEC6* | |
| OGY1427 | *MATa*, *can1*Δ::*STE2*pr-*LEU2*, *lyp1*Δ::, *his3*Δ1, *leu2*Δ0::HIS3MX6-*GAL1*pr-I-SceI, *ura3*Δ0, *LYS2*+, *tor1*-1, *fpr1*Δ::kanMX4, *SLA2*-mCh-FKBP::natNT2, *EXO70*-FRB::hphNT1, sfGFP-*SEC10* | This study |
| MKYSGA0092 | *MATa*, *can1*Δ::*STE2*pr-*LEU2*, *lyp1*Δ::, *his3*Δ1, *leu2*Δ0::HIS3MX6-*GAL1*pr-I-SceI, *ura3*Δ0, *LYS2*+, *tor1*-1, *fpr1*Δ::kanMX4, *SLA2*-mCh-FKBP::natNT2, *EXO70*-FRB::hphNT1, sfGFP-*SEC15* | Picco et al. [2] |
| MKYSGA0093 | *MATa*, *can1*Δ::*STE2*pr-*LEU2*, *lyp1*Δ::, *his3*Δ1, *leu2*Δ0::HIS3MX6-*GAL1*pr-I-SceI, *ura3*Δ0, *LYS2*+, *tor1*-1, *fpr1*Δ::kanMX4, *SLA2*-mCh-FKBP::natNT2, *EXO70*-FRB::hphNT1, sfGFP-*EXO84* | Picco et al. [2] |
| MKYSGA0094 | *MATa*, *can1*Δ::*STE2*pr-*LEU2*, *lyp1*Δ::, *his3*Δ1, *leu2*Δ0::HIS3MX6-*GAL1*pr-I-SceI, *ura3*Δ0, *LYS2*+, *tor1*-1, *fpr1*Δ::kanMX4, *SLA2*-mCh-FKBP::natNT2, *EXO84*-FRB::hphNT1, sfGFP-*SEC3* | Picco et al. [2] |
| MKYSGA0095 | *MATa*, *can1*Δ::*STE2*pr-*LEU2*, *lyp1*Δ::, *his3*Δ1, *leu2*Δ0::HIS3MX6-*GAL1*pr-I-SceI, *ura3*Δ0, *LYS2*+, *tor1*-1, *fpr1*Δ::kanMX4, *SLA2*-mCh-FKBP::natNT2, *EXO84*-FRB::hphNT1, sfGFP-*SEC5* | Picco et al. [2] |
| MKYSGA0096 | *MATa*, *can1*Δ::*STE2*pr-*LEU2*, *lyp1*Δ::, *his3*Δ1, *leu2*Δ0::HIS3MX6-*GAL1*pr-I-SceI, *ura3*Δ0, *LYS2*+, *tor1*-1, *fpr1*Δ::kanMX4, *SLA2*-mCh-FKBP::natNT2, *EXO84*-FRB::hphNT1, sfGFP-*SEC6* | Picco et al. [2] |
| MKYSGA0098 (OGY1426) | *MATa*, *can1*Δ::*STE2*pr-*LEU2*, *lyp1*Δ::, *his3*Δ1, *leu2*Δ0::HIS3MX6-*GAL1*pr-I-SceI, *ura3*Δ0, *LYS2*+, *tor1*-1, *fpr1*Δ::kanMX4, *SLA2*-mCh-FKBP::natNT2, *EXO84*-FRB::hphNT1, sfGFP-*SEC15* | Picco et al. [2] |
| MKY2927 | *MATa*, *can1*Δ::*STE2*pr-*LEU2*, *lyp1*Δ::, *his3*Δ1, *leu2*Δ0::HIS3MX6-*GAL1*pr-I-SceI, *ura3*Δ0, *LYS2*+, *tor1*-1, *fpr1*Δ::kanMX4, *SLA2*-mCh-FKBP::natNT2, *EXO84*-FRB::hphNT1, sfGFP-*EXO70* | Picco et al. [2] |
| BY4741 | *MATa*, *his3*Δ1, *leu2*Δ0, *met15*Δ0, *ura3*Δ0 | Invitrogen |
| BY4742 | *MATα*, *his3*Δ1, *leu2*Δ0, *met15*Δ0, *ura3*Δ0 | Invitrogen |
| MKY2127 | *MATα*, *can1*Δ::*STE2*pr-*LEU2*, *lyp1*Δ::, *his3*Δ1, *leu2*Δ0, *ura3*Δ0, *LYS2*+ | Gallego et al. [3] |
| MKY2128 | *MATα*, *can1*Δ::*STE2*pr-*LEU2*, *lyp1*Δ::, *his3*Δ1, *leu2*Δ0, *ura3*Δ0, *LYS2*+, *tor1*-1, *fpr1*Δ::kl*URA3* | Gallego et al. [3] |
| MKY2129 | *MATα*, *can1*Δ::*STE2*pr-*LEU2*, *lyp1*Δ::, *his3*Δ1, *leu2*Δ0, *ura3*Δ0, *LYS2*+, *tor1*-1, *fpr1*Δ::kl*URA3*, *SLA2*-mCh-FKBP::natNT2 | Picco et al. [2] |
| OGY0228 | *MATα*, *can1*Δ::*STE2*pr-*LEU2*, *lyp1*Δ::, *his3*Δ1, *leu2*Δ0, *ura3*Δ0, *LYS2*+, *tor1*-1, *fpr1*Δ::kanMX4, *SLA2*-mCh-FKBP::natNT2, *SEC3*-FRB::hphNT1 | This study |
| OGY0229 | *MATα*, *can1*Δ::*STE2*pr-*LEU2*, *lyp1*Δ::, *his3*Δ1, *leu2*Δ0, *ura3*Δ0, *LYS2*+, *tor1*-1, *fpr1*Δ::kanMX4, *SLA2*-mCh-FKBP::natNT2, *SEC5*-FRB::hphNT1 | This study |

| | | |
|---|---|---|
| OGY0230 | *MATα*, *can1*Δ::*STE2*pr-*LEU2*, *lyp1*Δ::, *his3*Δ1, *leu2*Δ0, *ura3*Δ0, *LYS2*+, *tor1*-1, *fpr1*Δ::kanMX4, *SLA2*-mCh-FKBP::natNT2, *SEC6*-FRB::hphNT1 | This study |
| OGY0231 | *MATα*, *can1*Δ::*STE2*pr-*LEU2*, *lyp1*Δ::, *his3*Δ1, *leu2*Δ0, *ura3*Δ0, *LYS2*+, *tor1*-1, *fpr1*Δ::kanMX4, *SLA2*-mCh-FKBP::natNT2, *SEC8*-FRB::hphNT1 | This study |
| OGY0232 | *MATα*, *can1*Δ::*STE2*pr-*LEU2*, *lyp1*Δ::, *his3*Δ1, *leu2*Δ0, *ura3*Δ0, *LYS2*+, *tor1*-1, *fpr1*Δ::kanMX4, *SLA2*-mCh-FKBP::natNT2, *SEC10*-FRB::hphNT1 | This study |
| OGY0233 | *MATα*, *can1*Δ::*STE2*pr-*LEU2*, *lyp1*Δ::, *his3*Δ1, *leu2*Δ0, *ura3*Δ0, *LYS2*+, *tor1*-1, *fpr1*Δ::kanMX4, *SLA2*-mCh-FKBP::natNT2, *SEC15*-FRB::hphNT1 | This study |
| OGY0234 | *MATα*, *can1*Δ::*STE2*pr-*LEU2*, *lyp1*Δ::, *his3*Δ1, *leu2*Δ0, *ura3*Δ0, *LYS2*+, *tor1*-1, *fpr1*Δ::kanMX4, *SLA2*-mCh-FKBP::natNT2, *EXO70*-FRB::hphNT1 | This study |
| OGY0235 | *MATα*, *can1*Δ::*STE2*pr-*LEU2*, *lyp1*Δ::, *his3*Δ1, *leu2*Δ0, *ura3*Δ0, *LYS2*+, *tor1*-1, *fpr1*Δ::kanMX4, *SLA2*-mCh-FKBP::natNT2, *EXO84*-FRB::hphNT1 | This study |
| OGY1060 | *MATa*, *his3*Δ1, *leu2*Δ0, *met15*Δ0, *ura3*Δ0, *tor1*-1, *SEC3*-mNeonGreen::kanMX4 | This study |
| OGY1061 | *MATa*, *his3*Δ1, *leu2*Δ0, *met15*Δ0, *ura3*Δ0, *tor1*-1, *SEC5*-mNeonGreen::kanMX4 | This study |
| OGY1062 | *MATa*, *his3*Δ1, *leu2*Δ0, *met15*Δ0, *ura3*Δ0, *tor1*-1, *SEC6*-mNeonGreen::kanMX4 | This study |
| OGY1063 | *MATa*, *his3*Δ1, *leu2*Δ0, *met15*Δ0, *ura3*Δ0, *tor1*-1, *SEC8*-mNeonGreen::kanMX4 | This study |
| OGY1064 | *MATa*, *his3*Δ1, *leu2*Δ0, *met15*Δ0, *ura3*Δ0, *tor1*-1, *SEC10*-mNeonGreen::kanMX4 | This study |
| OGY1065 | *MATa*, *his3*Δ1, *leu2*Δ0, *met15*Δ0, *ura3*Δ0, *tor1*-1, *SEC15*-mNeonGreen::kanMX4 | This study |
| OGY1066 | *MATa*, *his3*Δ1, *leu2*Δ0, *met15*Δ0, *ura3*Δ0, *tor1*-1, *EXO70*-mNeonGreen::kanMX4 | This study |
| OGY1067 | *MATa*, *his3*Δ1, *leu2*Δ0, *met15*Δ0, *ura3*Δ0, *tor1*-1, *EXO84*-mNeonGreen::kanMX4 | This study |
| OGY1030 | *MATα*, *his3*Δ1 *leu2*Δ0 *ura3*Δ0 *LYS2*+, *can1*Δ::*STE2*pr-*Leu2*, *lyp1*Δ::, *tor1*-1, *fpr1*Δ::kanMX4, *SLA2*-mCh-FKBP::natNT2, *SEC6*-FRB::hphNT1 | This study |
| OGY1031 | *MATα*, *his3*Δ1 *leu2*Δ0 *ura3*Δ0 *LYS2*+, *can1*Δ::*STE2*pr-*Leu2*, *lyp1*Δ::, *tor1*-1, *fpr1*Δ::kanMX4, *SLA2*-mCh-FKBP::natNT2, *SEC8*-FRB::hphNT1 | This study |
| OGY1032 | *MATα*, *his3*Δ1 *leu2*Δ0 *ura3*Δ0 *LYS2*+, *can1*Δ::*STE2*pr-*Leu2*, *lyp1*Δ::, *tor1*-1, *fpr1*Δ::kanMX4, *SLA2*-mCh-FKBP::natNT2, *SEC10*-FRB::hphNT1 | This study |

| | | |
|---|---|---|
| OGY1039 | *MATα*, *his3*Δ1 *leu2*Δ0 *ura3*Δ0 *LYS2*+, *can1*Δ::*STE2*pr-*Leu2*, *lyp1*Δ::, *tor1*-1, *fpr1*Δ::kanMX4, *SLA2*-mCh-FKBP::natNT2, *SEC3*-FRB::hphNT1 | This study |
| OGY1040 | *MATα*, *his3*Δ1 *leu2*Δ0 *ura3*Δ0 *LYS2*+, *can1*Δ::*STE2*pr-*Leu2*, *lyp1*Δ::, *tor1*-1, *fpr1*Δ::kanMX4, *SLA2*-mCh-FKBP::natNT2, *SEC5*-FRB::hphNT1 | This study |
| OGY1041 | *MATα*, *his3*Δ1 *leu2*Δ0 *ura3*Δ0 *LYS2*+, *can1*Δ::*STE2*pr-*Leu2*, *lyp1*Δ::, *tor1*-1, *fpr1*Δ::kanMX4, *SLA2*-mCh-FKBP::natNT2, *SEC15*-FRB::hphNT1 | This study |
| OGY1042 | *MATα*, *his3*Δ1 *leu2*Δ0 *ura3*Δ0 *LYS2*+, *can1*Δ::*STE2*pr-*Leu2*, *lyp1*Δ::, *tor1*-1, *fpr1*Δ::kanMX4, *SLA2*-mCh-FKBP::natNT2, *EXO70*-FRB::hphNT1 | This study |
| OGY1043 | *MATα*, *his3*Δ1 *leu2*Δ0 *ura3*Δ0 *LYS2*+, *can1*Δ::*STE2*pr-*Leu2*, *lyp1*Δ::, *tor1*-1, *fpr1*Δ::kanMX4, *SLA2*-mCh-FKBP::natNT2, *EXO84*-FRB::hphNT1 | This study |
| OGY1026 | *MATα*, *his3*Δ1 *leu2*Δ0 *ura3*Δ0 *LYS2*+, *can1*Δ::*STE2*pr-*Leu2*, *lyp1*Δ::, *tor1*-1, *fpr1*Δ::kanMX4, *SLA2*-mCh-FKBP::natNT2 | This study |
| OGY1071 | *MATa*, *his3*Δ1 *leu2*Δ0 *met15*Δ0 *ura3*Δ0, *tor1*-1, *GYL1*-mNeonGreen::kanMX4 | This study |
| OGY1072 | *MATa*, *his3*Δ1 *leu2*Δ0 *met15*Δ0 *ura3*Δ0, *tor1*-1, *GYP5*-mNeonGreen::kanMX4 | This study |
| OGY1074 | *MATa*, *his3*Δ1 *leu2*Δ0 *met15*Δ0 *ura3*Δ0, *tor1*-1, *SEC2*-mNeonGreen::kanMX4 | This study |
| OGY1075 | *MATa*, *his3*Δ1 *leu2*Δ0 *met15*Δ0 *ura3*Δ0, *tor1*-1, *MYO2*-mNeonGreen::kanMX4 | This study |
| OGY1092 | *MATa*, *his3*Δ1 *leu2*Δ0 *met15*Δ0 *ura3*Δ0, *tor1*-1, *SMY1*-mNeonGreen::kanMX4 | This study |
| GFP-5 H4 | *MATa his3*Δ1 *leu2*Δ0 *met15*Δ0 *ura3*Δ0, *Gyp5*-GFP Kan | This study |
| OGY0001 | MKY0516 (Invitrogen BY4741) | Invitrogen |
| SGA1301-G8 | *MATa*, *can1*Δ::*STE2*pr-*LEU2*, *lyp1*Δ::, *his3*Δ1, *leu2*Δ0, *ura3*Δ0, *LYS2*+, *tor1*-1, *fpr1*Δ::kl*URA3*, *SLA2*-mCh-FKBP::natNT2, *EXO70*-FRB::hphNT1, *EXO84*-mNG::kanMX4 | This study |
| SGA1301-G9 | *MATa*, *can1*Δ::*STE2*pr-*LEU2*, *lyp1*Δ::, *his3*Δ1, *leu2*Δ0, *ura3*Δ0, *LYS2*+, *tor1*-1, *fpr1*Δ::kl*URA3*, *SLA2*-mCh-FKBP::natNT2, *EXO70*-FRB::hphNT1, *Bem2*-mNG::kanMX4 | This study |
| SGA1301-G10 | *MATa*, *can1*Δ::*STE2*pr-*LEU2*, *lyp1*Δ::, *his3*Δ1, *leu2*Δ0, *ura3*Δ0, *LYS2*+, *tor1*-1, *fpr1*Δ::kl*URA3*, *SLA2*-mCh-FKBP::natNT2, *EXO70*-FRB::hphNT1, *Boi1*-mNG::kanMX4 | This study |
| SGA1301-G11 | *MATa*, *can1*Δ::*STE2*pr-*LEU2*, *lyp1*Δ::, *his3*Δ1, *leu2*Δ0, *ura3*Δ0, *LYS2*+, *tor1*-1, *fpr1*Δ::kl*URA3*, *SLA2*-mCh-FKBP::natNT2, *EXO70*-FRB::hphNT1, *Boi2*-mNG::kanMX4 | This study |
| SGA1301-G12 | *MATa*, *can1*Δ::*STE2*pr-*LEU2*, *lyp1*Δ::, *his3*Δ1, *leu2*Δ0, *ura3*Δ0, *LYS2*+, *tor1*-1, *fpr1*Δ::kl*URA3*, *SLA2*-mCh-FKBP::natNT2, *EXO70*-FRB::hphNT1, *Gyl1*-mNG::kanMX4 | This study |

| | | |
|---|---|---|
| SGA1302-G1 | *MATa*, *can1*Δ::*STE2*pr-*LEU2*, *lyp1*Δ::, *his3*Δ1, *leu2*Δ0, *ura3*Δ0, *LYS2*+, *tor1*-1, *fpr1*Δ::kl*URA3*, *SLA2*-mCh-FKBP::natNT2, *EXO70*-FRB::hphNT1, *Gyp5*-mNG::kanMX4 | This study |
| SGA1302-G2 | *MATa*, *can1*Δ::*STE2*pr-*LEU2*, *lyp1*Δ::, *his3*Δ1, *leu2*Δ0, *ura3*Δ0, *LYS2*+, *tor1*-1, *fpr1*Δ::kl*URA3*, *SLA2*-mCh-FKBP::natNT2, *EXO70*-FRB::hphNT1, *Mso1*-mNG::kanMX4 | This study |
| SGA1302-G3 | *MATa*, *can1*Δ::*STE2*pr-*LEU2*, *lyp1*Δ::, *his3*Δ1, *leu2*Δ0, *ura3*Δ0, *LYS2*+, *tor1*-1, *fpr1*Δ::kl*URA3*, *SLA2*-mCh-FKBP::natNT2, *EXO70*-FRB::hphNT1, *SEC2*-mNG::kanMX4 | This study |
| SGA1302-G4 | *MATa*, *can1*Δ::*STE2*pr-*LEU2*, *lyp1*Δ::, *his3*Δ1, *leu2*Δ0, *ura3*Δ0, *LYS2*+, *tor1*-1, *fpr1*Δ::kl*URA3*, *SLA2*-mCh-FKBP::natNT2, *EXO70*-FRB::hphNT1, *Myo2*-mNG::kanMX4 | This study |
| SGA1302-G5 | *MATa*, *can1*Δ::*STE2*pr-*LEU2*, *lyp1*Δ::, *his3*Δ1, *leu2*Δ0, *ura3*Δ0, *LYS2*+, *tor1*-1, *fpr1*Δ::kl*URA3*, *SLA2*-mCh-FKBP::natNT2, *EXO70*-FRB::hphNT1, *Smy1*-mNG::kanMX4 | This study |
| SGA1302-G6 | *MATa*, *can1*Δ::*STE2*pr-*LEU2*, *lyp1*Δ::, *his3*Δ1, *leu2*Δ0, *ura3*Δ0, *LYS2*+, *tor1*-1, *fpr1*Δ::kl*URA3*, *SLA2*-mCh-FKBP::natNT2, *EXO70*-FRB::hphNT1, *Sec18*-mNG::kanMX4 | This study |
| SGA1302-G7 | *MATa*, *can1*Δ::*STE2*pr-*LEU2*, *lyp1*Δ::, *his3*Δ1, *leu2*Δ0, *ura3*Δ0, *LYS2*+, *tor1*-1, *fpr1*Δ::kl*URA3*, *SLA2*-mCh-FKBP::natNT2, *EXO70*-FRB::hphNT1, *Cdc24*-mNG::kanMX4 | This study |
| SGA1302-G8 | *MATa*, *can1*Δ::*STE2*pr-*LEU2*, *lyp1*Δ::, *his3*Δ1, *leu2*Δ0, *ura3*Δ0, *LYS2*+, *tor1*-1, *fpr1*Δ::kl*URA3*, *SLA2*-mCh-FKBP::natNT2, *EXO70*-FRB::hphNT1, *Smy1*-mNG::kanMX4 | This study |
| SGA1302-G9 | *MATa*, *can1*Δ::*STE2*pr-*LEU2*, *lyp1*Δ::, *his3*Δ1, *leu2*Δ0, *ura3*Δ0, *LYS2*+, *tor1*-1, *fpr1*Δ::kl*URA3*, *SLA2*-mCh-FKBP::natNT2, *EXO70*-FRB::hphNT1, *Sec18*-mNG::kanMX4 | This study |
| SGA1302-G10 | *MATa*, *can1*Δ::*STE2*pr-*LEU2*, *lyp1*Δ::, *his3*Δ1, *leu2*Δ0, *ura3*Δ0, *LYS2*+, *tor1*-1, *fpr1*Δ::kl*URA3*, *SLA2*-mCh-FKBP::natNT2, *EXO70*-FRB::hphNT1, *Rgd3*-mNG::kanMX4 | This study |
| SGA1302-G11 | *MATa*, *can1*Δ::*STE2*pr-*LEU2*, *lyp1*Δ::, *his3*Δ1, *leu2*Δ0, *ura3*Δ0, *LYS2*+, *tor1*-1, *fpr1*Δ::kl*URA3*, *SLA2*-mCh-FKBP::natNT2, *EXO70*-FRB::hphNT1, *Bem1*-mNG::kanMX4 | This study |
| SGA1313-G1 | *MATa*, *can1*Δ::*STE2*pr-*LEU2*, *lyp1*Δ::, *his3*Δ1, *leu2*Δ0, *ura3*Δ0, *LYS2*+, *tor1*-1, *fpr1*Δ::KanMX4, *GAL1*pr-I-SceI::HIS3MX6, *SLA2*-mCh-FKBP::natNT2, *EXO70*-FRB::hphNT1, mNG-*Cdc42* | This study |
| SGA1313-G2 | *MATa*, *can1*Δ::*STE2*pr-*LEU2*, *lyp1*Δ::, *his3*Δ1, *leu2*Δ0, *ura3*Δ0, *LYS2*+, *tor1*-1, *fpr1*Δ::KanMX4, *GAL1*pr-I-SceI::HIS3MX6, *SLA2*-mCh-FKBP::natNT2, *EXO70*-FRB::hphNT1, mNG-*Sro77* | This study |
| SGA1313-G3 | *MATa*, *can1*Δ::*STE2*pr-*LEU2*, *lyp1*Δ::, *his3*Δ1, *leu2*Δ0, *ura3*Δ0, *LYS2*+, *tor1*-1, *fpr1*Δ::KanMX4, *GAL1*pr-I-SceI::HIS3MX6, *SLA2*-mCh-FKBP::natNT2, *EXO70*-FRB::hphNT1, mNG-*Sro77* | This study |
| SGA1313-G4 | *MATa*, *can1*Δ::*STE2*pr-*LEU2*, *lyp1*Δ::, *his3*Δ1, *leu2*Δ0, *ura3*Δ0, *LYS2*+, *tor1*-1, *fpr1*Δ::KanMX4, *GAL1*pr-I-SceI::HIS3MX6, *SLA2*-mCh-FKBP::natNT2, *EXO70*-FRB::hphNT1, mNG-*Kin2* | This study |
| SGA1313-G5 | *MATa*, *can1*Δ::*STE2*pr-*LEU2*, *lyp1*Δ::, *his3*Δ1, *leu2*Δ0, *ura3*Δ0, *LYS2*+, *tor1*-1, *fpr1*Δ::KanMX4, *GAL1*pr-I-SceI::HIS3MX6, *SLA2*-mCh-FKBP::natNT2, *EXO70*-FRB::hphNT1, mNG-*Sec1* | This study |
| SGA1313-G6 | *MATa*, *can1*Δ::*STE2*pr-*LEU2*, *lyp1*Δ::, *his3*Δ1, *leu2*Δ0, *ura3*Δ0, *LYS2*+, *tor1*-1, *fpr1*Δ::KanMX4, *GAL1*pr-I-SceI::HIS3MX6, *SLA2*-mCh-FKBP::natNT2, *EXO70*-FRB::hphNT1, mNG-*Rho3* | This study |

| | | |
|---|---|---|
| SGA1313-G7 | *MATa*, *can1*Δ::*STE2*pr-*LEU2*, *lyp1*Δ::, *his3*Δ1, *leu2*Δ0, *ura3*Δ0, *LYS2*+, *tor1*-1, *fpr1*Δ::KanMX4, *GAL1*pr-I-SceI::HIS3MX6, *SLA2*-mCh-FKBP::natNT2, *EXO70*-FRB::hphNT1, mNG-*Snc2* | This study |
| SGA1313-G8 | *MATa*, *can1*Δ::*STE2*pr-*LEU2*, *lyp1*Δ::, *his3*Δ1, *leu2*Δ0, *ura3*Δ0, *LYS2*+, *tor1*-1, *fpr1*Δ::KanMX4, *GAL1*pr-I-SceI::HIS3MX6, *SLA2*-mCh-FKBP::natNT2, *EXO70*-FRB::hphNT1, mNG-*Rho1* | This study |
| SGA1313-G9 | *MATa*, *can1*Δ::*STE2*pr-*LEU2*, *lyp1*Δ::, *his3*Δ1, *leu2*Δ0, *ura3*Δ0, *LYS2*+, *tor1*-1, *fpr1*Δ::KanMX4, *GAL1*pr-I-SceI::HIS3MX6, *SLA2*-mCh-FKBP::natNT2, *EXO70*-FRB::hphNT1, mNG-*Sso1* | This study |
| SGA1313-G10 | *MATa*, *can1*Δ::*STE2*pr-*LEU2*, *lyp1*Δ::, *his3*Δ1, *leu2*Δ0, *ura3*Δ0, *LYS2*+, *tor1*-1, *fpr1*Δ::KanMX4, *GAL1*pr-I-SceI::HIS3MX6, *SLA2*-mCh-FKBP::natNT2, *EXO70*-FRB::hphNT1, mNG-*Sso2* | This study |
| SGA1313-G11 | *MATa*, *can1*Δ::*STE2*pr-*LEU2*, *lyp1*Δ::, *his3*Δ1, *leu2*Δ0, *ura3*Δ0, *LYS2*+, *tor1*-1, *fpr1*Δ::KanMX4, *GAL1*pr-I-SceI::HIS3MX6, *SLA2*-mCh-FKBP::natNT2, *EXO70*-FRB::hphNT1, mNG-*Rho4* | This study |
| SGA1306-G1 | *MATa*, *can1*Δ::*STE2*pr-*LEU2*, *lyp1*Δ::, *his3*Δ1, *leu2*Δ0, *ura3*Δ0, *LYS2*+, *tor1*-1, *fpr1*Δ::KanMX4, *GAL1*pr-I-SceI::HIS3MX6, *SLA2*-mCh-FKBP::natNT2, *EXO70*-FRB::hphNT1, mNG-*Snc1* | This study |
| SGA1306-G2 | *MATa*, *can1*Δ::*STE2*pr-*LEU2*, *lyp1*Δ::, *his3*Δ1, *leu2*Δ0, *ura3*Δ0, *LYS2*+, *tor1*-1, *fpr1*Δ::KanMX4, *GAL1*pr-I-SceI::HIS3MX6, *SLA2*-mCh-FKBP::natNT2, *EXO70*-FRB::hphNT1, mNG-*Sec9* | This study |

**Table S3. Dataset of fluorophore-to-fluorophore distance restraints.**

The table lists the estimated distance ($\mu$) and standard deviation ($\sigma$), with their corresponding estimated standard errors (SE$\mu$ and SE$\sigma$) between exocyst subunits, tagged either at its N_terminus (GFP_N) or at its C-terminus (mNG_C) and the anchor-mCh, when the exocyst was recruited to the anchor-mCh in a specific orientation by the bait-FRB (85 distances). This first set of distances were used in the iterative four-step workflow of IMP to restrain the 3D location of each of the eight exocyst subunits. Additionally, the table list the estimated $\mu$, SE$\mu$, $\sigma$, and SE$\sigma$ between the anchor-mCh and selected tethering regulators C-terminally-tagged with mNG (Gyl1-mNG, Gyp5-mNG, Sec2-mNG, Myo2-mNG, Smy1-mNG), when the exocyst was recruited to the anchor-mCh in a specific orientation by the bait-FRB. This second set of distances were used to determine the average position of the mNG tag fused to each prey with respect to the exocyst.

| Bait | Prey | Estimated $\mu$ (nm) | Estimated SE$\mu$ (nm) | Estimated $\sigma$ (nm) | Estimated SE$\sigma$ (nm) | Number of measurements |
| --- | --- | --- | --- | --- | --- | --- |
| Sec6-FRB | Sec3_GFP_N | 28.55 | 2.47 | 19.56 | 1.61 | 182 |
| Sec8-FRB | Sec3_GFP_N | 25.26 | 1.94 | 19.58 | 1.54 | 204 |
| Sec15-FRB | Sec3_GFP_N | 25.31 | 4.17 | 21.06 | 2.35 | 117 |
| Exo70-FRB | Sec3_GFP_N | 24.02 | 2.26 | 18.06 | 1.37 | 221 |
| Exo84-FRB | Sec3_GFP_N | 36.41 | 3.53 | 24.61 | 2.36 | 127 |
| Sec5-FRB | Sec3_NG_C | 30.21 | 2.4 | 20.3 | 1.91 | 131 |
| Sec6-FRB | Sec3_NG_C | 30.4 | 2.8 | 20.47 | 1.85 | 149 |

| | | | | | | |
|---|---|---|---|---|---|---|
| Sec15-FRB | Sec3_NG_C | 28.08 | 2.54 | 18.95 | 1.61 | 119 |
| Exo70-FRB | Sec3_NG_C | 27.79 | 2.35 | 19.36 | 1.39 | 193 |
| Exo84-FRB | Sec3_NG_C | 33.6 | 2.39 | 20.35 | 1.65 | 156 |
| Sec3-FRB | Sec5_GFP_N | 24.12 | 1.91 | 16.14 | 1.27 | 198 |
| Sec8-FRB | Sec5_GFP_N | 28.57 | 2.11 | 19.47 | 1.42 | 250 |
| Sec10-FRB | Sec5_GFP_N | 28.17 | 3.04 | 21.61 | 1.88 | 185 |
| Sec15-FRB | Sec5_GFP_N | 25.71 | 3.63 | 20.03 | 2.12 | 113 |
| Exo70-FRB | Sec5_GFP_N | 22.81 | 2.38 | 17.12 | 1.45 | 179 |
| Exo84-FRB | Sec5_GFP_N | 30.09 | 2.97 | 20.26 | 1.96 | 119 |
| Sec3-FRB | Sec5_NG_C | 32.21 | 3.34 | 23.3 | 2.06 | 143 |
| Sec6-FRB | Sec5_NG_C | 25.18 | 4.16 | 20.02 | 2.34 | 101 |
| Sec8-FRB | Sec5_NG_C | 29.94 | 2.84 | 20.3 | 1.96 | 124 |
| Sec10-FRB | Sec5_NG_C | 32.95 | 3.5 | 24.01 | 2.28 | 136 |
| Sec15-FRB | Sec5_NG_C | 23 | 4.99 | 20.6 | 2.61 | 97 |
| Exo70-FRB | Sec5_NG_C | 26.62 | 1.57 | 15.45 | 1.1 | 155 |
| Exo84-FRB | Sec5_NG_C | 24.98 | 2.41 | 17.42 | 1.59 | 162 |
| Sec3-FRB | Sec6_GFP_N | 30.76 | 2.27 | 19.38 | 1.65 | 153 |
| Sec8-FRB | Sec6_GFP_N | 27.68 | 2.5 | 19.81 | 1.16 | 262 |
| Sec10-FRB | Sec6_GFP_N | 29.74 | 3.04 | 20.61 | 1.96 | 134 |
| Sec15-FRB | Sec6_GFP_N | 24.62 | 2.92 | 17.77 | 1.93 | 111 |
| Exo70-FRB | Sec6_GFP_N | 23.36 | 1.54 | 15.27 | 1.03 | 248 |
| Exo84-FRB | Sec6_GFP_N | 23.15 | 2.21 | 17.34 | 1.34 | 221 |
| Sec3-FRB | Sec6_NG_C | 29.72 | 4.07 | 26.52 | 2.68 | 158 |
| Sec5-FRB | Sec6_NG_C | 34.17 | 2.12 | 18.97 | 1.58 | 137 |
| Sec8-FRB | Sec6_NG_C | 25.04 | 8.4 | 22.19 | 4.38 | 183 |
| Sec10-FRB | Sec6_NG_C | 30.43 | 4.27 | 23.91 | 2.56 | 109 |
| Sec15-FRB | Sec6_NG_C | 30.07 | 2.08 | 21.18 | 1.35 | 118 |
| Exo70-FRB | Sec6_NG_C | 28.2 | 4.27 | 23.46 | 2.5 | 96 |
| Exo84-FRB | Sec6_NG_C | 34.37 | 2.54 | 20.14 | 1.63 | 130 |

| | | | | | | |
|---|---|---|---|---|---|---|
| Sec3-FRB | Sec8_NG_C | 32.04 | 2.12 | 19.41 | 1.5 | 175 |
| Sec5-FRB | Sec8_NG_C | 27.41 | 2.48 | 20.16 | 1.61 | 208 |
| Sec6-FRB | Sec8_NG_C | 31.86 | 3.02 | 22.22 | 1.98 | 150 |
| Sec10-FRB | Sec8_NG_C | 35.26 | 1.33 | 21.92 | 1.69 | 137 |
| Sec15-FRB | Sec8_NG_C | 32.33 | 2.19 | 19.2 | 1.55 | 165 |
| Exo70-FRB | Sec8_NG_C | 27.62 | 2.82 | 21.48 | 1.75 | 221 |
| Exo84-FRB | Sec8_NG_C | 34.13 | 2.89 | 20.97 | 1.85 | 122 |
| Sec3-FRB | Sec10_GFP_N | 28.14 | 2.53 | 19.52 | 1.63 | 170 |
| Sec8-FRB | Sec10_GFP_N | 31.41 | 2.45 | 21.18 | 1.54 | 198 |
| Sec15-FRB | Sec10_GFP_N | 22.97 | 3.37 | 19 | 2.02 | 133 |
| Exo70-FRB | Sec10_GFP_N | 28.02 | 2.22 | 18.71 | 1.54 | 198 |
| Sec3-FRB | Sec10_NG_C | 30.03 | 2.33 | 19.2 | 1.57 | 159 |
| Sec5-FRB | Sec10_NG_C | 25.38 | 2.61 | 18.3 | 1.66 | 151 |
| Sec8-FRB | Sec10_NG_C | 31.54 | 2.39 | 20.45 | 1.54 | 176 |
| Sec15-FRB | Sec10_NG_C | 26.2 | 3.54 | 21.1 | 1.98 | 157 |
| Exo70-FRB | Sec10_NG_C | 30.17 | 2.64 | 21.07 | 1.7 | 173 |
| Exo84-FRB | Sec10_NG_C | 32.82 | 2.72 | 20.88 | 1.8 | 137 |
| Sec10-FRB | Sec15_GFP_N | 30.3 | 2.46 | 19.39 | 1.66 | 146 |
| Exo70-FRB | Sec15_GFP_N | 33.05 | 1.87 | 21.1 | 1.2 | 292 |
| Exo84-FRB | Sec15_GFP_N | 27.42 | 2.38 | 21.26 | 2.46 | 288 |
| Sec3-FRB | Sec15_NG_C | 28.74 | 1.64 | 12.63 | 1.13 | 86 |
| Sec5-FRB | Sec15_NG_C | 28.75 | 2.24 | 18.65 | 1.51 | 171 |
| Sec6-FRB | Sec15_NG_C | 32.62 | 3.8 | 21.27 | 2.84 | 135 |
| Sec8-FRB | Sec15_NG_C | 28.84 | 4.28 | 22.73 | 2.57 | 104 |
| Sec10-FRB | Sec15_NG_C | 31.38 | 2.56 | 18.63 | 1.86 | 105 |
| Exo70-FRB | Sec15_NG_C | 38.62 | 2.21 | 21.79 | 1.56 | 181 |
| Exo84-FRB | Sec15_NG_C | 29.97 | 3.08 | 20.91 | 3.92 | 111 |
| Sec6-FRB | Exo70_GFP_N | 29.13 | 3.4 | 20.26 | 2.22 | 113 |
| Sec10-FRB | Exo70_GFP_N | 29.83 | 2.67 | 19.17 | 0.8 | 146 |

| | | | | | | |
|---|---|---|---|---|---|---|
| Exo84-FRB | Exo70_GFP_N | 28.49 | 2.48 | 19.63 | 1.63 | 193 |
| Sec3-FRB | Exo70_NG_C | 34.98 | 3.13 | 22.92 | 2.33 | 119 |
| Sec5-FRB | Exo70_NG_C | 36.53 | 3.07 | 24.39 | 2.05 | 167 |
| Sec6-FRB | Exo70_NG_C | 31.81 | 3.22 | 22.91 | 2.15 | 149 |
| Sec8-FRB | Exo70_NG_C | 25.18 | 1.52 | 16.12 | 1.03 | 266 |
| Sec10-FRB | Exo70_NG_C | 31.33 | 2.73 | 20.69 | 1.65 | 158 |
| Sec15-FRB | Exo70_NG_C | 28.76 | 1.06 | 19.07 | 0.81 | 291 |
| Exo84-FRB | Exo70_NG_C | 29.31 | 2.65 | 21.18 | 1.49 | 196 |
| Sec3-FRB | Exo84_GFP_N | 30.42 | 3.28 | 20.91 | 1.99 | 122 |
| Sec6-FRB | Exo84_GFP_N | 30.86 | 2.16 | 21.67 | 1.32 | 300 |
| Sec10-FRB | Exo84_GFP_N | 35.14 | 3.87 | 24.67 | 2.51 | 107 |
| Sec15-FRB | Exo84_GFP_N | 28.96 | 2.55 | 20.01 | 1.82 | 174 |
| Exo70-FRB | Exo84_GFP_N | 25.08 | 2.35 | 18.07 | 1.45 | 183 |
| Sec3-FRB | Exo84_NG_C | 23.98 | 1.7 | 15.64 | 1.13 | 204 |
| Sec5-FRB | Exo84_NG_C | 24.48 | 2.17 | 18.27 | 1.26 | 248 |
| Sec6-FRB | Exo84_NG_C | 31.07 | 1.64 | 18.34 | 1.16 | 239 |
| Sec8-FRB | Exo84_NG_C | 22.03 | 1.8 | 16.1 | 1.17 | 243 |
| Sec10-FRB | Exo84_NG_C | 32.89 | 2.9 | 20.83 | 2.03 | 119 |
| Sec15-FRB | Exo84_NG_C | 28.83 | 2.59 | 18.77 | 1.74 | 127 |
| Exo70-FRB | Exo84_NG_C | 30.21 | 3.15 | 23.65 | 1.86 | 160 |
| Sec3-FRB | Gyl1_NG_C | 55.21 | 3.55 | 33.25 | 2.61 | 178 |
| Sec5-FRB | Gyl1_NG_C | 58.48 | 3.07 | 34.07 | 2.16 | 227 |
| Sec6-FRB | Gyl1_NG_C | 56.78 | 2.77 | 34.77 | 1.83 | 226 |
| Sec8-FRB | Gyl1_NG_C | 54.44 | 3.09 | 31.84 | 2.15 | 214 |
| Sec10-FRB | Gyl1_NG_C | 70.6 | 3.11 | 36.41 | 4.04 | 129 |
| Sec15-FRB | Gyl1_NG_C | 68.55 | 5.53 | 40.69 | 3.88 | 104 |
| Exo70-FRB | Gyl1_NG_C | 68.7 | 2.04 | 37.1 | 2.99 | 209 |
| Exo84-FRB | Gyl1_NG_C | 53.41 | 5.68 | 36.92 | 3.73 | 136 |
| Sec3-FRB | Gyp5_NG_C | 56.75 | 3.05 | 37.95 | 1.65 | 111 |

| | | | | | | |
|---|---|---|---|---|---|---|
| Sec5-FRB | Gyp5_NG_C | 57.27 | 5.46 | 41.37 | 3.51 | 183 |
| Sec6-FRB | Gyp5_NG_C | 61.49 | 3.81 | 36.44 | 2.94 | 161 |
| Sec8-FRB | Gyp5_NG_C | 65.24 | 6.25 | 42.18 | 4.22 | 116 |
| Sec15-FRB | Gyp5_NG_C | 68.16 | 6.65 | 44.09 | 4.66 | 104 |
| Exo70-FRB | Gyp5_NG_C | 65.48 | 2.35 | 37.31 | 6.96 | 132 |
| Exo84-FRB | Gyp5_NG_C | 59.68 | 6.87 | 37.18 | 7.35 | 167 |
| Sec3-FRB | Sec2_NG_C | 61.31 | 4.94 | 43.5 | 3.12 | 191 |
| Sec5-FRB | Sec2_NG_C | 64.54 | 5.41 | 41.63 | 3.52 | 152 |
| Sec6-FRB | Sec2_NG_C | 71.94 | 3.98 | 42.75 | 2.22 | 229 |
| Sec8-FRB | Sec2_NG_C | 65.68 | 5.91 | 45.25 | 3.91 | 158 |
| Sec15-FRB | Sec2_NG_C | 75.5 | 5.41 | 44.13 | 3.96 | 117 |
| Exo70-FRB | Sec2_NG_C | 72.38 | 4.04 | 39.25 | 2.91 | 166 |
| Exo84-FRB | Sec2_NG_C | 64.73 | 6.45 | 47.49 | 4.29 | 114 |
| Sec3-FRB | Myo2_NG_C | 60.12 | 5.94 | 42.73 | 3.8 | 154 |
| Sec5-FRB | Myo2_NG_C | 73.38 | 5.08 | 43.88 | 3.72 | 138 |
| Sec6-FRB | Myo2_NG_C | 78.59 | 3.36 | 37.17 | 2.5 | 169 |
| Sec8-FRB | Myo2_NG_C | 70.36 | 7.16 | 49.37 | 4.2 | 127 |
| Sec10-FRB | Myo2_NG_C | 63.38 | 5.68 | 39.89 | 3.75 | 112 |
| Sec15-FRB | Myo2_NG_C | 71.64 | 4.68 | 43.53 | 2.44 | 199 |
| Exo70-FRB | Myo2_NG_C | 68.19 | 4.46 | 36.73 | 3.1 | 119 |
| Exo84-FRB | Myo2_NG_C | 66.37 | 7.32 | 49.96 | 4.76 | 152 |
| Sec3-FRB | Smy1_NG_C | 68.52 | 6.01 | 42.14 | 4.06 | 112 |
| Sec5-FRB | Smy1_NG_C | 74.22 | 3.36 | 37.82 | 2.46 | 199 |
| Sec6-FRB | Smy1_NG_C | 64.53 | 2.34 | 50.81 | 1.78 | 284 |
| Sec8-FRB | Smy1_NG_C | 59.61 | 4.8 | 39.58 | 3.09 | 158 |
| Sec10-FRB | Smy1_NG_C | 67.04 | 2.72 | 26.49 | 2.04 | 110 |
| Sec15-FRB | Smy1_NG_C | 73.08 | 7.73 | 49.25 | 5.35 | 100 |
| Exo70-FRB | Smy1_NG_C | 78.67 | 1.74 | 37.75 | 4.17 | 299 |
| Exo84-FRB | Smy1_NG_C | 68.53 | 3.5 | 43.41 | 4.03 | 166 |

### Table S4. Direct protein-protein interactions from Y2H experiments reported in literature.

| Subunit 1 | Binding amino acids | Subunit 2 | Binding amino acids | Method | Reference |
| --- | --- | --- | --- | --- | --- |
| Sec3 | 500-1336 | Sec5 | 1-971 (ND) | Y2h and IP | [4,5] |
| Sec5 | 1-971 (ND) | Sec6 | 1-805 (ND) | Y2h and IP | [4] |
| Sec5 | 1-971 (ND) | Sec10 | 1-871 (ND) | Y2h and IP | [4] |
| Sec5 | 1-971 (ND) | Exo70 | 1-623 (ND) | Y2h and IP | [4] |
| Sec6 | 1-805 (ND) | Sec8 (ND) | 1-1065 | Y2h and IP | [4] |
| Sec10 | 2/3 N-term | Sec15 (ND) | 1-910 | Y2h and IP | [4,6,7] |

#### Table S5. Maximum separation restraints between the N and C termini of exocyst subunits and their flagging fluorophores.

The table lists, for each exocyst subunit, the maximum separation (in Å) between its N or C terminus (“Residue number”) and its tag (“Tag”). Maximum separations are estimated from the maximum length of the linker separating each termini to the corresponding fluorophore (mCh when the subunit was used as bait-FRB, and GFP or mNG when the subunit was labelled at the N or C terminus):

- Linker from RFP: $20aa - FKBP - FRB - 12aa - \frac{1}{2}RFP$
- Linker from sfGFP: $\frac{1}{2}GFP - 24aa$
- Linker from mNG: $24aa - \frac{1}{2}mNG$

Assuming an average separation between amino acids (Cɑ-Cɑ) of 3.5Å, and taking into account the major axis dimensions of the FRB/FKBP complex (PDB: 2RSE) and the fluorophores RFP (PDB: 3NED), GFP (PDB: 4EUL) and mNG (PDB:5LTP), the maximum dimensions for each linker were 202 Å (linker from mCh), 110 Å (linker from mNG) and 112 Å (linker from GFP).

| Tag | Protein | Residue number | Max. Separation (Å) |
| --- | --- | --- | --- |
| Sec3-FRB | Sec3 | 1336 | 202 |
| Sec3_NG_C | Sec3 | 1336 | 110 |
| Sec3_GFP_N | Sec3 | 1 | 112 |
| Sec5-FRB | Sec5 | 971 | 202 |
| Sec5_NG_C | Sec5 | 971 | 110 |
| Sec5_GFP_N | Sec5 | 1 | 112 |
| Sec6-FRB | Sec6 | 805 | 202 |
| Sec6_NG_C | Sec6 | 805 | 110 |
| Sec6_GFP_N | Sec6 | 1 | 112 |
| Sec8-FRB | Sec8 | 1065 | 202 |
| Sec8_NG_C | Sec8 | 1065 | 110 |
| Sec10-FRB | Sec10 | 871 | 202 |
| Sec10_NG_C | Sec10 | 871 | 110 |
| Sec10_GFP_N | Sec10 | 1 | 112 |
| Sec15-FRB | Sec15 | 910 | 202 |
| Sec15_NG_C | Sec15 | 910 | 110 |
| Sec15_GFP_N | Sec15 | 1 | 112 |
| Exo70-FRB | Exo70 | 623 | 202 |
| Exo70_NG_C | Exo70 | 623 | 110 |
| Exo70_GFP_N | Exo70 | 1 | 112 |
| Exo84-FRB | Exo84 | 753 | 202 |
| Exo84_NG_C | Exo84 | 753 | 110 |
| Exo84_GFP_N | Exo84 | 1 | 112 |

### Table S6. Plasmids used in this study.

Template plasmids for PCR-based tagging, deletion and yeast two-hybrid analysis, listing the tag/promoter, the yeast selection marker and the source; all carry AmpR for E. coli selection.

| Plasmid | Construct | Tag | Yeast marker | Source / reference |
| --- | --- | --- | --- | --- |
| pOG010 | pFA6a-FRB- hphNT1 | FRB (C-terminal) | hphNT1 | Kaksonen lab [3] |
| pOG019 | pFA6a-mCherry-FKBP-NatNT2 | mCherry-FKBP (C-terminal) | natNT2 | Kaksonen lab [3] |
| pOG0201 | pFA6a-3xmCherry-NatNT2 | 3xmCherry (C-terminal) | natNT2 | Kaksonen lab [3] |
| pOG0268 | pFA6a-mNeonGreen-kanMX4 | mNeonGreen (C-terminal) | kanMX4 | Knop lab [8] |
| pOG0304 | pFA6a-mNeonGreen-I-SceI-URA3-PTEF1-I-SceI-mNeonGreen | mNeonGreen (N-terminal) | URA3 | M. Skruzny [9] |
| pOG038 | pFA6a-kanMX4 | Deletion | kanMX4 | Knop lab [8] |
| pOG040 | pFA6a-klURA3 | Deletion | klURA3 | Knop lab [8] |
| pOG043 | pRS305N-GAL1pr-I-SceI | I-SceI (GAL1pr) | HIS3 | Gallego lab [2] |
| pOG044 | pMAM173- PTEF1-sfGFP-URA3 | sfGFP (N-terminal) | URA3 | Knop lab [9] |

### Table S7. Model representation of exocyst subunits.

The table lists the coarse-grained representation for each exocyst subunit based on the accuracy of AF2 predictions.

| Exocyst subunit | Residue range | Predicted secondary structure | coarse-grained resolution (aa/bead) |
| --- | --- | --- | --- |
| Sec3 | 1-69 | Disordered | 20 |
| Sec3 | 70-257 | PH | 10 |
| Sec3 | 258-321 | Disordered | 20 |
| Sec3 | 322-458 | α-helix | 20 |
| Sec3 | 459-639 | Disordered | 20 |
| Sec3 | 640-710 | Coiled-coil | 1 |
| Sec3 | 711-1336 | C-ter bundles | 10 |
| Sec5 | 1-154 | Low-confidence | 20 |
| Sec5 | 155-231 | Coiled-coil | 1 |
| Sec5 | 232-420 | C-ter-bundles | 10 |
| Sec5 | 421-453 | disordered | 20 |
| Sec5 | 454-971 | C-ter-bundles | 10 |
| Sec6 | 1-17 | Low-confidence | 20 |
| Sec6 | 18-88 | Coiled-coil | 1 |
| Sec6 | 89-377 | C-ter-bundles | 10 |
| Sec6 | 378-805 | C-ter-bundles | 10 |
| Sec8 | 1-90 | Low-confidence | 20 |
| Sec8 | 91-177 | Coiled-coil | 1 |
| Sec8 | 178-456 | C-ter-bundles | 10 |
| Sec8 | 457-549 | Low-confidence | 20 |
| Sec8 | 550-970 | C-ter-bundles | 10 |
| Sec8 | 971-1065 | Low-confidence | 10 |
| Sec10 | 1-57 | Low-confidence | 20 |
| Sec10 | 58-172 | Coiled-coil | 1 |
| Sec10 | 173-480 | C-ter-bundles | 10 |
| Sec10 | 481-566 | Low-confidence | 20 |
| Sec10 | 567-871 | C-ter-bundles | 10 |
| Sec15 | 1-103 | Low-confidence | 20 |
| Sec15 | 104-186 | Coiled-coil | 1 |
| Sec15 | 187-350 | C-ter-bundles | 10 |
| Sec15 | 351-376 | Low-confidence | 20 |

| | | | |
|---|---|---|---|
| Sec15 | 377-770 | C-ter-bundles | 10 |
| Sec15 | 771-807 | disordered | 10 |
| Sec15 | 808-865 | C-ter-bundles | 10 |
| Sec15 | 866-910 | disordered | 20 |
| Exo70 | 1-67 | Coiled-coil | 1 |
| Exo70 | 68-623 | C-ter-bundles | 10 |
| Exo84 | 1-196 | N-ter | 20 |
| Exo84 | 197-276 | Coiled-coil | 1 |
| Exo84 | 277-530 | PH | 20 |
| Exo84 | 531-753 | C-ter-bundles | 10 |
